# Divergent genomic routes to blood-feeding in the two major kissing bug tribes, vectors of *Trypanosoma cruzi*

**DOI:** 10.64898/2026.12.19.775478

**Authors:** Kyrie P. Dickson, Antonella Bacigalupo, Carolina Hernández, Juan David Ramírez, Marina Muñoz, Macarena A. Varas, Miguel L. Allende, Nicol Quiroga, Jorge Silva-Suárez, Carezza Botto-Mahan, Pedro E. Cattan, Claudia Sandoval, Plutarco Urbano, Luz Stella Buitrago, Anita G. Villacís, Bachar Cheaib, Kathryn R. Elmer, Martin S. Llewellyn

## Abstract

The evolutionary transition from predation to obligate haematophagy is one of the most extreme ecological shifts in insects - and the reduviid subfamily Triatominae (kissing bugs) made this leap, becoming the primary vectors of *Trypanosoma cruzi*, the causative agent of Chagas disease. However, it remains unknown whether these major vector lineages share a unified genomic basis for blood-feeding. Here, we generated eight new reduviid genome assemblies - including the first for several key taxa - to construct a 13-species comparative framework spanning strict predators, facultative blood-feeders, and the two major obligate blood-feeding tribes (Triatomini and Rhodniini). Using phylogenetically informed comparative genomic analyses, we investigated changes in gene family evolution, positive selection, and functional pathways associated with the transition to blood-feeding. We show that the origin of haematophagy was fundamentally marked by loss: adaptation to a homogeneous, nutrient-dense diet drove shedding of broad-spectrum digestive enzymes, trading generalist versatility for dietary specialisation. Following this shared ancestral shift, however, the two obligate tribes diverged sharply in their adaptive strategies. Triatomini underwent lineage-specific expansions of canonical detoxification networks alongside positive selection on oxidative stress machinery. In striking contrast, Rhodniini contracted several of these same pathways, shifting positive selection toward lipid metabolism and membrane-associated signalling while evolving a large repertoire of ∼200 lineage-restricted, uncharacterised gene families. Together, these findings reveal that the evolution of haematophagy in kissing bugs involved both shared ancestral genomic changes and lineage specific adaptive trajectories, providing a foundational genomic resource for investigating the evolutionary biology and diversification of Chagas disease vectors.

## Introduction

Most members of the Reduviidae family (Hemiptera) are obligate predators of other arthropods. However, the subfamily Triatominae (kissing bugs) represents a striking evolutionary innovation: the transition to blood-feeding on vertebrates (Masonick et al. 2025). This extreme dietary shift underpins the extant role of these insects as the primary vectors of *Trypanosoma cruzi,* the causative agent of Chagas disease, which remains a major public health burden across the Americas and affects millions globally (Steverding 2014; Waleckx et al. 2015).

Shifting from hunting arthropod prey to feeding on vertebrate hosts requires profound morphological, behavioural and physiological adaptations. To acquire blood undetected, triatomines evolved specialised piercing mouthparts and a complex salivary cocktail of vasodilators, anticoagulants, and anaesthetics (Weirauch 2008; Zdenek et al. 2024). Ingesting large volumes of warm blood further imposes acute thermal stress, osmotic imbalance, and severe oxidative toxicity from free haem (Lahondère et al. 2017; Ferreira et al. 2018; Orchard et al. 2023; Paiva-Silva et al. 2006), while also exposing triatomines to novel blood-borne pathogens such as *T. cruzi* (Ouali et al. 2022) and *Trypanosoma rangeli* (Vallejo et al. 2009). Overcoming these challenges necessitated the evolution of robust detoxification systems, modified immune pathways, and specialised digestive enzymes (Ferreira et al. 2018; Paiva-Silva et al. 2006).

While recent genomic studies have begun to explore the molecular basis of haematophagy in individual vector species (Habib et al. 2026; Ma et al. 2024; Merle et al. 2026), the broader evolutionary history of this transition remains unresolved. Single-species analyses and broad, order-level Hemiptera comparisons cannot reliably distinguish deep reduviid traits from ancestral changes at the origin of blood-feeding or recent, lineage-specific adaptations. Consequently, two fundamental questions remain open. First, to what extent was the shift to a homogenous, nutrient-dense blood diet driven by novel gene gains or by regressive evolution? Independent hemipteran transitions to blood-feeding, such as the bed bug *Cimex lectularius,* are marked by chemosensory and metabolic reductions (Benoit et al. 2016), yet the balance of loss versus innovation at the base of Triatominae has not been systematically quantified. Second, do the two major obligate blood-feeding tribes, Triatomini and Rhodniini, share a unified genomic architecture for haematophagy, or did they forge distinct molecular paths? Pronounced ecological and phenotypic differences between them - including the broad habitat versatility of Triatomini versus the restricted, mostly palm-tree specialisation of Rhodniini (Gaunt & Miles 2000), their transparent versus red, nitrophorin-rich salivary glands (de Oliveira et al. 2017; Ribeiro et al. 1998; de Araújo et al. 2012), and distinct antennal sensilla patterns (Catalá 1997; Catalá & Schofield 1994) - strongly suggest that their underlying adaptive strategies have diverged.

Resolving these questions requires mapping genomic evolution across the full continuum of reduviid feeding ecologies. Haematophagy in Reduviidae is not a binary trait: while Triatomini and Rhodniini are obligate blood-feeders, members of Bolboderini (e.g., *Belminus*) retain predatory behaviour while engaging in facultative blood-feeding (Sandoval et al. 2010; Otálora-Luna et al. 2021), representing a critical intermediate ecology. Yet public genomic resources remain heavily skewed toward obligate vectors, with only a single distantly related predatory reduviid (Harpactorinae) sequenced to date (Ma et al. 2024) and a complete absence of genomes for predatory Reduviinae or facultative blood-feeders. Without these phylogenetic stepping stones - which are also central to resolving deep subfamily relationships and the monophyly of Triatominae (Hwang & Weirauch 2012) - ancestral gene gains and losses at the root of haematophagy cannot be disentangled from subsequent, tribe-specific diversification.

To bridge this gap, we generated whole-genome assemblies for eight reduviid species, providing the first genomes for a facultative blood-feeding reduviid (*Belminus herreri*) and a predatory reduviine (*Platymeris biguttatus),* and expanding genome representation across both obligate tribes. By integrating these with five published assemblies, we establish a robust, 13-species comparative framework spanning the evolutionary continuum of Reduviidae. Through ancestral state reconstruction, gene family evolution modelling, and selection analyses, we reveal that the transition to blood-feeding was driven by both dramatic digestive turnover - marked by the complete loss of predator-specific proteases and the emergence of a divergent, blood-feeder-specific trypsin family - and sharply contrasting tribe-specific trajectories, such as Triatomini-specific expansions of detoxification families that underwent contraction in Rhodniini. Together, these findings map the shared and divergent genomic architectures that define the evolution of Chagas disease vectors.

## Results

### Generation of Eight New Reduviid Genome Assemblies

To interrogate the evolutionary history of blood-feeding across the Reduviidae family, we first generated annotated whole genome assemblies for eight different reduviid species. To anchor our comparative analysis with highly contiguous references, we sequenced the first genome for *Mepraia spinolai* (assembly size 972.3 Mb; N50 77.9 Mb) alongside a highly contiguous assembly for *Triatoma infestans* (1,090.8 Mb; N50 78.5 Mb) representing the Triatomini tribe. For the Rhodniini tribe, we generated the first genome assemblies for *Psammolestes arthuri* (537.4 Mb; N50 1.52 Mb), *Rhodnius brethesi* (544.29 Mb; N50 1.55 Mb) and *Rhodnius ecuadoriensis* (583.83 Mb; N50 1.49 Mb), alongside an additional assembly for *Rhodnius prolixus* (583.7 Mb; N50 1.43 Mb) to maintain internal methodological consistency for downstream orthogroup sharing. To resolve deeper macroevolutionary splits, we also contribute the first genome of a facultative blood-feeding reduviid, *Belminus herreri* (Bolboderini tribe; 1,107.63 Mb; N50 59.8 Mb), and for the predatory species *Platymeris biguttatus* (908.87 Mb; N50 176 kb). All assemblies exhibit high base-level accuracy (Consensus QV >30.6) and gene completeness, with genome-level Benchmarking Universal Single-Copy Orthologs (BUSCO) exceeding 97.3% and annotated protein BUSCO scores exceeding 92.4% for all species **(Table 1)**.

**Table 1:** Summary Metrics for Eight New Reduviid Genome Assemblies.

| **Species** | **Assembly Size (Mb)** | **N50 (Mb)** | **Consensus QV** | **Annotated Genes** | **Genome BUSCO (%)** | **Protein BUSCO (%)** |
|---|---|---|---|---|---|---|
| *Belminus herreri* | 1107.6 | 59.84 | 38.57 | 20,312 | 98.3 | 94.9 |
| *Mepraia spinolai* | 972.3 | 77.90 | 32.18<sup>a</sup> | 18,086 | 98.2 | 92.4 |
| *Triatoma infestans* | 1090.8 | 78.50 | 34.38 | 20,913 | 97.3 | 93.6 |
| *Platymeris biguttatus* | 908.9 | 0.18 | 34.20 | 16,504 | 97.5 | 94.0 |
| *Psammolestes arthuri* | 537.4 | 1.53 | 38.14 | 20,076 | 98.8 | 96.1 |
| *Rhodnius brethesi* | 544.3 | 1.55 | 37.85 | 20,117 | 99.1 | 97.4 |
| *Rhodnius ecuadoriensis* | 583.8 | 1.49 | 37.84 | 22,210 | 97.3 | 95.7 |
| *Rhodnius prolixus* | 583.7 | 1.43 | 30.68 | 20,955 | 99.2 | 98.1 |

All BUSCO scores calculated against the Hemiptera odb10 lineage dataset. QV = Quality Value (Phred score).
<sup>a</sup> Consensus QV calculated against long reads.

### Phylogenomics & Macroevolutionary Orthogroup Sharing

To elucidate the evolutionary relationships underlying the transition to haematophagy, we leveraged our newly generated assemblies and five published genomes to construct a genomic dataset comprising 13 reduviid species **(Table S1)**. This spans the strictly predatory subfamilies Harpactorinae (*Rhynocoris fuscipes*) and Reduviinae (*P. biguttatus*) alongside the Triatominae subfamily, encompassing the obligate haematophagous tribes Triatomini (six species) and Rhodniini (four species), and the facultative haematophagous tribe Bolboderini (*B. herreri*).

We inferred a rooted species tree using maximum likelihood gene trees from single-copy orthogroups **(Fig 1A)**. Within Rhodniini, *P. arthuri* is sister to *R. prolixus*, rendering *Rhodnius* paraphyletic, with *R. ecuadoriensis* and *R. brethesi* forming successive sister lineages. Within Triatomini, the Southern Cone species *M. spinolai* and *T. infestans* form a distinct clade, while *Panstrongylus geniculatus* is sister to a clade grouping *T. rubrofasciata* with the North American *T. dimidiata* and *T. sanguisuga*. Notably, *B. herreri* (Bolboderini) is sister to Triatomini, and this combined clade is sister to Rhodniini, a robust topology that provides a definitive macroevolutionary framework for this subfamily, confirming the ultraconserved elements reconstruction of Kieran et al. (2021). Further, the reduviine *P. biguttatus* is more closely related to Triatominae than is the harpactorine *R. fuscipes*, supporting previous molecular and morphological findings (Zhang & Weirauch et al., 2014).

**Figure 1:**
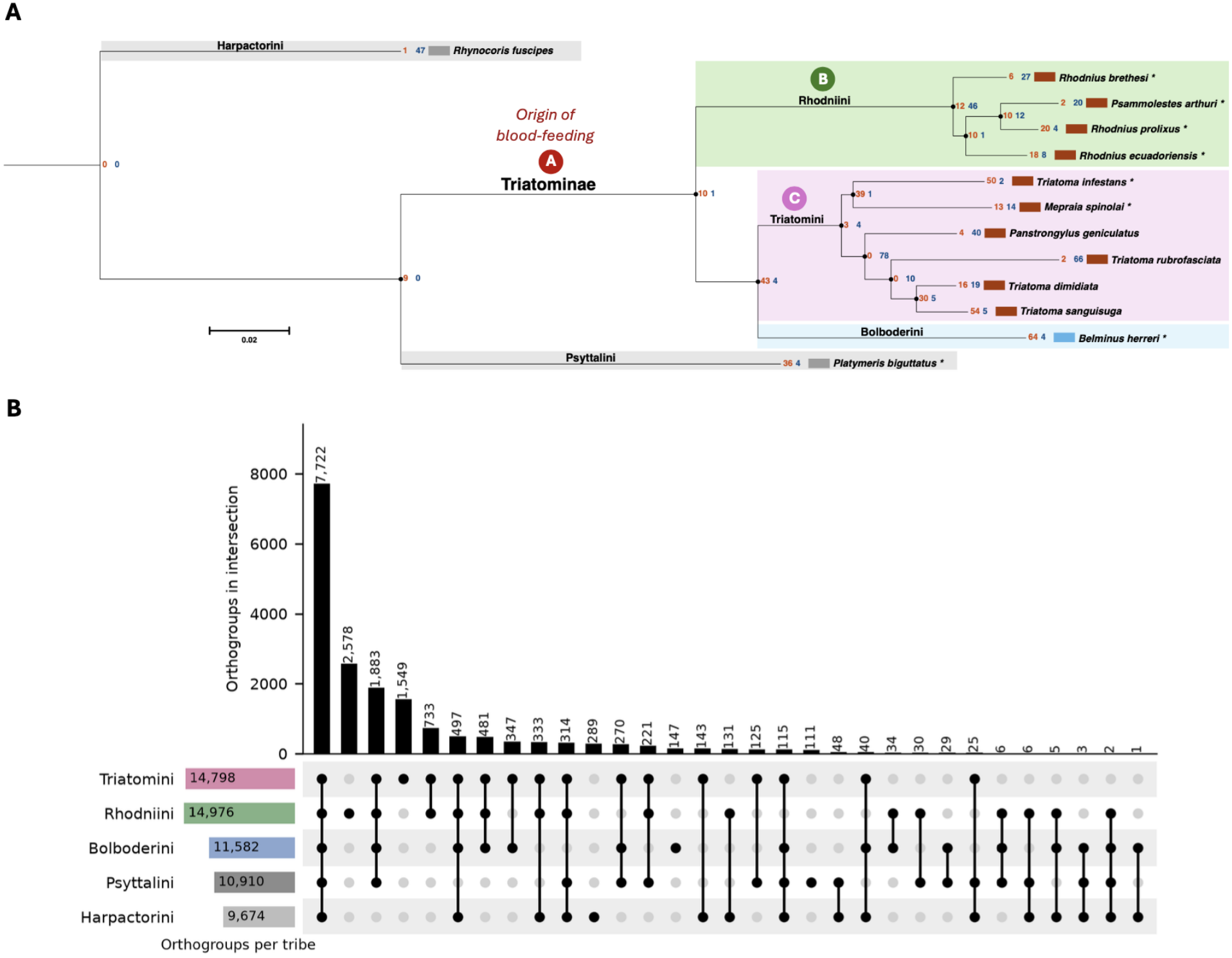
Phylogeny, gene-family dynamics, and shared gene content of 13 reduviid genomes. **A)** Species tree inferred with OrthoFinder (STAG/STRIDE; alignment and tree-building details in Materials and Methods). Black circles at internal nodes indicate full STAG support (1.0). Numbers on branches and tips indicate significant gene-family expansions (left, red) and contractions (right, blue) inferred by CAFE5 after false discovery rate correction. Focal internal branches discussed in the text are the Triatominae stem (Node A: 10 expansions, 1 contraction), the Rhodniini stem (Node B: 12, 46) and the Triatomini stem (Node C: 3, 4). Small coloured squares to the left of species names denote dietary lifestyle (grey = predatory; red = obligate blood-feeding; blue = facultative blood-feeding), and large coloured boxes highlight species grouping (grey = predators; green = Rhodniini; pink = Triatomini; blue = Bolboderini). Asterisks mark the eight new genomes sequenced in this study. Scale bar represents 10% of the total length from the root of the tree to the farthest tip. **B)** Shared and unique orthogroups across the five sampled reduviid tribes, showing exclusive intersections for the 18,218 multi-gene orthogroups of the OrthoFinder count matrix across the tribes represented by the genomic dataset: predatory (Psyttalini, Harpactorini), facultative blood-feeding (Bolboderini) and obligate blood-feeding (Triatomini, Rhodniini). Top bars show exclusive intersections for the tribe combinations marked by connected dots below; left bars show total orthogroups per tribe (set size) coloured by tribe. An orthogroup is counted for a tribe if at least one of its sampled species carries one or more copies. The largest intersection (7,722 orthogroups) is shared across all five tribes, whereas Rhodniini and Triatomini carry 2,578 (14.2%) against 1,549 (8.5%) tribe-unique orthogroups, respectively.

To define the genetic complements of these lineages, we visualised shared versus unique gene families across all five sampled reduviid tribes **(Fig 1B)**. A core set of 7,722 orthogroups (42%) is conserved across all tribes, while 481 orthogroups are conserved across all blood-feeders (Rhodniini, Triatomini and Bolboderini) and entirely absent in predators. Obligate blood-feeding tribes (Rhodniini and Triatomini) share 733 exclusive orthogroups, perhaps highlighting the stepwise genomic acquisitions preceding obligate haematophagy. Deep tribal divergence is already evident at this global scale: Rhodniini possess 2,578 unique orthogroups (14%; the largest tribe-exclusive set) compared to 1,549 in Triatomini, suggesting divergent evolutionary trajectories following their initial split **(Fig 1B)**.

### Genomic Contractions at the Origin of Haematophagy

Compared with predation on active prey, blood-feeding offers a highly predictable host environment and a nutrient-rich diet, but also imposes severe physiological stresses - such as osmotic load, iron toxicity from haem, and host haemostatic and immune defences (Ferreira et al. 2018; Orchard et al. 2023; Paiva-Silva et al. 2006; Santiago et al. 2020). To investigate the genomic changes underlying the transition from predation to haematophagy, we first established strict presence/absence cores of blood-feeders versus predators to identify the foundational gains and losses associated with this dietary shift **(Fig 2)**.

**Figure 2:**
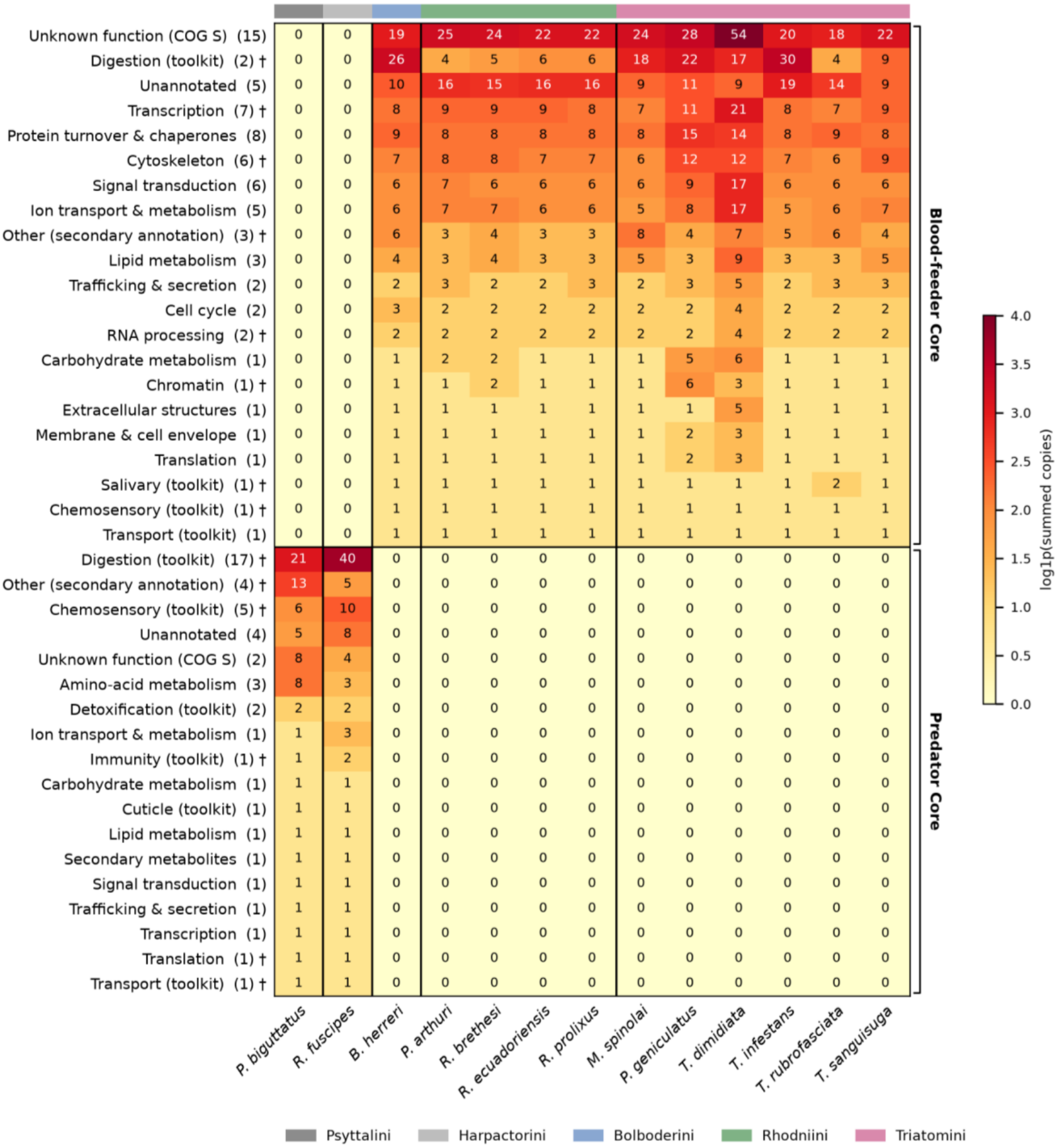
Functional composition of the strict predator and blood-feeder cores. **Upper block:** the 74 orthogroups present in all 11 blood-feeding species (including the facultative *Belminus herreri*) and absent from both predators. **Lower block:** the 48 orthogroups present in both predators and absent from all blood-feeders. Among annotated families, the predator core is dominated by digestion (17 families), whereas the blood-feeder core is functionally mixed across several housekeeping-like groups (e.g. protein turnover, signal transduction, transcription, ion transport). Each orthogroup is assigned to its canonical haematophagy toolkit category if its members carry that category’s Pfam domains, and otherwise to the functional group of its most frequent COG category; orthogroup counts per row are shown in brackets. Rows marked with † include orthogroups lacking an eggNOG annotation that were placed by profile search (≥50% of members sharing one Pfam domain or Swiss-Prot best hit); “Other (secondary annotation)” contains orthogroups whose identity does not indicate a specific function, and “Unannotated” contains those with no consensus identity in any search. Cells show total gene copies summed across each row’s orthogroups per species, shaded by log1p of that sum. Species are indicated with the tribe colour strip above: grey = predatory species; blue = facultative blood-feeder; green (Rhodniini) and pink (Triatomini) = obligate blood-feeders. Per-orthogroup identities and annotation details available in **Supplementary Table S2**.

Forty-eight orthogroups were conserved across predators but absent in all blood-feeders, including facultative *B. herreri* **(Fig 2, Table S2)**. Seventeen of these fall in the digestion class, 13 of which are trypsin-domain serine proteases, including homologues of venom serine proteases - enzymes predatory reduviids inject to paralyse and liquefy prey (Walker et al. 2017) - alongside cathepsin B, lipase, and aspartic proteases. Five further families are categorised as chemosensory, and include gustatory, odorant and ionotropic receptors. The losses at the origin of blood-feeding are therefore concentrated in the predatory protease repertoire and a set of chemoreceptors. This extensive shedding of digestive enzymes in triatomines likely reflects the shift from a variable, broad-spectrum diet to a highly specialised, predictable diet of vertebrate blood.

The blood-feeder core was defined by 74 orthogroups shared by all obligate and facultative blood-feeders and absent from both predatory lineages **(Fig 2, Table S2)**. This candidate Triatominae-stem gain set is dominated by small, largely single-copy gene families driving ion transport, kinases, chitin synthases and sugar transporters. These gains likely address the unique mechanical and physiological challenges of a blood meal, such as rapid diuresis (ion transport) and remodelling of the cuticle during engorgement (chitin synthases) (Paluzzi et al. 2013; Alvarenga et al. 2016; Leyria et al. 2020; Orchard et al. 2023). While the largest family of the core (OG0000057: 136 proteins) evaded eggNOG-mapper annotation, direct profile searches identified it unambiguously: all 136 members carry the Pfam Trypsin domain and 133 members best-hit Swiss-Prot S1-family serine proteases, making it a divergent trypsin-like family restricted to the 11 sampled blood-feeder proteomes **(Table S2)**. Unlike the predator-specific proteases, 112 of 136 are most similar to trypsin- or kallikrein-type enzymes. Blood-feeders therefore did not retain a subset of the predatory repertoire: they lack it entirely and carry a distinct trypsin-type family in its place. This suggests an ancient duplication at the origin of blood-feeding of a divergent and potentially unique gene family - notable in a lineage whose blood-meal digestion is otherwise dominated by cathepsins rather than serine proteases (Henriques et al. 2021). Interestingly, the distribution of the novel class of trypsins is strongly structured by tribe: the facultative *Belminus* carries 25 copies, Triatomini average 16, while Rhodniini average only 4 copies. Conversely, the second-largest family of the blood-feeding core (OG0000253: 55 proteins) is entirely unannotated, and exhibits an inverted distribution: a consistent 8-9 copies in every Rhodniini species against a mean of ∼3 elsewhere **(Table S2)**. This orthogroup is a major uncharacterised component of the haematophagy toolkit and a prime candidate for functional characterisation, particularly in Rhodniini.

To assess the broader functional trajectories differentiating these lineages, the annotated predator and blood-feeder core families were mapped to KEGG pathways, exposing a marked asymmetry **(Fig S1)**. The predator-specific core is enriched for protease-associated pathways - protein digestion and absorption, pancreatic secretion and neuroactive ligand-receptor interaction (hypergeometric test, all *q < 1e-8*), a signal carried by its abundant serine-protease families **(Table S3)**. In contrast, no comparable enrichment was detected in the blood-feeder core under either definition (with or without the facultative *B. herreri*): its annotated families scatter across lysosomal, autophagy and signalling pathways with no pathway shared by more than three families, though only a quarter of the core carries a pathway annotation at all.

The losses at the origin of haematophagy are therefore dominated by one coherent digestive module, implying a fundamental evolutionary trade-off: adaptation to a nutrient-rich, homogenous blood diet may have come at the permanent loss of the enzymatic versatility required for generalist predation. Conversely, the shared blood-feeder gains show no single functional theme - though the restricted presence of a massive trypsin-like family suggests subsequent gain of a divergent serine-protease repertoire in blood-feeders. Overall, this pattern is consistent with the divergent paths the two obligate tribes subsequently took.

### Divergent Tribal Architectures for Detoxification and Digestion

To capture dynamic copy-number changes across the phylogeny, we modelled ancestral gene family evolution using CAFE5, identifying 123 families with significant size changes **(Fig 1A, Fig S2A)**. Among internal nodes, the Triatominae stem exhibits highly targeted innovation (10 expansions, 1 contraction), whereas the node uniting Bolboderini and Triatomini experienced the most expansions (43 families). Conversely, contractions were most numerous at the node uniting *P. geniculatus*, *T. rubrofasciata*, and the North American *Triatoma* (78 families), followed by the Rhodniini stem (46 families). At the terminal branches, *B. herreri* exhibited the most expansions (64), followed by *T. sanguisuga* (54) and *T. infestans* (50), while *T. rubrofasciata* (66), the predator *R. fuscipes* (47), and *P. geniculatus* (40) exhibited the most contractions. Ternary plotting of these families unexpectedly revealed that the most profound copy-number differences lie not between predators and blood-feeders, but between the Triatomini and Rhodniini tribes themselves **(Fig S2B)**.

To isolate the functional drivers of this divergence, we filtered significant CAFE events for high-coverage, annotated families. Thirteen reconstructed branch events across nine gene families remained, including the expansion of a carboxylesterase family (OG0000021) at the stem of Triatominae, comprising 10-33 copies in blood-feeders compared to 5-6 copies in predators **(Fig 3A)**. However, other significant events highlighted a consistent theme of independent tribal adaptation: a Vestigial/Tondu-domain family (OG0000003) expanded at the Triatominae stem and again independently in Rhodniini, but contracted in Triatomini; conversely, a proton channel family (OG0000036) expanded at the Triatominae stem but contracted in Rhodniini; and finally, the cytochrome P450 family (OG0000159) expanded in Triatomini and contracted in Rhodniini **(Fig 3A)**.

**Figure 3:**
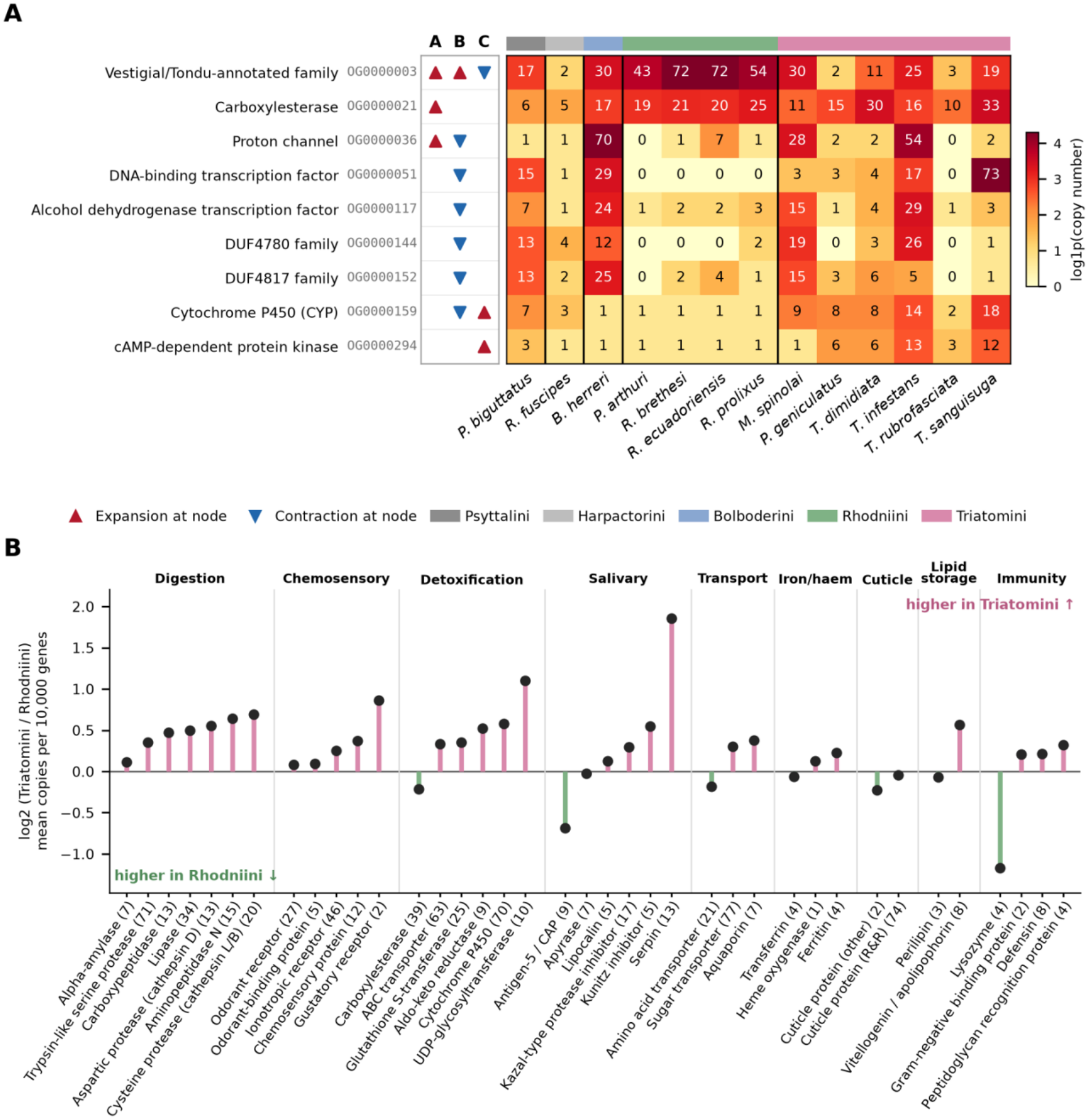
Divergence between the obligate blood-feeding tribes in gene-family content. **A)** Heatmap of high-coverage, annotated gene families with significant CAFE5 size changes at one of three focal branches **(as per Fig 1A)**: the stems of Triatominae (A), Rhodniini (B), and Triatomini (C). Red upward triangles mark expansions and blue downward triangles mark contractions on those branches. Cells report per-species copy numbers, shaded by ln(copy number + 1). Row labels give orthogroup identifiers alongside short names derived from the most frequent eggNOG annotation. **B)** Lollipop plot showing relative sizes of 38 canonical haematophagy toolkit families (*sensu* Arcà & Ribeiro 2018, supplemented with standard insect detoxification and digestion families) across the two obligate tribes, grouped by functional category. Values represent log_2_ [(Triatomini mean + 0.5)/(Rhodniini mean + 0.5)], calculated from unweighted tribe means of copies per 10,000 genes; pink indicates a higher abundance in Triatomini, and green in Rhodniini. Numbers in brackets indicate the orthogroups assigned to each family (orthogroups included when ≥50% of its informatively annotated members carry the family’s Pfam domains, with copies summed across member orthogroups).

We next investigated how the two obligate tribes differ in the gene families classically associated with blood-feeding (*sensu* Arcà & Ribeiro 2018). We quantified 38 PFAM-defined families spanning nine categories (chemosensory, detoxification, digestion, salivary, transport, iron/haem, cuticle, lipid storage, and immunity; 756 orthogroups total) across all 13 genomes **(Fig 3B, Fig S3, Table S4)**. Strikingly, detoxification split by tribe: compared to Rhodniini, Triatomini heavily expanded xenobiotic detoxification networks, particularly cytochrome P450s (144 mean copies versus 89 in Rhodniini) and UDP-glycosyltransferases (27 mean copies versus 11). Further, the two obligate blood-feeding tribes diverge in their digestive toolkits: Triatomini exhibit a broad repertoire of elevated digestive enzymes compared to Rhodniini, including cysteine, aspartic, and trypsin-like serine proteases. Conversely, Rhodniini exhibit elevated antigen-5/CAP venom-allergen proteins and carboxylesterases, with a species-specific spike in lysozymes and amino-acid transporters observed in *R. ecuadoriensis* (**Fig 3B, Fig S3)**.

Notably, odorant-receptor repertoires decline with increasing commitment to blood-feeding: from 61 copies (per 10k genes) in the predators to 45 in the facultative *Belminus,* and 34 in the obligate blood-feeders - a near halving, and the strongest predator-facultative-obligate gradient among the haematophagy toolkit families **(Fig S3)**. Lysozymes run the other way (4/6/7 per 10k, highest in Rhodniini), perhaps consistent with the bacteriolytic digestion in the blood-meal-adapted midgut (Araújo et al. 2006).

### A Large, Uncharacterised *Rhodniini* Core

As canonical detoxification genes were not expanded in Rhodniini, we investigated the functional identity of the gene families driving their divergence from the other tribes. We established strict presence/absence cores within each blood-feeding tribe to identify tribe-specific gene sets, and overlap with the facultative Bolboderini **(Fig S4)**. A small Triatomini-exclusive core of only six families was identified, including cytochrome P450 and cathepsin propeptide inhibitor domains, while the overlapping Bolboderini + Triatomini core (5 families) holds lipase, zinc-finger, and protein kinase families.

In striking comparison, a large Rhodniini-exclusive core of 280 families emerged **(Fig S4, Table S5)**. The annotated portion of this core includes nitrophorin- and triabin-family lipocalins - such as nitrophorin-2 (OG0005520), one of the haem NO-transport proteins responsible for the red colouring of Rhodniini salivary glands (De Oliveira et al. 2017) - alongside zinc-finger, Vestigial/Tondu-domain, and carboxylesterase families. However, 196 of Rhodniini’s 280 exclusive families (∼70%) carry no informative annotation at all.

We hypothesise that part of this uncharacterised repertoire contributes to Rhodniini-specific salivary and midgut physiology: the identifiable fraction of the Rhodniini core includes lipocalins - a classic salivary protein class - and the only major identifiable family shared with Bolboderini (OG0008697) is a triabin-domain salivary lipocalin **(Fig S4, Table S5)**. A plausible component of the ‘dark’ Rhodniini core could therefore comprise rapidly diverging secreted proteins that are yet to be described. While structural and transcriptomic validation is required to establish whether these uncharacterised families represent functional novel genes, salivary innovations, or rapidly mutating non-coding elements, their significant, exclusive presence within Rhodniini underlines the idiosyncratic path this tribe has taken toward haematophagy.

### Phylogenetic Validation of Lineage-Specific Divergence

To determine the evolutionary mechanisms driving these critical copy-number changes - specifically distinguishing deep ancestral retention from recent paralogous innovation - we reconstructed maximum likelihood gene trees for key orthogroups across the dataset. The resulting topologies show both phenomena: a clear trajectory from shared early adaptations followed by fundamentally divergent, tribe-specific genomic strategies.

Establishing the shared ancestral baseline, phylogenetic clustering of the Triatominae-stem expanded carboxylesterase family (OG0000021) yielded one major supported clade of 139 sequences (UFBoot = 100 / SH-aLRT = 100) comprising copies from all three blood-feeding tribes and not a single predator sequence. This topology is consistent with a burst of duplication in the common ancestor of blood-feeders, before the tribes diverged. Further, both obligate tribes also carry small supported pure clades within the topology (Rhodniini up to 22 sequences at 100/99; Triatomini up to 16 at 99/94), indicating continued, tribe-level diversification of this carboxylesterase family **(Fig 4)**.

**Figure 4:**
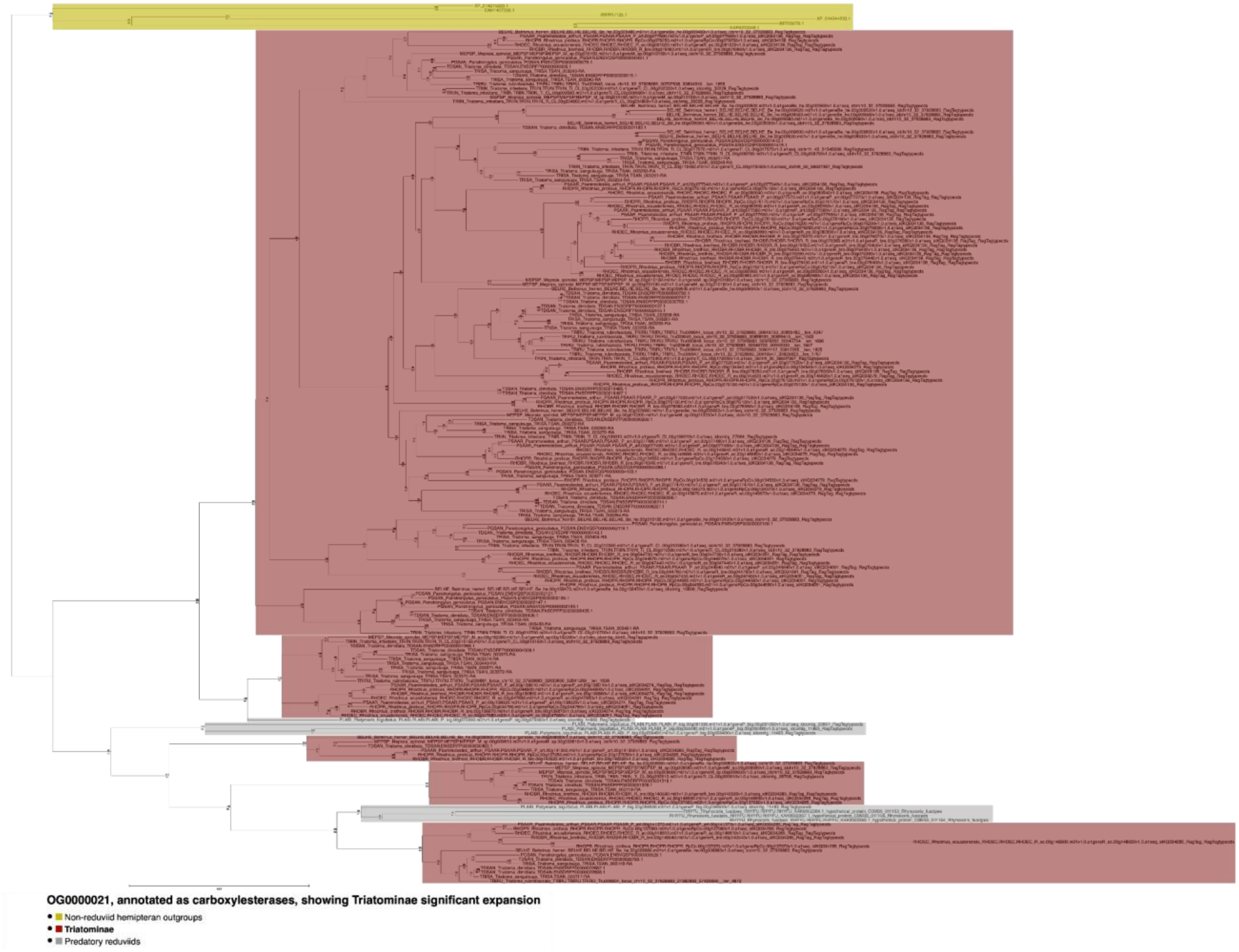
Outgroup-rooted maximum-likelihood gene tree of a carboxylesterase family (OG0000021) expansion at the blood-feeder stem. A single supported clade of 139 sequences contains copies from all three blood-feeding tribes and no predator sequences (UFBoot = 100 / SH-aLRT = 100). Both obligate blood-feeding tribes carry supported tribe-pure clades: Rhodniini up to 22 copies (100/99) and Triatomini up to 16 copies (99/94). The tree was inferred in IQ-TREE 3 (best-fit model selected in ModelTest-NG under BIC) and rooted with six hemipteran outgroup sequences (accessions, alignment and filtering details in **Materials and Methods**). Node labels show ultrafast bootstrap support (UFBoot; **bold**, above branch) and Shimodaira-Hasegawa-like approximate likelihood-ratio test (SH-aLRT; below branch). Branches are coloured by group (Triatominae = red; predators = grey; outgroup = yellow). Scale bar represents 20% of the total length from the root of the tree to the farthest tip.

The largest gene family unique to the blood-feeders - the divergent trypsin-like family (OG0000057: 136 proteins) - is monophyletic against outgroup trypsins (100/100). However, the family divides into two major clades: one mixed clade comprising all three blood-feeding members, including smaller supported Bolboderini (16 members; 100/95) and Rhodniini (10 members; 100/97) subclades, and one massive supported Triatomini-exclusive clade (78 members; 99/96) **(Fig S5)**. This structure is consistent with retention of trypsin lineages predating the tribal split in all blood-feeding tribes, followed by extensive duplication confined to the Triatomini - a potential lineage-specific adaptation.

Such tribal divergence is most pronounced in the cytochrome P450 family (OG0000159), which significantly expanded in Triatomini and contracted in Rhodniini **(Fig 3A)**. Phylogenetic reconstruction reveals a highly resolved evolutionary history characterised by lineage-specific gene amplification. In the outgroup-rooted tree (100/100) all 49 Triatomini copies form a single supported Triatomini-only clade (100/99), while each Rhodniini genome retains a single copy and the four together form one supported clade (100/100). Further, within the Triatomini clade, the phylogeny resolves into six supported subclades which consist entirely of sequences from a single species. These nested clusters are indicative of continued, recent gene duplication within individual species of the Triatomini lineage **(Fig 5)**. Together, these topologies demonstrate that amplification of this detoxification family is a Triatomini-exclusive strategy - and a principal point of divergence between the two obligate tribes that warrants functional study.

**Figure 5:**
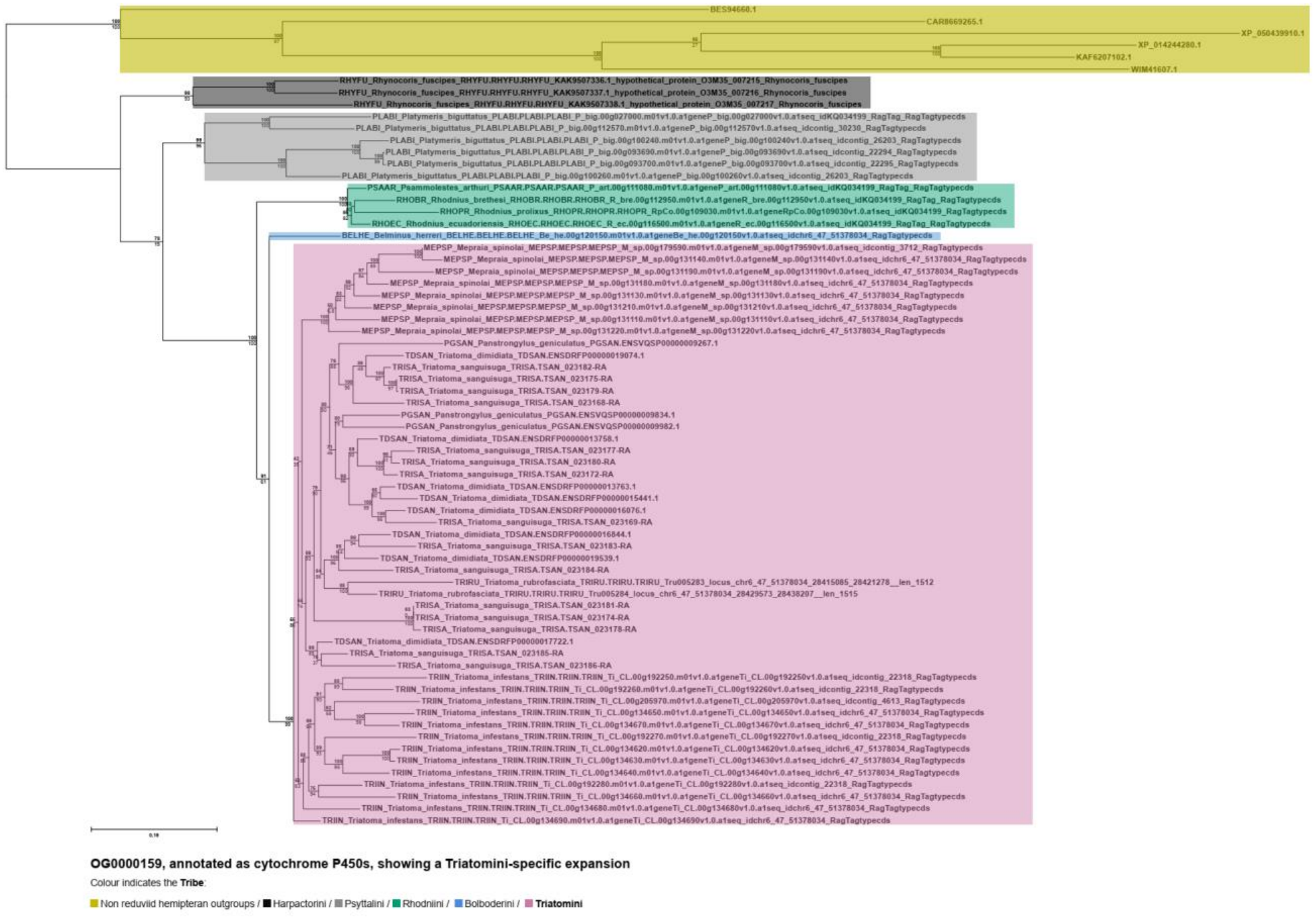
Outgroup-rooted maximum-likelihood gene tree of a Triatomini-specific expansion in a CYP-like cytochrome P450 family (OG0000159). All 49 Triatomini copies in the tree form a single supported Triatomini-only clade (UFBoot = 100 / SH-aLRT = 99; highlighted in pink), containing six supported single-species subclades of two or more copies across three species (*Mepraia spinolai,* one clade of 8 copies; *Triatoma sanguisuga,* three clades of 3 copies; *Triatoma infestans,* clades of 2 and 3 copies). Each of the four Rhodniini genomes retains a single copy, forming one well-supported clade (100/100; highlighted in green). The tree was inferred in IQ-TREE 3 (best-fit model selected in ModelTest-NG under BIC) and rooted with six hemipteran outgroup sequences (accessions, alignment and filtering details in **Materials and Methods**). Node labels show ultrafast bootstrap support (UFBoot; **bold**, above branch) and Shimodaira-Hasegawa-like approximate likelihood-ratio test (SH-aLRT; below branch). Branches are coloured by group (Triatomini = pink; Bolboderini = blue; Rhodniini = green; predators = grey; outgroup = yellow). Scale bar represents 10% of the total length from the root of the tree to the farthest tip.

### Positive Selection Within the Blood-Feeding Clades

To investigate how the conserved single-copy background of reduviid genomes adapted to the extreme physiological demands of haematophagy, we tested for episodic positive selection using branch-site models (model A against the null model with foreground ω fixed at 1; PAML codeml) across 672 single-copy orthogroup alignments. We defined four foregrounds to capture major evolutionary transitions: the Triatominae subfamily as a whole, the Rhodniini and Triatomini tribes (testing each clade’s stem and all descendant edges), and the terminal branch of *B. herreri*. After Benjamini-Hochberg correction over the 672 tests of each foreground, 39 significant orthogroup-foreground pairs were identified (q < 0.05), spanning 36 distinct orthogroups **(Table S6)**. The majority of these signatures were clade-specific, with 19 occurring within Triatomini, 14 within Rhodniini, 5 on the *Belminus* branch, and 1 across the broader Triatominae. Bayes empirical Bayes (BEB) analysis identified specific candidate sites under positive selection (posterior probability ≥ 0.95) in 24 of the 39 significant pairs: 14 within Triatomini, 7 within Rhodniini, 2 on the *Belminus* branch and 1 within Triatominae **(Fig 6, Table S6)**.

**Figure 6:**
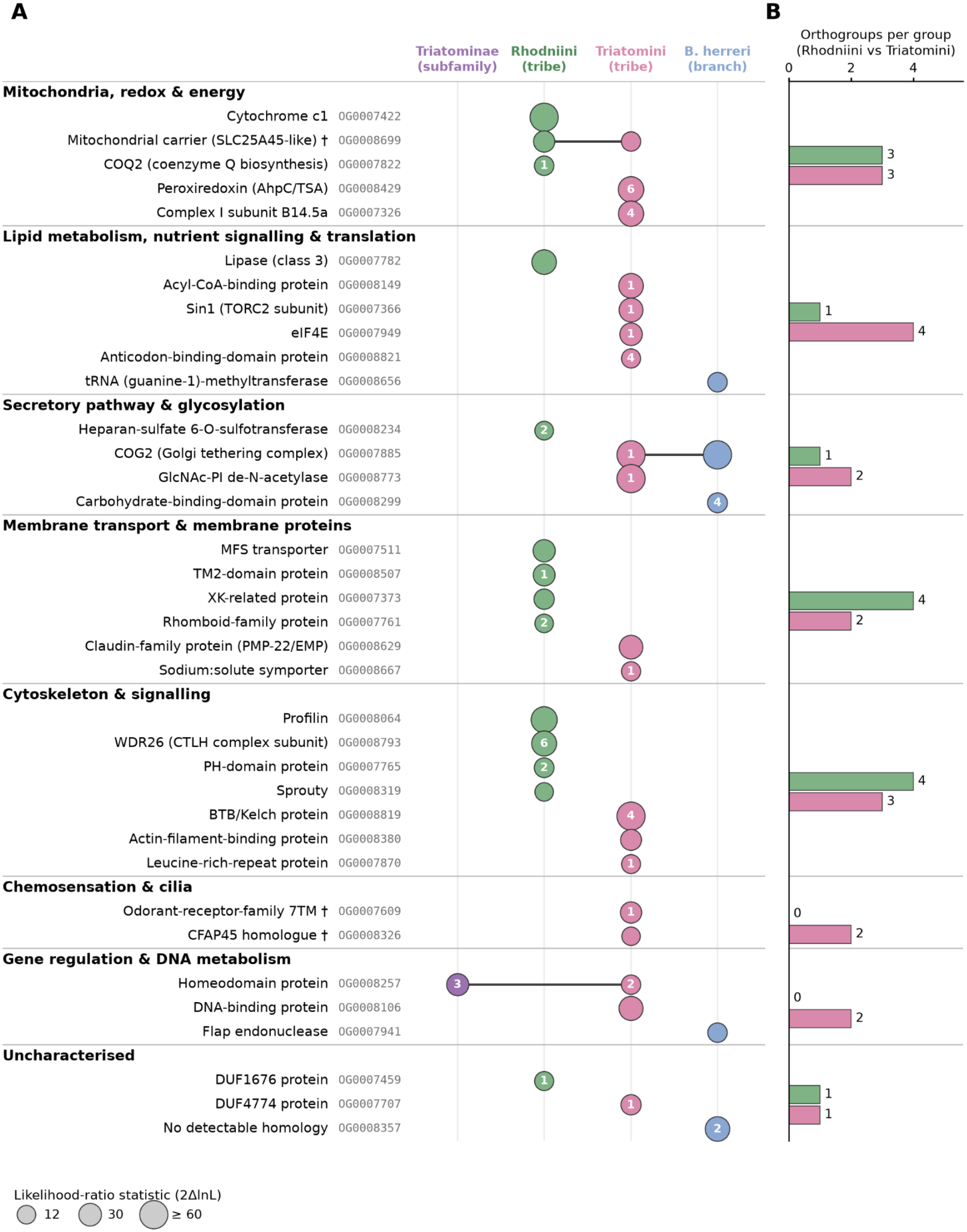
Branch-site tests of positive selection across the blood-feeders. **A)** The 36 single-copy orthogroups with a significant branch-site test (model A against the null with the foreground omega fixed at 1; Benjamini-Hochberg q < 0.05 over the 672 tests of each foreground), grouped by function. Columns are the four foregrounds: Triatominae, Rhodniini and Triatomini (each clade including its stem) and the terminal branch of *B. herreri.* Each dot is one significant test; dot size is proportional to the likelihood-ratio statistic (capped at 60) and the number inside is the count of codons with a Bayes empirical Bayes posterior ≥ 0.95. A line joins the two foregrounds of an orthogroup that is significant in both. **B)** Number of significant orthogroups per positively selected functional group within Rhodniini (green) and Triatomini (pink).

The functional profiles of positively selected genes suggest distinct adaptive strategies between the major clades. Within Triatomini, selection appears strongly driven by both the behavioural demands of host-seeking, and the intense physiological stresses associated with processing blood meals **(Fig 6)**. We identified strong selection on components governing oxidative stress and energy metabolism, notably a peroxiredoxin (AhpC/TSA family) and the mitochondrial Complex I subunit B14.5a, likely reflecting the need to mitigate the severe haem-toxicity of vertebrate blood (Zumaya-Estrada et al. 2018). The metabolic management of this massive nutrient influx is further supported by positive selection on key nutrient-signalling and translation-initiation components, namely the TORC2 complex subunit Sin1 and elF4E (Jevtov et al. 2015; Ribeiro et al. 2014). Beyond metabolism, selection points to lineage-specific sensory adaptations; selection on an odorant-receptor-family 7TM protein (OG0007609) and a cilia- and flagella-associated protein 45 homologue (TPH domain, OG0008326) suggests modifications potentially linked to host-tracking and environmental sensing (Campetella et al. 2022). Finally, this physiological overhaul is underpinned by selection on cellular trafficking and membrane dynamics, including the Golgi component COG2, a GlcNAc-PI de-N-acetylase essential for GPI-anchor biosynthesis, an acyl-CoA-binding protein, a claudin-family membrane protein, and a sodium:solute symporter **(Fig 6, Table S6)**.

In contrast, the 14 significant orthogroups within Rhodniini represent a distinct adaptive repertoire geared towards metabolic processing and membrane dynamics. In addition to a class-3 lipase (a canonical haematophagy-toolkit hit), the targeted Rhodniini suite encompasses diverse membrane-associated proteins - including a major facilitator superfamily (MFS) transporter, an XK-related protein, a rhomboid-family protein, and a heparan-sulfate 6-O-sulfotransferase - coupled with selection on cytoskeletal and signalling regulators such as profilin, Sprouty, a PH-domain protein, and a CTLH/LisH-domain protein **(Fig 6, Table S6)**. While mitochondrial adaptation is a fundamental requirement for both lineages to manage the metabolic load of a blood meal, Rhodniini selection targeted an entirely different module of the respiratory chain, specifically cytochrome c1 and the coenzyme Q biosynthesis enzyme COQ2.

As a facultative blood-feeder, *B. herreri* represents a critical transitional ecology, and its positively selected genes offer a glimpse into the early or alternative molecular hurdles of this dietary shift. Most notably, selection on the Golgi complex component COG2 - a signature independently shared with the obligate Triatomini - points toward intense selective pressure on the secretory pathway. Given the massive physiological requirement to synthesise and secrete complex salivary cocktails and novel digestive enzymes (Arcà & Ribeiro 2018; Santiago et al. 2020; Reinoso-Ducoing et al. 2023), adaptation of the Golgi vesicle-tethering machinery appears to be a shared evolutionary priority. In addition, the *Belminus* set includes core cellular maintenance machinery, specifically a flap endonuclease and a tRNA (guanine-1)-methyltransferase, potentially reflecting the metabolic and translational stress of managing a dual predatory-haematophagous diet. Further, selection of a carbohydrate-binding-domain protein - a class often implicated in insect gut immunity - alongside an entirely uncharacterised orthogroup (OG0008357) highlights that even in transitional lineages, adaptation relies on a mix of conserved regulatory shifts and potentially novel genetic elements.

Crucially, only one orthogroup was selected across both obligate blood-feeding foregrounds, highlighting a rare node of shared evolutionary pressure: a mitochondrial-carrier amino acid transporter (OG0008699). While neither test localised a site at BEB ≥ 0.95, independent positive selection on this same transporter in both major tribes could suggest parallel molecular adaptation to haematophagy. Combined with the divergent copy-number changes and distinct strict-core repertoires, the striking lack of overlap in positive selection between the Rhodniini and Triatomini tribes indicates that the evolutionary transition to haematophagy in kissing bugs did not rely on a singular genomic blueprint. Instead, these vectors carved divergent molecular trajectories - and distinct genetic toolkits - to overcome the shared physiological challenges of a blood-based diet.

## Discussion

The transition from a predatory lifestyle to obligate haematophagy is one of the most demanding ecological shifts in insect evolution. Our deep macroevolutionary sampling reveals that the origin of blood-feeding in Triatominae is partly defined by what was lost; we identified a profound shedding of broad-spectrum digestive repertoires at the base of the blood-feeding clade, most notably a suite of 48 gene families dominated by digestive serine proteases. This ancestral reduction represents a severe evolutionary trade-off. While predatory reduviids must rapidly liquefy and metabolise a vast diversity of insect tissues, requiring a highly versatile enzymatic repertoire, vertebrate blood is a relatively consistent and nutrient-dense food source (Zdenek et al. 2024). Ancestral triatomines appear to have shed this generalist trypsin-based digestive kit, common in many insects (such as mosquitoes), and instead opted for a highly specialised network unique to kissing bugs (Fernando & Fischer 2020; Henriques et al. 2021; Reinoso-Ducoing et al. 2023). This pattern of gene loss mirroring dietary specialisation parallels the genomic reductions observed in other obligate blood-feeders, such as the bedbug *Cimex lectularius* and body lice (Benoit et al. 2016; Xu et al. 2024), reinforcing the paradigm that evolutionary reduction is a recurrent hallmark of the transition to strict haematophagy.

Alongside these losses, the origin of haematophagy was accompanied by a major ancestral gain: a monophyletic family comprising 136 trypsin-like proteases, entirely absent from the predatory lineages examined. Unlike many predator-associated proteases in our dataset, these blood-feeder-restricted trypsins lack a CUB domain (Walker et al. 2017), suggesting a structural divergence from ancestral arthropod-directed venom activity. However, their functional role remains uncertain, as tissue-specific expression data are not yet available for this family. In triatomines, blood-meal digestion in the midgut is primarily mediated by acidic cathepsins rather than trypsins (Henriques et al. 2021), making a major digestive role for this family less evident - though a secondary or modulatory midgut functions cannot be excluded. Alternatively, their sequence similarity to kallikrein-like proteins raises the possibility of a salivary function - potentially paralleling host anti-haemostasis and vasodilation mechanisms mediated by known triatomine salivary components (de Araújo et al. 2012). Nevertheless, sequence similarity alone cannot establish functional equivalence. Determining whether these proteins act in the salivary glands, midgut, or other tissues will require targeted tissue-level transcriptomic and proteomic analyses across developmental stages and feeding conditions.

Crucially, our analysis resolves a major nuance: the molecular architectures characterised in *Rhodnius* and *Triatoma* species do not represent a unified “kissing bug blueprint”. By expanding the comparative lens across 13 reduviid species - including predatory and facultative transitional lineages - our analysis suggests the obligate blood-feeding tribes are the endpoints of a deep, evolutionary divergence. While the ancestral stem of Triatominae shares a conserved core addressing basal physiological stressors (such as ion transport for rapid diuresis), CAFE and positive selection analyses demonstrate that the most pronounced genomic innovations occurred after the tribal split.

Indeed, the two obligate tribes appear to have solved the downstream challenges of blood-feeding through vastly different mechanisms. Triatomini retain larger repertoires of canonical detoxification families than Rhodniini - such as cytochrome P450s, UDP-glycosyltransferases and serpins - suggesting a strategy built on scaling up deeply conserved xenobiotic and immune networks to handle the immense oxidative stress and haem toxicity of the blood meal. This is mirrored in our positive selection data, where Triatomini-specific selection heavily targets oxidative stress and metabolic components (e.g., peroxiredoxin, the TORC2 complex subunit Sin1), and is further reflected in the Triatomini-specific expansion of one cytochrome P450 family, whose copies form a single clade with further species-level duplications while each Rhodniini genome keeps a single copy.

Contrastingly, Rhodniini show contractions of several of these families and smaller detoxification repertoires overall, yet carry 280 tribe-restricted gene families - 70% of them without detectable homology - alongside the nitrophorin lipocalins of their salivary glands. How this tribe survives a blood diet is therefore an open question. Perhaps this tribal divergence reflects their distinct ecologies; Triatomini are more ecologically versatile, inhabiting diverse environments and feeding on mammals, birds, and reptiles - a lifestyle that likely requires a broad xenobiotic detoxification toolkit (Rabinovich et al. 2011; Georgieva et al. 2017). Rhodniini, conversely, are tightly adapted to palm trees and birds (Gaunt & Miles 2000; Rabinovich et al. 2011; Georgieva et al. 2017). Further, the tight association of Rhodniini with bacterial symbionts (e.g. *Rhodococcus rhodnii*) could support their digestion of blood and vitamin production, circumventing the need for a massive detox repertoire as seen in Triatomini (Gilliland et al. 2023; Vallejo et al. 2009). Alternatively, could Rhodniini adaptation be driven in part by their large exclusive core of ∼200 uncharacterised gene families?

This deep genomic divergence between Triatomini and Rhodniini carries immediate implications for Chagas disease vector control. Insecticide resistance - particularly to pyrethroids, the main chemical class used in domestic spraying campaigns - is heavily mediated by the baseline activity of detoxification enzymes such as cytochrome P450s and carboxylesterases (Dulbecco et al. 2018; Mougabure-Cueto et al. 2025; Traverso et al. 2017). Our finding that Triatomini possess a large expanded P450 repertoire compared to Rhodniini suggests that the two tribes have fundamentally different evolutionary potentials for developing insecticide resistance. Treating Triatominae as a uniform target for chemical control could, therefore, ignore profound architectural differences in their xenobiotic metabolism. Future vector control strategies, as well as the development of novel molecular targets, must account for the distinct evolutionary trajectories these two lineages have taken.

In summary, our findings suggest that the transition to blood-feeding in kissing bugs was not a singular genomic leap, but a complex, tribe-divergent evolutionary process. A shared ancestral shedding of generalist metabolic pathways preceded the switch to obligate haematophagy, while subsequent survival of the major vector tribes was achieved through radically different genomic architectures. By combining broad taxonomic sampling with evolutionary modelling, we shed light on the hidden complexities of vector evolution and provide a new, clade-specific framework for understanding the biology of Chagas disease vectors.

## Materials & Methods

### DNA extraction, sequencing, assembly and annotation

Eight genome assemblies were generated for *Belminus herreri* (Triatominae, Bolboderini tribe), *Mepraia spinolai*, *Triatoma infestans* (Triatominae, Triatomini tribe), *Psammolestes arthuri*, *Rhodnius brethesi*, *Rhodnius ecuadoriensis*, *Rhodnius prolixus* (Triatominae, Rhodniini tribe), and *Platymeris biguttatus* (Reduviinae, Psyttalini tribe). For all samples, after homogenisation of the specimens and digestion of the tissue overnight and a short incubation with RNase A (Omega Bio-tek, Norcross, GA, USA), DNA was extracted with DNeasy Blood & Tissue kit (Qiagen, Hilden, Germany). After measuring quantity and integrity, library preparation of the high molecular weight DNA was performed with Ligation Sequencing kits (SQK-LSK109 or SQK-LSK110) using the Long Fragment Buffer, and required materials from New England Biologicals (Ipswich, MA, USA). Libraries were loaded into R9.4.1 flow cells (FLO-MIN106) to be sequenced in a portable single molecule platform for genomic DNA (MinION from Oxford Nanopore Technologies, Oxford, UK). After basecalling using Guppy basecalling suite 5.1.12 (Wick et al. 2019) in GPU mode, long reads were assembled using Flye 2.9-b1768 (Kolmogorov et al. 2019). Draft assembly quality was assessed with Quast (Mikheenko et al. 2018). Gene completeness was assessed using BUSCO 5.7.1 (Simao et al. 2015), comparing against the Hemiptera (hemiptera_odb10). Long-read-only assemblies were polished with one round of Racon 1.5.0 (Vaser et al. 2017) using the short reads, previously aligned to the Flye assembly using minimap2 2.28-r1209 (Li 2018; Li 2021). Illumina short reads were available for all species except *M. spinolai*. *Rhodnius ecuadoriensis* was assembled with a hybrid approach using MaSuRca v4.0.4 (Zimin et al. 2017) and further scaffolded using SSPACE-STANDARD-3.0 (Boetzer et al. 2011). Reference-based scaffolding was performed with RagTag v2.1.0 (Alonge et al. 2022), using the chromosomal level assembly of *T. rubrofasciata* (Liu et al. 2019) as reference for the Triatomini species and for *Belminus herreri*; for the Rhodniini and the *Platymeris biguttatus* sample, the available *R. prolixus* scaffold assembly from NCBI (GCA_000181055.3) was used as reference. The whole genome assemblies were annotated using two approaches: first, a homology based method was performed with the software GeMoMa-1.9.0 (Gene Model Mapper; Keilwagen et al., 2016), using the unmasked genomes and annotations of: *Rhodnius prolixus* (Reduviidae: Triatominae; VectorBase-64_RprolixusCDC_Genome.fasta and VectorBase-64_RprolixusCDC.gff), *Triatoma rubrofasciata* (Reduviidae: Triatominae; Triatoma_chr_assembly.fasta and Triatoma_chr_genome.gff), *Cimex lectularius* strain Harlan isolate CLEC.00 (Cimicomorpha: Cimicidae; GCF_000648675.2 genome and NCBI Cimex lectularius Annotation Release 101) and *Acyrthosiphon pisum* (Hemiptera: Aphididae: Aphidinae; GCF_005508785.2 genome and NCBI Acyrthosiphon pisum Annotation Release 103) as references. The resulting GeMoMa protein and annotation files were used as input for the second approach, as well as available proteins and RNAseq from the same or closely-related species to be annotated, in the online platform Genome Sequence Annotation Server, GenSAS v6.0 pipeline (Humann et al. 2019), which produced the final annotation. Decontamination of the whole genome assemblies was performed using FCS-GX (Astashyn et al. 2024). The annotation gff3 were manually decontaminated, and reported proteins were translated from the decontaminated genomes and annotations using gffread version 0.12.9 (Pertea & Pertea 2020).

### Comparative genomics

In addition to the newly generated annotated assemblies described above, the annotated genomes of *Rhynocoris fuscipes* (Ma et al. 2024) (Harpactorinae, Harpactorini tribe), *Panstrongylus geniculatus* (Canizales-Silva et al. 2025), *Triatoma dimidiata* (Alvarado-Lopez et al. 2024), *Triatoma rubrofasciata* (Liu et al. 2019) and *Triatoma sanguisuga* (Peterson et al. 2025) (Triatominae, Triatomini tribe) were added to the comparative genomics dataset. The longest, complete isoforms were selected to obtain the proteins in the analyses with Agat (Dainat 2024). After filtering before clustering (Laetsch & Blaxter, 2017) and ensuring the longest variant was included, clustering was performed with OrthoFinder version 2.5.5 (Emms and Kelly 2015; Emms and Kelly 2019) with DIAMOND v2.1.8.162 (Buchfink et al., 2021), MAFFT v7.525 (Nakamura et al., 2018), FastTree (Price et al., 2009, Price et al., 2010), STAG and STRIDE (Emms and Kelly, 2015, Emms and Kelly, 2017a, Emms and Kelly, 2017b), to obtain a rooted species tree, orthologues and duplications. The obtained rooted species tree was formatted using TreeViewer v2.2.0 for visualisation (Bianchini and Sánchez-Baracaldo, 2024). Functional annotation of the proteins was performed using InterProScan version 5.68-100.0 (Jones et al., 2014) and eggNOG-mapper v7 (eggNOG database v7) (Hernández-Plaza et al., 2026). To classify orthogroups, initial proteomes were annotated using eggNOG-mapper. For highly expanded orthogroups lacking eggNOG annotations, a secondary targeted search was performed using HMMER searches against the Pfam-A database (v38.2, gathering thresholds) and BLASTp/Diamond against Swiss-Prot (release 2026_03, E ≤ 1e-5).

The protein clusters were analysed with CAFE5 (Mendes et al., 2020) to assess gene family evolution by first converting the rooted species tree to ultrametric (Emms and Kelly, 2019) with an estimated time of divergence of the main clades of Harpactorinae of 50.11 million years ago (MYA) as reference (Hwang and Weirauch, 2012). A total of 12 hypothesised trees were generated with one, two and three different Lambda (rate of gain and loss), respectively, which were tested with a database that had removed the largest two orthogroups for convergence. These were subjected to a first trial of five runs for the base plus error, alpha with 2, 3 and 4 discrete Gamma categories models, each set up with 1000 iterations. After these runs, a tree with two Lambdas was more likely with Gamma k=2 model, so that tree was run 100 times with the Base plus error model with 1000 iterations, to select the most likely error model that was then applied to the 100 runs of the Gamma k=2 model with 1000 iterations, selecting the Gamma k=2 + error model that was more likely for analysis. False discovery rate (Benjamini & Hochberg, 1995) was applied to ensure that only significant gains and losses were reported. Coding sequences were obtained from the genomes with the gff3 using Agat (Dainat, 2024), except for *T. dimidiata* and *P. geniculatus*, where the published cDNA was used instead to pair the CDS with the single copy orthologs multiple sequence protein alignments, using custom-made scripts (see Data Availability).

### Canonical haematophagy-associated gene families

Thirty-eight gene families associated with haematophagy (*sensu* Arcà & Ribeiro 2018, plus standard insect detoxification and digestion families) were defined by their Pfam domains **(Supplementary Table S4)** across nine categories: chemosensory, detoxification, digestion, salivary, transport, iron/haem, cuticle, lipid storage and immunity. Each Pfam domain belongs to one family only. For each orthogroup, the share of its informatively annotated members carrying at least one Pfam domain of each family was computed. The orthogroup was assigned to the family with the largest share if that share was at least 50% and strictly greater than the next family’s; ties and lower shares were left unassigned. Family copy numbers per species were summed over member orthogroups and normalised to copies per 10,000 genes by dividing by the species’ number of genes in the 18,218 count-matrix orthogroups.

### Gene trees

For each focal orthogroup, outgroup sequences were identified by BLASTp (Altschul et al. 1990, 1997) against the NCBI non-redundant Hemiptera protein database excluding Reduviidae (O’Leary et al. 2024). The six hits with the lowest e-values were selected, retaining one sequence per species and prioritising taxonomic diversity in the case of ties (**Supplementary Table S7**). Outgroup sequences were combined with the orthogroup proteins and aligned using MAFFT 7.511 with the G-INS-i algorithm and 1000 iterations (Katoh et al. 2005). Sections with poor alignment or multiple gaps were automatically removed with trimAl v1.5.rev1, using a gap threshold of 30%, and sequences with more than 50% missing data in the trimmed alignment were excluded. Best-fit amino acid substitution models were selected with ModelTest-NG v0.1.7 (Darriba et al. 2020) under the Bayesian information criterion (BIC, Schwarz 1978). Maximum-likelihood gene trees were inferred in IQ-tree v3.0.1 (Wong et al. 2026) under the selected model, with branch support assessing using 1000 replicates each of ultrafast bootstrap (UFBoot) and Shimodaira-Hasegawa-like approximate likelihood-ratio test (SH-aLRT). Trees were rooted on the outgroup sequences and visualised in TreeViewer v2.2.0 (Bianchini and Sánchez-Baracaldo, 2024).

### Estimation of sequence evolution

We analysed the rate of non-synonymous versus synonymous substitutions in single copy orthologs (SCO, hereafter). The protein coding sequences (CDS, hereafter) of the SCO protein alignments retrieved from OrthoFinder (Emms and Kelly, 2019), were obtained by searching the CDS - or cDNA in the case of *P. geniculatus* and *T. dimidiata* - with tblastn 2.12.0+ (Altschul et al. 1990, 1997). Each pair composed of SCO proteins with their CDS were processed by the software PAL2NAL (Suyama et al., 2006); the alignments were inspected by tblastn, and CDS gaps, stops and overhangs were removed with custom python scripts (Van Rossum & Drake, 2009) and then rerun with PAL2NAL. The files were then selected to have at least 40 nucleotides per alignment and reformatted in sequential phylip format, reducing the headers and concatenated into one file. This concatenated sequential phylip file was used as input for CODEML, part of the PAML v4.10.7 package (Yang, 2007), which uses maximum likelihood to perform phylogenetic analyses, along with the unrooted species tree. The branch-site models were evaluated selecting model M2a for site heterogeneous omega, which were compared with their null model, where the value of omega for foreground branches is fixed on 1. The branches evaluated as foreground were *B. herreri*, Rhodniini, Triatomini, and Triatominae, respectively. The Bayes empirical Bayes (BEB) method (Yang et al., 2005) implemented in CODEML was used to find the sites under positive selection in the branch-site models applying the likelihood ratio test to the maximum-likelihood estimates with modifications of the Find_bestmodel.R for the branch-site model to run on several genes in R (Alvarez-Carretero et al., 2023; R Core Team 2024), with Benjamini-Hochberg false discovery rate correction (Benjamini and Hochberg, 1995).

## Acknowledgements

We are deeply grateful to João Aristeu da Rosa from Brasil, Miguel Saavedra from Chile, César Hernández, Ever Vela Vela and Carlos Armando Escobar Velandia from the Public Health Laboratory, Secretariat of Health of Meta, Colombia, for their valuable triatomine samples. Without their contributions, this work would not have been possible. We also thank Nathalia Ballesteros, Nicolás Luna, Clara Gyhrs, Brendan Robertson, María Algueró, Wendy Liu, Luis Enrique Hernández, Alexandru Barcan, and many others for their valuable assistance in the wet lab, sequencing, data processing, and their ongoing encouragement. Finally, we thank the members of the School of Biodiversity, One Health and Veterinary Medicine (SBOHVM) for providing a supportive and encouraging research environment.

## Data Availability

All newly generated genome assemblies are deposited in NCBI under BioProject accession PRJNA1578419 (individual accessions listed in Supplementary Table S1). Analysis scripts used in this study are publicly available on GitHub at https://github.com/kpdickson/reduviid-compgen and https://github.com/aebaci/reduviid-compgen.

## References

Alonge, M., Lebeigle, L., Kirsche, M., Jenike, K., Ou, S., Aganezov, S., Wang, X., Lippman, Z. B., Schatz, M. C. & Soyk, S. 2022. Automated assembly scaffolding using RagTag elevates a new tomato system for highthroughput genome editing. Genome Biol, 23, 258. 10.1186/s13059-022-02823-7

Altschul, S. F., Gish, W., Miller, W., Myers, E. W. & Lipman, D. J. 1990. Basic local alignment search tool. J Mol Biol, 215, 403–410. 10.1016/S0022-2836(05)80360-2

Altschul, S. F., Madden, T. L., Schaffer, A. A., Zhang, J. H., Zhang, Z., Miller, W. & Lipman, D. J. 1997. Gapped BLAST and PSI-BLAST: a new generation of protein database search programs. Nucleic Acids Res, 25, 3389–3402. 10.1093/nar/25.17.3389

Alvarado-Lopez, M. A., Cantillo-Barraza, O., Hernández, C., Granada, Y., Llewellyn, M. S., Ramírez, J. D., Wellcome Sanger Institute Tree Of Life Management, S. A. L. T., Wellcome Sanger Institute Scientific Operations: Sequencing, O., Wellcome Sanger Institute Tree Of Life Core Informatics, T. & Tree Of Life Core Informatics, C. 2024. The genome sequence of the kissing bug, *Triatoma dimidiata* (Latreille, 1811). Wellcome Open Res, 9, 728. 10.12688/wellcomeopenres.23631.1

Alvarenga, E. S. L., Mansur, J. F., Justi, S. A., Figueira-Mansur, J., dos Santos, V. M., Lopez, S. G., Masuda, H., Lara, F. A., Melo, A. C. A., Moreira, M. F. 2016. Chitin is a component of the *Rhodnius prolixus* midgut. Insect Biochem Mol Biol, 69, 61–70. 10.1016/j.ibmb.2015.04.003

Alvarez-Carretero, S., Kapli, P. & Yang, Z. H. 2023. Beginner’s Guide on the Use of PAML to Detect Positive Selection. Mol Biol Evol, 40, msad041. 10.1093/molbev/msad041

Araújo, C. A. C., Waniek, P. J., Stock, P., Mayer, C., Jansen, A. M., Schaub, G. A. 2006. Sequence characterization and expression patterns of defensin and lysozyme encoding genes from the gut of the reduviid bug *Triatoma brasiliensis*. Insect Biochem Mol Biol, 36(7), 547–560. 10.1016/j.ibmb.2006.04.003

Arcà, B., Ribeiro, J. M. C. 2018. Saliva of hematophagous insects: a multifaceted toolkit. Curr Opin Insect Sci, 29, 102–109. 10.1016/j.cois.2018.07.012

Astashyn, A., Tvedte, E. S., Sweeney, D., Sapojnikov, V., Bouk, N., Joukov, V., Mozes, E., Strope, P. K., Sylla, P. M., Wagner, L., Bidwell, S. L., Brown, L. C., Clark, K., Davis, E. W., Smith-White, B., Hlavina, W., Pruitt, K. D., Schneider, V. A. & Murphy, T. D. 2024. Rapid and sensitive detection of genome contamination at scale with FCS-GX. Genome Biol, 25, 60. 10.1186/s13059-024-03198-7

Benjamini, Y., Hochberg, Y. 1995. Controlling the False Discovery Rate: A Practical and Powerful Approach to Multiple Testing. J R Stat Soc Series B Stat Methodol, 57, 289–300. 10.1111/j.2517-6161.1995.tb02031.x

Benoit, J., Adelman, Z., Reinhardt, K. et al. 2016. Unique features of a global human ectoparasite identified through sequencing of the bed bug genome. Nat Commun 7, 10165. 10.1038/ncomms10165

Bianchini, G. & Sánchez-Baracaldo, P. 2024. TreeViewer: Flexible, modular software to visualise and manipulate phylogenetic trees. Ecol Evol, 14, e10873. 10.1002/ece3.10873

Boetzer, M., Henkel, C. V., Jansen, H. J., Butler, D. & Pirovano, W. 2011. Scaffolding pre-assembled contigs using SSPACE. Bioinformatics, 27, 578–579. 10.1093/bioinformatics/btq683

Buchfink, B., Reuter, K. & Drost, H. G. 2021. Sensitive protein alignments at tree-of-life scale using DIAMOND. Nat Methods, 18, 366–368. 10.1038/s41592-021-01101-x

Campetella F, Ignell R, Beutel R, Hansson BS, Sachse S. 2021. Comparative dissection of the peripheral olfactory system of the Chagas disease vectors *Rhodnius prolixus* and *Rhodnius brethesi*. PLoS Negl Trop Dis 15:e0009098. 10.1371/journal.pntd.0009098

Canizales-Silva, C., Alvarado-Lopez, M. A., Hernández, C., Ospina, C., Vallejo, G. A., Llewellyn, M. S., Ramírez, J. D., Wellcome Sanger Institute Tree Of Life Management, S. A. L. T., Wellcome Sanger Institute Scientific Operations: Sequencing, O., Wellcome Sanger Institute Tree Of Life Core Informatics, T. & Tree Of Life Core Informatics, C. 2025. The genome sequence of the kissing bug, *Panstrongylus geniculatus* (Latreille, 1811). Wellcome Open Res, 10, 43. 10.12688/wellcomeopenres.23631.1

Catalá, S. S. 1997. Antennal sensilla of Triatominae (Hemiptera, Reduviidae): a comparative study of five genera. Int J Insect Morphol Embryol, 26(2), 67–73. 10.1016/S0020-7322(97)00014-7

Catalá, S., Schofield, C. 1994. Antennal sensilla of *Rhodnius*. J Morphol, 219(2), 193–203. 10.1002/jmor.1052190208

Dainat, J. 2024. AGAT: Another Gff Analysis Toolkit to handle annotations in any GTF/GFF format. (Version v1.4.0). Zenodo. 10.5281/zenodo.3552717

Darriba, D., Posada, D., Kozlov, A. M., Stamatakis, A., Morel, B., Flouri, T. 2020. ModelTest-NG: a new and scalable tool for the selection of DNA and protein evolutionary models. Mol Biol Evol, 37(1), 291–294. 10.1093/molbev/msz189

de Araújo, C. N., Bussacos, A. C., Sousa, A. O., Hecht, M. M., Teixeira, A. R. L. 2012. Interactome: Smart hematophagous triatomine salivary gland molecules counteract human hemostasis during meal acquisition. J Proteom, 75(13), 3829–3841. 10.1016/j.jprot.2012.05.001

de Oliveira, J., Ravazi, A., Souza, E. D. S., Moreira, F. F. F., Galvão, C., da Rosa, J. A., Alevi, K. C. C. 2017. Study of the Salivary Glands in Triatominae (Hemiptera, Reduviidae, Triatominae): Their Color and Application to the Chagas Disease Vector Evolution. Am J Trop Med Hyg, 97(3), 771–773. 10.4269/ajtmh.16-0814

Dulbecco, A.B., Moriconi, D.E., Calderón-Fernández, G.M. et al. 2018. Integument CYP genes of the largest genome-wide cytochrome P450 expansions in triatomines participate in detoxification in deltamethrin-resistant *Triatoma infestans*. Sci Rep, 8, 10177. 10.1038/s41598-018-28475-x

Duran, P., Sinani, E. & Depickere, S. 2016. On triatomines, cockroaches and haemolymphagy under laboratory conditions: new discoveries. Mem Inst Oswaldo Cruz, 111, 605–613. 10.1590/0074-02760160027

Emms, D. M. & Kelly, S. 2015. OrthoFinder: solving fundamental biases in whole genome comparisons dramatically improves orthogroup inference accuracy. Genome Biol, 16, 157. 10.1186/s13059-015-0721-2

Emms, D. M. & Kelly, S. 2017a. STAG: species tree inference from all genes. bioRxiv. 10.1101/267914

Emms, D. M. & Kelly, S. 2017b. STRIDE: Species Tree Root Inference from Gene Duplication Events. Mol Biol Evol, 34, 3267–3278. 10.1093/molbev/msx259

Emms, D. M. & Kelly, S. 2019. OrthoFinder: phylogenetic orthology inference for comparative genomics. Genome Biol, 20, 238. 10.1186/s13059-019-1832-y

Fernando, D. D., Fischer, K. 2020. Proteases and pseudoproteases in parasitic arthropods of clinical importance. FEBS J, 287, 4284–4299. 10.1111/febs.15546

Ferreira, C. M., Stiebler, R., Saraiva, F. M., Lechuga, G. C., Walternuno, A. B., Bourguignon, S. C., Gonzalez, M. S., Azambuja, P., Gandara, A. C. P., Menna-Barreto, R. F. S., Paiva-Silva, G. O., Paes, M. C. & Oliveira, M. F. 2018. Heme crystallization in a Chagas disease vector acts as a redox-protective mechanism to allow insect reproduction and parasite infection. PLoS Negl Trop Dis, 12, e0006661. 10.1371/journal.pntd.0006661

Garrido, R., Campos-Soto, R., Quiroga, N. and Botto-Mahan, C. 2021. Bloodmeal-stealing in wild-caught *Mepraia spinolai* (Hemiptera: Reduviidae), a sylvatic vector of *Trypanosoma cruzi*. Ecol Entomol, 46, 681–683. 10.1111/een.12999

Gaunt, M., Miles, M. 2000. The ecotopes and evolution of triatomine bugs (triatominae) and their associated trypanosomes. Mem Inst Oswaldo Cruz, 95, 557–565. 10.1590/S0074-02762000000400019

Georgieva, A. Y., Gordon, E. R. L. & Weirauch, C. 2017. Sylvatic host associations of Triatominae and implications for Chagas disease reservoirs: a review and new host records based on archival specimens. Peerj, 5, e3826. 10.7717/peerj.3826

Gilliland, C. A., Patel, V., Mccormick, A. C., Mackett, B. M., Vogel, K. J. 2023. Using axenic and gnotobiotic insects to examine the role of different microbes on the development and reproduction of the kissing bug *Rhodnius prolixus* (Hemiptera: Reduviidae). Molec Ecol, 32, 920–935. 10.1111/mec.16800

Habib, I., Gilliland, C. A., Tarabai, H., Moons, T., Simmonds, T. J., Sim, S. B., … Novakova, E. (2026). Highly contiguous genomes of *Rhodnius prolixus* and *Triatoma rubida* reveal the molecular basis of haematophagy evolution in Triatominae. bioRxiv, 2026–08.

Henriques, B. S., Gomes, B., Oliveira, P. L., Garcia, E. S., Azambuja, P., Genta F. A. 2021. Characterization of the Temporal Pattern of Blood Protein Digestion in *Rhodnius prolixus*: First Description of Early and Late Gut Cathepsins. Front Physiol, 11, 509310. 10.3389/fphys.2020.509310

Hernández-Plaza A, Deng Z, Robledo-Yagüe F, Szklarczyk D, von Mering C, Bork P, Huerta-Cepas J. 2026. eggNOG v7: phylogeny-based orthology predictions and functional annotations. Nucleic Acids Research 54:D402–D408. 10.1093/nar/gkaf1249

Humann, J. L., Lee, T., Ficklin, S. & Main, D. 2019. Structural and Functional Annotation of Eukaryotic Genomes with GenSAS. In: Kollmar, M. (eds) Gene Prediction. Methods in Molecular Biology, 1962, 29–51. Humana, New York, NY. 10.1007/978-1-4939-9173-0_3

Hwang, W. S. & Weirauch, C. 2012. Evolutionary history of assassin bugs (Insecta: Hemiptera: Reduviidae): insights from divergence dating and ancestral state reconstruction. PLoS One, 7, e45523. 10.1371/journal.pone.0045523

Jevtov, I., Zacharogianni, M., van Oorschot, M. M., van Zadelhoff, G., Aguilera-Gomez, A., Vuillez, I., Braakman, I., Hafen, E., Stocker, H., Rabouille. 2015. TORC2 mediates the heat stress response in *Drosophila* by promoting the formation of stress granules. J Cell Sci, 128(14), 2497–2508. 10.1242/jcs.168724

Jones, P., Binns, D., Chang, H. Y., Fraser, M., Li, W., Mcanulla, C., Mcwilliam, H., Maslen, J., Mitchell, A., Nuka, G., Pesseat, S., Quinn, A. F., Sangrador-Vegas, A., Scheremetjew, M., Yong, S. Y., Lopez, R. & Hunter, S. 2014. InterProScan 5: genome-scale protein function classification. Bioinformatics, 30, 1236–1240. 10.1093/bioinformatics/btu031

Katoh, K., Kuma, K. I., Toh, H., Miyata, T. 2005. MAFFT version 5: improvement in accuracy of multiple sequence alignment. Nucleic Acids Res, 33(2), 511–518. 10.1093/nar/gki198

Keilwagen, J., Wenk, M., Erickson, J. L., Schattat, M. H., Grau, J. & Hartung, F. 2016. Using intron position conservation for homology-based gene prediction. Nucleic Acids Res, 44, e89. 10.1093/nar/gkw092

Kieran, T.J., Gordon, E.R.L., Zaldívar-Riverón, A., Ibarra-Cerdeña, C.N., Glenn, T.C., Weirauch, C. 2021. Ultraconserved elements reconstruct the evolution of Chagas disease-vectoring kissing bugs (Reduviidae: Triatominae). Syst Entomol, 46, 725–740. 10.1111/syen.12485

Kolmogorov, M., Yuan, J., Lin, Y. & Pevzner, P. A. 2019. Assembly of long, error-prone reads using repeat graphs. Nat Biotechnol, 37, 540–546. 10.1038/s41587-019-0072-8

Laetsch, D. R. & Blaxter, M. L. 2017. KinFin: Software for Taxon-Aware Analysis of Clustered Protein Sequences. G3-Genes Genomes Genetics, 7, 3349–3357. 10.1534/g3.117.300233

Lahondère, C., Insausti, T. C., Paim, R. M. M., Luan, X. J., Belev, G., Pereira, M. H., Ianowski, J. P. & Lazzari, C. R. 2017. Countercurrent heat exchange and thermoregulation during blood-feeding in kissing bugs. Elife, 6, e26107. 10.7554/eLife.26107

Lazzari, C. R., Pereira, M. H. & Lorenzo, M. G. 2013. Behavioural biology of Chagas disease vectors. Mem Inst Oswaldo Cruz, 108 Suppl 1, 34–47. 10.1590/0074-0276130409

Leyria, J., Orchard, I., Lange, A. B. 2020. What happens after a blood meal? A transcriptome analysis of the main tissues involved in egg production in *Rhodnius prolixus*, an insect vector of Chagas disease. PLoS Negl Trop Dis, 14(10), e0008516. 10.1371/journal.pntd.0008516

Li, H. 2018. Minimap2: pairwise alignment for nucleotide sequences. Bioinformatics, 34, 3094–3100. 10.1093/bioinformatics/bty191

Li, H. 2021. New strategies to improve minimap2 alignment accuracy. Bioinformatics, 37, 4572–4574. 10.1093/bioinformatics/btab705

Liu, Q., Guo, Y., Zhang, Y., Hu, W., Li, Y., Zhu, D., Zhou, Z., Wu, J., Chen, N. & Zhou, X. N. 2019. A chromosomal-level genome assembly for the insect vector for Chagas disease, *Triatoma rubrofasciata*. Gigascience, 8, giz089. 10.1093/gigascience/giz089

Ma, L., Duan, Y., Wu, Y., Yang, H., Deng, H., Liu, X., Zhao, T., Zhao, Y., Tian, L., Song, F., Sota, T., Cai, W. & Li, H. 2024. Comparative genomic analyses on assassin bug *Rhynocoris fuscipes* (Hemiptera: Reduviidae) reveal genetic bases governing the diet-shift. iScience, 27, 110411. 10.1016/j.isci.2024.110411

Masonick, P. K., Knyshov, A., Gordon, E. R., Forero, D., Hwang, W. S., Hoey-Chamberlain, R., Bush, T., Castillo, S., Hernandez, M., Ramirez, J., Standring, S., Zhang, J. & Weirauch, C. 2025. A revised classification of the assassin bugs (Hemiptera: Heteroptera: Reduviidae) based on combined analysis of phylogenomic and morphological data. Syst Entomol, 50, 102–138. 10.1111/syen.12646

Mendes, F. K., Vanderpool, D., Fulton, B. & Hahn, M. W. 2020. CAFE 5 models variation in evolutionary rates among gene families. Bioinformatics, 36, 5516–5518. 10.1093/bioinformatics/btaa1022

Merle, M., Mougel, F., Klopp, C., Rignault, G., Capdevielle Dulac, C., Folly-Ramos, E., … Harry, M. (2026). Collection of genomic and transcriptomic resources for *Rhodnius* kissing bugs, vectors of Chagas disease. Scientific Data, 1–14.

Mikheenko, A., Prjibelski, A., Saveliev, V., Antipov, D. & Gurevich, A. 2018. Versatile genome assembly evaluation with QUAST-LG. Bioinformatics, 34, i142–i150. 10.1093/bioinformatics/bty266

Mougabure-Cueto, G., Fronza, G., Nattero, J. 2025. What happens when the insecticide does not kill? A review of sublethal toxicology and insecticide resistance in triatomines. Med Vet Entomol, 1–17. 10.1111/mve.12753

Nakamura, T., Yamada, K. D., Tomii, K. & Katoh, K. 2018. Parallelization of MAFFT for large-scale multiple sequence alignments. Bioinformatics, 34, 2490–2492. 10.1093/bioinformatics/bty121

O’leary, N. A., Cox, E., Holmes, J. B., Anderson, W. R., Falk, R., Hem, V., … Schneider, V. A. 2024. Exploring and retrieving sequence and metadata for species across the tree of life with NCBI Datasets. Sci Data, 11(1), 732 10.1038/s41597-024-03571-y

Orchard I., Al-Dailami A. N., Leyria J., Lange A. B. 2023. Malpighian tubules of *Rhodnius prolixus*: More than post-prandial diuresis. Front Insect Sci, 3, 1167889. 10.3389/finsc.2023.1167889

Otálora-Luna, F., Páez-Rondón, O., Aldana, E. & Sandoval Ramírez, C. M. 2021. Orientation of *Belminus* triatomines to cockroaches and cockroaches’ fecal volatiles: an ethological approach. Acta Ethol, 24, 53–66. 10.1007/s10211-021-00361-2

Ouali, R., Vieira, L. R., Salmon, D. & Bousbata, S. 2022. *Rhodnius prolixus* hemolymph immuno-physiology: Deciphering the systemic immune response triggered by *Trypanosoma cruzi* establishment in the vector using quantitative proteomics. Cells, 11, 1449. 10.3390/cells11091449

Paim, R. M. M., Araujo, R. N., Leis, M., Sant’anna, M. R. V., Gontijo, N. F., Lazzari, C. R. & Pereira, M. H. 2016. Functional evaluation of Heat Shock Proteins 70 (HSP70/HSC70) on *Rhodnius prolixus* (Hemiptera, Reduviidae) physiological responses associated with feeding and starvation. Insect Biochem Mol Biol, 77, 10–20. 10.1016/j.ibmb.2016.07.011

Paiva-Silva, G. O., Cruz-Oliveira, C., Nakayasu, E. S., Maya-Monteiro, C. M., Dunkov, B. C., Masuda, H., Almeida, I. C. & Oliveira, P. L. 2006. A heme-degradation pathway in a blood-sucking insect. Proc Natl Acad Sci Usa, 103, 8030–8035. 10.1073/pnas.0602224103

Paluzzi, J.-P., Yeung, C., O’donnell, M. J. 2013. Investigations of the signaling cascade involved in diuretic hormone stimulation of Malpighian tubule fluid secretion in *Rhodnius prolixus*. J Insect Physiol, 59(12), 1179–1185. 10.1016/j.jinsphys.2013.09.005

Pertea, G., Pertea, M. (2020). GFF utilities: GffRead and GffCompare [version 2; peer review: 3 approved]. F1000Research, 9, 304.

Peterson, J. K., Macdonald, M. L. & Ellis, V. A. 2025. First whole-genome sequence of *Triatoma sanguisuga* (Le Conte, 1855), vector of Chagas disease. G3 (Bethesda), 15, jkae308. 10.1093/g3journal/jkae308

Price, M. N., Dehal, P. S. & Arkin, A. P. 2009. FastTree: Computing Large Minimum Evolution Trees with Profiles instead of a Distance Matrix. Mol Biol Evol, 26, 1641–1650. 10.1093/molbev/msp077

Price, M. N., Dehal, P. S. & Arkin, A. P. 2010. FastTree 2-Approximately Maximum-Likelihood Trees for Large Alignments. PLoS One, 5, e9490. 10.1371/journal.pone.0009490

R CORE TEAM. 2024. R: A Language and Environment for Statistical Computing. Vienna, Austria: R Foundation for Statistical Computing. URL https://www.R-project.org/

Rabinovich, J. E., Kitron, U. D., Obed, Y., Yoshioka, M., Gottdenker, N., Chaves, L. F. 2011. Ecological patterns of blood-feeding by kissing-bugs (Hemiptera: Reduviidae: Triatominae). Mem Inst Oswaldo Cruz, 106(4), 479–494. 10.1590/S0074-02762011000400016

Reynoso-Ducoing, O. A., González-Rete, B., Díaz, E., Candelas-Otero, F. N., López-Aviña, J. A., Cabrera-Bravo, M., Bucio-Torres, M. I., Torres-Gutiérrez, E., Salazar-Schettino, P. M.. 2023. Expression of Proteins, Glycoproteins, and Transcripts in the Guts of Fasting, Fed, and *Trypanosoma cruzi*-Infected Triatomines: A Systematic Review. Pathogens 12(9), 1124. 10.3390/pathogens12091124

Ribeiro, J. M., Schneider, M., Isaias, T., Jurberg, J., Galvão, C., Guimarães, J. A. 1998. Role of salivary antihemostatic components in blood feeding by triatomine bugs (Heteroptera). J Med Entomol 35, 599–610

Ribeiro, J. M., Genta, F. A., Sorgine, M. H., Logullo, R., Mesquita, R. D., Paiva-Silva, G. O., … Oliveira, P. L. 2014. An insight into the transcriptome of the digestive tract of the bloodsucking bug, *Rhodnius prolixus*. PLoS Negl Trop Dis, 8(1), e2594. 10.1371/journal.pntd.0002594

Sandoval, C. M., Ortiz, N., Jaimes, D., Lorosa, E., Galvao, C., Rodriguez, O., Scorza, J. V. & Gutierrez, R. 2010. Feeding behaviour of *Belminus ferroae* (Hemiptera: Reduviidae), a predaceous Triatominae colonizing rural houses in Norte de Santander, Colombia. Med Vet Entomol, 24, 124–131. 10.1111/j.1365-2915.2010.00868.x

Santiago, P. B., Charneau, S., Mandacaru, S. C., Bentes, K., Bastos, I. M. D., de Sousa, M. V., Ricart, C. A. O., de Araujo, C. N. & Santana, J. M. 2020. Proteomic mapping of multifunctional complexes within triatomine saliva. Front Cell Infect Microbiol, 10, 459. 10.3389/fcimb.2020.00459

Schwarz, G. 1978. Estimating the dimension of a model. Ann Stat, 6(2), 461–464.

Simao, F. A., Waterhouse, R. M., Ioannidis, P., Kriventseva, E. V. & Zdobnov, E. M. 2015. BUSCO: assessing genome assembly and annotation completeness with single-copy orthologs. Bioinformatics, 31, 3210–3212. 10.1093/bioinformatics/btv351

Staniscuaski, F., Paluzzi, J. P., Real-Guerra, R., Carlini, C. R. & Orchard, I. 2013. Expression analysis and molecular characterization of aquaporins in *Rhodnius prolixus*. J Insect Physiol, 59, 1140–1150. 10.1016/j.jinsphys.2013.08.013

Steverding, D. 2014. The history of Chagas disease. Parasit Vectors 7, 317. 10.1186/1756-3305-7-317

Suyama, M., Torrents, D. & Bork, P. 2006. PAL2NAL: robust conversion of protein sequence alignments into the corresponding codon alignments. Nucleic Acids Res, 34, W609–W612. 10.1093/nar/gkl315

Traverso, L., Lavore, A., Sierra, I., Palacio, V., Martinez-Barnetche, J., Latorre-Estivalis, J. M., et al. 2017. Comparative and functional triatomine genomics reveals reductions and expansions in insecticide resistance-related gene families. PLoS Negl Trop Dis, 11(2), e0005313. 10.1371/journal.pntd.0005313

Vallejo, G. A., Guhl, F., Schaub, G. A. 2009. Triatominae–*Trypanosoma cruzi/T. rangeli*: Vector–parasite interactions. Acta Trop, 110(2-3), 137–147. 10.1016/j.actatropica.2008.10.001

van Rossum, G. & Drake, F. L. 2009. Python 3 Reference Manual. Scotts Valley, CA: CreateSpace. 978-1-4414-1269-0.

Vaser, R., Sovic, I., Nagarajan, N. & Sikic, M. 2017. Fast and accurate de novo genome assembly from long uncorrected reads. Genome Res, 27, 737–746. 10.1101/gr.214270.116

Waleckx, E., Gourbière, S., & Dumonteil, E. 2015. Intrusive versus domiciliated triatomines and the challenge of adapting vector control practices against Chagas disease. Mem Inst Oswaldo Cruz, 110(3), 324–338. 10.1590/0074-02760140409

Walker, A. A., Madio, B., Jin, J. J., Undheim, E. A. B., Fry, B. G. & King, G. F. 2017. Melt With This Kiss: Paralyzing and Liquefying Venom of The Assassin Bug *Pristhesancus plagipennis* (Hemiptera: Reduviidae). Mol Cell Proteomics, 16, 552–566. 10.1074/mcp.M116.063321

Weirauch, C. 2008. Cladistic analysis of Reduviidae (Heteroptera: Cimicomorpha) based on morphological characters. Syst Entomol, 33, 229–274. 10.1111/j.1365-3113.2007.00417.x

Wick, R. R., Judd, L. M. & Holt, K. E. 2019. Performance of neural network basecalling tools for Oxford Nanopore sequencing. Genome Biol, 20, 129. 10.1186/s13059-019-1727-y

Wong, T. K., Ly-Trong, N., Ren, H., Demotte, P., Baños, H., Roger, A. J., … Minh, B. Q. 2026. IQ-TREE 3: phylogenomic inference software using complex evolutionary models. Mol Biol Evol, 43(5), msag117. 10.1093/molbev/msag117

Xu, Y., Ma, L., Liu, S., Liang, Y., Liu, Q., He, Z., Tian, L., Duan, Y., Cai, W., Li, H., Song, F. 2024 Chromosome-level genome of the poultry shaft louse *Menopon gallinae* provides insight into the host-switching and adaptive evolution of parasitic lice, GigaScience, 13, giae004, 10.1093/gigascience/giae004

Yang, Z. H., Wong, W. S. W. & Nielsen, R. 2005. Bayes empirical Bayes inference of amino acid sites under positive selection. Mol Biol Evol, 22, 1107–1118. 10.1093/molbev/msi097

Yang, Z. H. 2007. PAML 4: Phylogenetic analysis by maximum likelihood. Mol Biol Evol, 24, 1586–1591. 10.1093/molbev/msm088

Zdenek, C. N., Cardoso, F. C., Robinson, S. D., Mercedes, R. S., Raidjoe, E. R., Hernandez-Vargas, M. J., Jin, J., Corzo, G., Vetter, I., King, G. F., Fry, B. G. & Walker, A. A. 2024. Venom exaptation and adaptation during the trophic switch to blood-feeding by kissing bugs. iScience, 27, 110723. 10.1016/j.isci.2024.110723

Zhang, G., Weirauch, C. 2014. Molecular phylogeny of Harpactorini (Insecta: Reduviidae): correlation of novel predation strategy with accelerated evolution of predatory leg morphology. Cladistics, 30, 339–351. 10.1111/cla.12049

Zimin, A. V., Puiu, D., Luo, M. C., Zhu, T., Koren, S., Marcais, G., Yorke, J. A., Dvorak, J. & Salzberg, S. L. 2017. Hybrid assembly of the large and highly repetitive genome of *Aegilops tauschii*, a progenitor of bread wheat, with the MaSuRCA mega-reads algorithm. Genome Res, 27, 787–792. 10.1101/gr.213405.116

Zumaya-Estrada, F. A., Martínez-Barnetche, J., Lavore, A., Rivera-Pomar, R., Rodríguez, M. H. 2018. Comparative genomics analysis of triatomines reveals common first line and inducible immunity-related genes and the absence of Imd canonical components among hemimetabolous arthropods. Parasit Vectors, 11(1), 48. 10.1186/s13071-017-2561-2

