## Supplementary Figures 1-5 & Tables 1-7 for "Divergent genomic routes to blood-feeding in the two major kissing bug tribes, vectors of *Trypanosoma cruzi*"

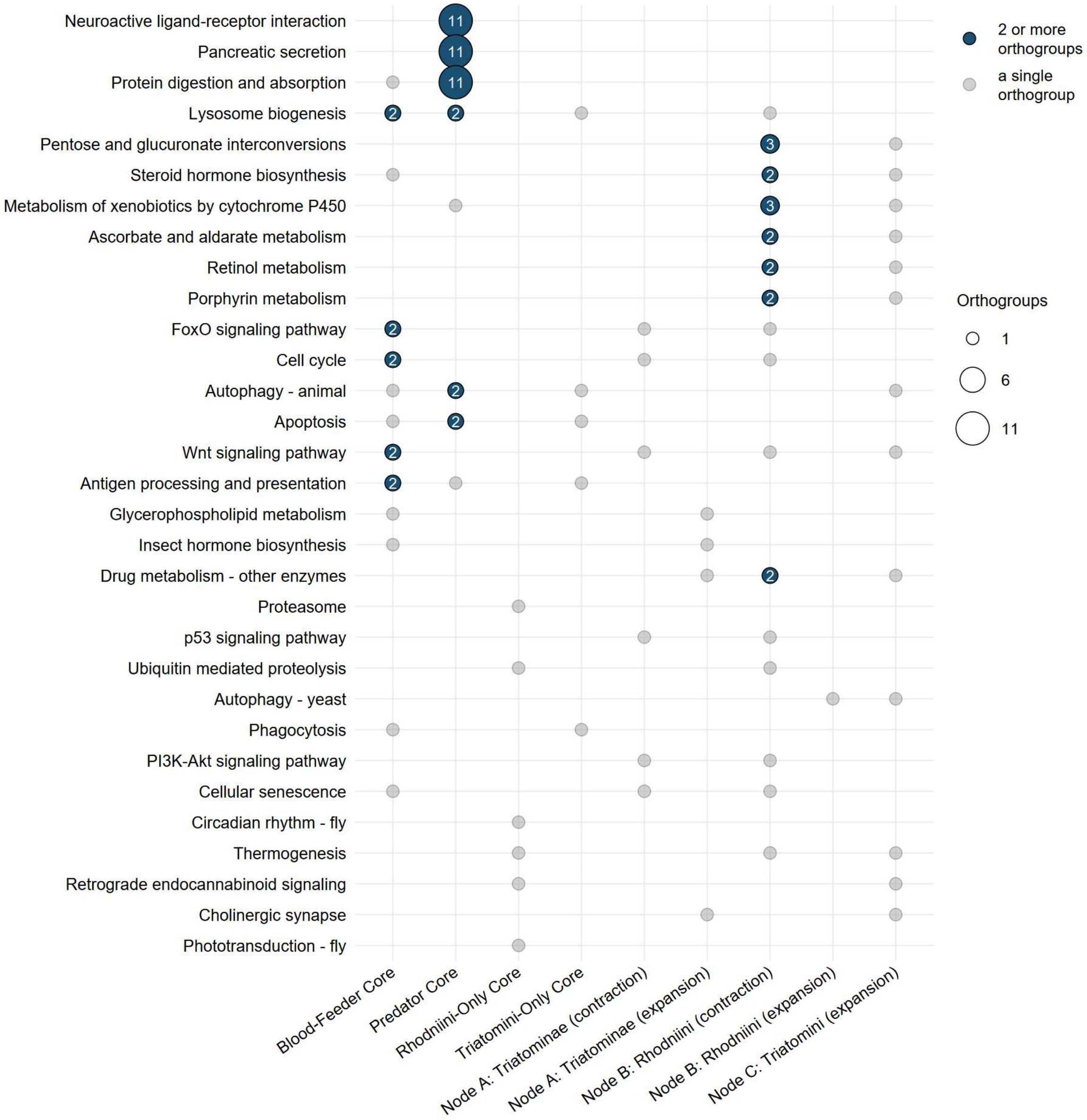

Neuroactive ligand-receptor interaction
11
Pancreatic secretion
11
Protein digestion and absorption
11
Lysosome biogenesis
2
2
Pentose and glucuronate interconversions
3
Steroid hormone biosynthesis
2
Metabolism of xenobiotics by cytochrome P450
3
Ascorbate and aldarate metabolism
2
Retinol metabolism
2
Porphyrin metabolism
2
FoxO signaling pathway
2
Cell cycle
2
Autophagy - animal
2
Apoptosis
2
Wnt signaling pathway
2
Antigen processing and presentation
2
Glycerophospholipid metabolism
Insect hormone biosynthesis
Drug metabolism - other enzymes
2
Proteasome
p53 signaling pathway
Ubiquitin mediated proteolysis
Autophagy - yeast
Phagocytosis
PI3K-Akt signaling pathway
Cellular senescence
Circadian rhythm - fly
Thermogenesis
Retrograde endocannabinoid signaling
Cholinergic synapse
Phototransduction - fly
Blood-Feeder Core
Predator Core
Rhodniini-Only Core
Triatomini-Only Core
Node A: Triatominae (contraction)
Node A: Triatominae (expansion)
Node B: Rhodniini (contraction)
Node B: Rhodniini (expansion)
Node C: Triatomini (expansion)
2 or more orthogroups
a single orthogroup
Orthogroups
1
6
11

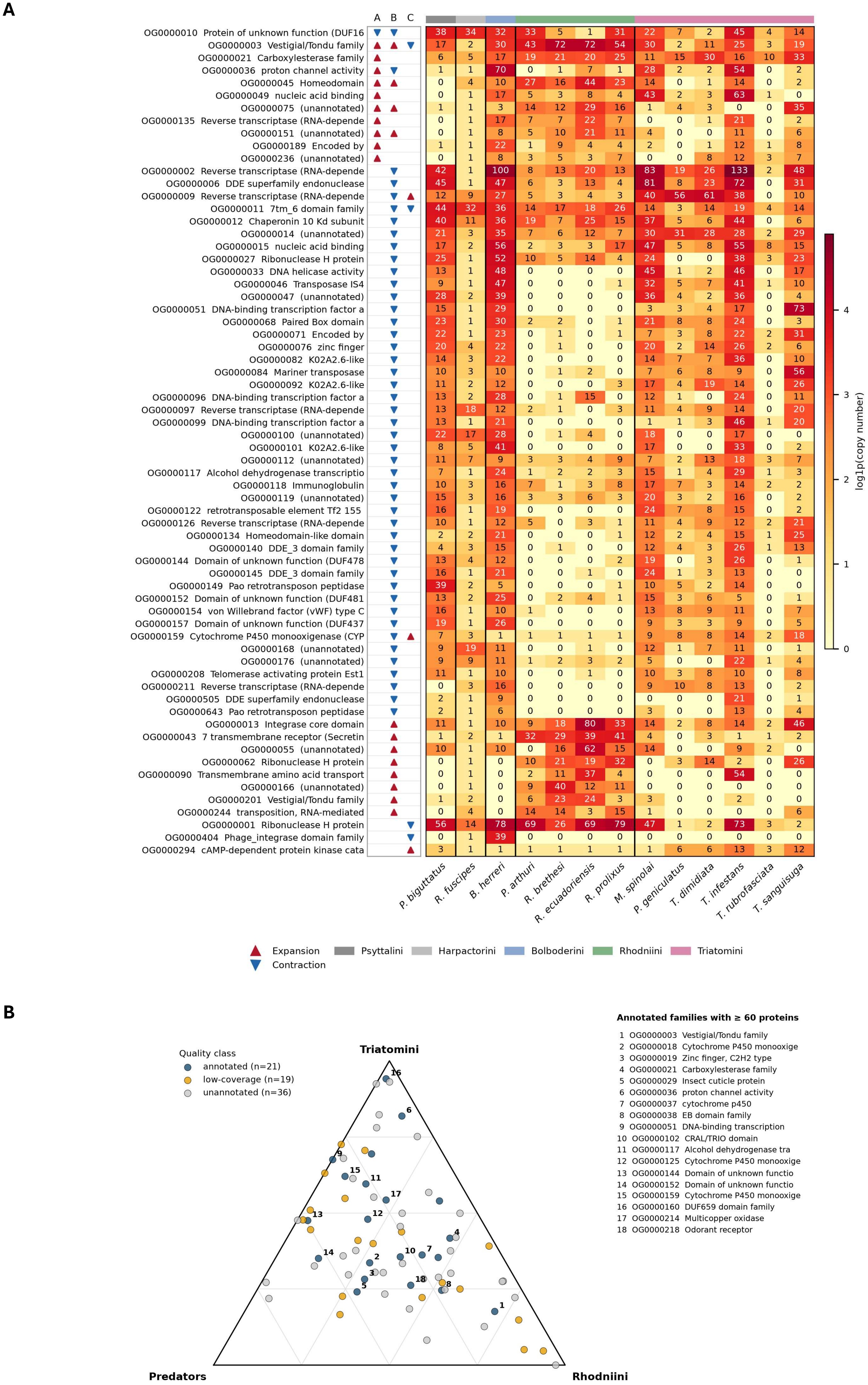


A
A B C
OG0000010 Protein of unknown function (DUF16 ▼ ▼ 38 34 32 33 5 1 31 22 7 2 45 4 14
OG0000003 Vestigial/Tondu family ▲ ▲ ▼ 17 2 30 43 72 72 54 30 2 11 25 3 19
OG0000021 Carboxylesterase family ▲ 6 5 17 19 21 20 25 11 15 30 16 10 33
OG0000036 proton channel activity ▲ ▼ 1 1 70 0 1 7 1 28 2 2 54 0 2
OG0000045 Homeodomain ▲ ▲ 0 4 10 27 16 44 23 14 0 1 14 0 2
OG0000049 nucleic acid binding ▲ 0 1 17 5 3 8 4 43 2 3 63 1 0
OG0000075 (unannotated) ▲ ▲ 1 1 3 14 12 29 16 1 4 3 0 0 35
OG0000135 Reverse transcriptase (RNA-depende ▲ 0 1 17 7 7 22 7 0 0 1 21 0 2
OG0000151 (unannotated) ▲ ▲ 0 1 8 5 10 21 11 4 0 0 11 0 6
OG0000189 Encoded by ▲ 1 1 22 1 9 4 4 2 0 1 12 1 8
OG0000236 (unannotated) ▲ 0 1 8 3 5 3 7 0 0 8 12 3 7
OG0000002 Reverse transcriptase (RNA-depende ▼ 42 1 100 8 13 20 13 83 19 26 133 2 48
OG0000006 DDE superfamily endonuclease ▼ 45 1 47 6 3 13 4 81 8 23 72 0 31
OG0000009 Reverse transcriptase (RNA-depende ▼ ▲ 12 9 27 5 3 4 3 40 56 61 38 0 10
OG0000011 7tm_6 domain family ▼ ▼ 44 32 36 14 17 18 26 14 3 14 19 4 14
OG0000012 Chaperonin 10 Kd subunit ▼ 40 11 36 19 7 25 15 37 5 6 44 0 6
OG0000014 (unannotated) ▼ 21 3 35 7 6 12 7 30 31 28 28 2 29
OG0000015 nucleic acid binding ▼ 17 2 56 2 3 3 17 47 5 8 55 8 15
OG0000027 Ribonuclease H protein ▼ 25 1 52 10 5 14 4 24 0 0 38 3 23
OG0000033 DNA helicase activity ▼ 13 1 48 0 0 0 0 45 1 2 46 0 17
OG0000046 Transposase IS4 ▼ 9 1 47 0 0 0 1 32 5 7 41 1 10
OG0000047 (unannotated) ▼ 28 2 39 0 0 0 0 36 4 2 36 0 4
OG0000051 DNA-binding transcription factor a ▼ 15 1 29 0 0 0 0 3 3 4 17 0 73
OG0000068 Paired Box domain ▼ 23 1 30 2 2 0 1 21 8 8 24 0 3
OG0000071 Encoded by ▼ 22 1 23 0 1 0 1 7 3 8 22 2 31
OG0000076 zinc finger ▼ 20 4 22 0 1 0 0 20 2 14 26 2 6
OG0000082 K02A2.6-like ▼ 14 3 22 0 0 0 0 14 7 7 36 0 10
OG0000084 Mariner transposase ▼ 10 3 10 0 1 2 0 7 6 8 9 0 56
OG0000092 K02A2.6-like ▼ 11 2 12 0 0 0 3 17 4 19 14 0 26
OG0000096 DNA-binding transcription factor a ▼ 13 2 28 0 1 15 0 12 1 0 24 0 11
OG0000097 Reverse transcriptase (RNA-depende ▼ 13 18 12 2 1 0 3 11 4 9 14 0 20
OG0000099 DNA-binding transcription factor a ▼ 13 1 21 0 0 0 0 1 1 3 46 1 20
OG0000100 (unannotated) ▼ 22 17 28 0 1 4 0 18 0 0 17 0 0
OG0000101 K02A2.6-like ▼ 8 5 41 0 0 0 0 17 0 0 33 0 2
OG0000112 (unannotated) ▼ 11 7 9 3 3 4 9 7 2 13 18 3 7
OG0000117 Alcohol dehydrogenase transcriptio ▼ 7 1 24 1 2 2 3 15 1 4 29 1 3
OG0000118 Immunoglobulin ▼ 10 3 16 7 1 3 8 17 7 3 14 2 2
OG0000119 (unannotated) ▼ 15 3 16 3 3 6 3 20 3 2 16 0 2
OG0000122 retrotransposable element Tf2 155 ▼ 16 1 19 0 0 0 0 24 7 8 15 0 2
OG0000126 Reverse transcriptase (RNA-depende ▼ 10 1 12 5 0 3 1 11 4 9 12 2 21
OG0000134 Homeodomain-like domain ▼ 2 2 21 0 0 0 1 12 2 4 15 1 25
OG0000140 DDE_3 domain family ▼ 4 3 15 0 1 0 0 12 4 3 26 1 13
OG0000144 Domain of unknown function (DUF478 ▼ 13 4 12 0 0 0 2 19 0 3 26 0 1
OG0000145 DDE_3 domain family ▼ 16 1 21 0 0 1 0 24 1 3 13 0 0
OG0000149 Pao retrotransposon peptidase ▼ 39 2 5 0 0 0 1 10 5 2 14 0 0
OG0000152 Domain of unknown function (DUF481 ▼ 13 2 25 0 2 4 1 15 3 6 5 0 1
OG0000154 von Willebrand factor (vWF) type C ▼ 16 1 10 1 0 0 0 13 8 9 11 0 7
OG0000157 Domain of unknown function (DUF437 ▼ 19 1 26 0 0 0 0 9 3 3 9 0 5
OG0000159 Cytochrome P450 monooxigenase (CYP ▼ ▲ 7 3 1 1 1 1 1 9 8 8 14 2 18
OG0000168 (unannotated) ▼ 9 19 11 0 0 1 0 12 1 7 11 0 1
OG0000176 (unannotated) ▼ 9 9 11 1 2 3 2 5 0 0 22 1 4
OG0000208 Telomerase activating protein Est1 ▼ 11 1 10 0 0 1 0 10 3 8 10 0 8
OG0000211 Reverse transcriptase (RNA-depende ▼ 0 3 16 0 0 0 0 9 10 8 13 0 2
OG0000505 DDE superfamily endonuclease ▼ 2 1 9 0 0 0 0 0 0 0 21 0 1
OG0000643 Pao retrotransposon peptidase ▼ 2 1 6 0 0 0 0 3 0 0 13 0 4
OG0000013 Integrase core domain ▲ 11 1 10 9 18 80 33 14 2 8 14 2 46
OG0000043 7 transmembrane receptor (Secretin ▲ 1 2 1 32 29 39 41 4 0 3 1 1 2
OG0000055 (unannotated) ▲ 10 1 10 0 16 62 15 14 0 0 9 2 0
OG0000062 Ribonuclease H protein ▲ 0 1 0 10 21 19 32 0 3 14 2 0 26
OG0000090 Transmembrane amino acid transport ▲ 0 1 0 2 11 37 4 0 0 0 54 0 0
OG0000166 (unannotated) ▲ 0 1 0 9 40 12 11 0 0 0 0 0 0
OG0000201 Vestigial/Tondu family ▲ 1 2 0 6 23 24 3 3 0 0 2 0 0
OG0000244 transposition, RNA-mediated ▲ 0 4 0 14 14 3 15 1 0 0 0 0 6
OG0000001 Ribonuclease H protein ▼ 56 14 78 69 26 69 79 47 1 2 73 3 2
OG0000404 Phage_integrase domain family ▼ 0 1 39 0 0 0 0 0 0 0 0 0 0
OG0000294 cAMP-dependent protein kinase cata ▲ 3 1 1 1 1 1 1 1 6 6 13 3 12
P. biguttatus
R. fuscipes
B. herreri
P. arthuri
R. brethesi
R. ecuadoriensis
R. prolixus
M. spinolai
P. geniculatus
T. dimidiata
T. infestans
T. rubrofasciata
T. sanguisuga
4
3
2
1
0
log1p(copy number)
▲ Expansion
▼ Contraction
Psyttalini
Harpactorini
Bolboderini
Rhodniini
Triatomini
B
Quality class
annotated (n=21)
low-coverage (n=19)
unannotated (n=36)
Triatomini
Predators
Rhodniini
16
6
9
15
11
17
13
12
4
14
10
7
2
3
18
5
8
1
Annotated families with ≥ 60 proteins
1 OG0000003 Vestigial/Tondu family
2 OG0000018 Cytochrome P450 monooxige
3 OG0000019 Zinc finger, C2H2 type
4 OG0000021 Carboxylesterase family
5 OG0000029 Insect cuticle protein
6 OG0000036 proton channel activity
7 OG0000037 cytochrome p450
8 OG0000038 EB domain family
9 OG0000051 DNA-binding transcription
10 OG0000102 CRAL/TRIO domain
11 OG0000117 Alcohol dehydrogenase tra
12 OG0000125 Cytochrome P450 monooxige
13 OG0000144 Domain of unknown functio
14 OG0000152 Domain of unknown functio
15 OG0000159 Cytochrome P450 monooxige
16 OG0000160 DUF659 domain family
17 OG0000214 Multicopper oxidase
18 OG0000218 Odorant receptor

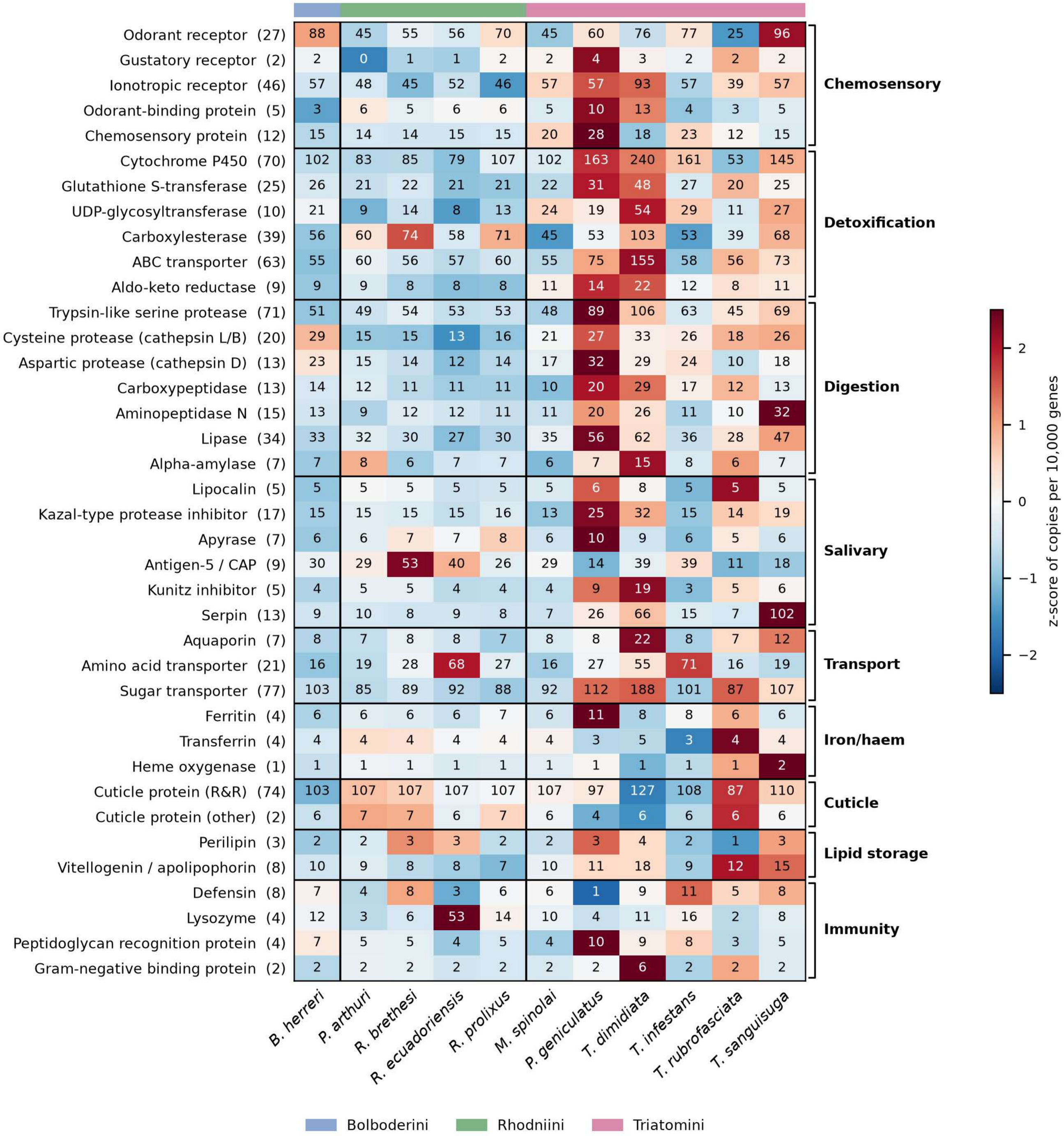

Odorant receptor (27) 88 45 55 56 70 45 60 76 77 25 96
Gustatory receptor (2) 2 0 1 1 2 2 4 3 2 2 2
Ionotropic receptor (46) 57 48 45 52 46 57 57 93 57 39 57
Odorant-binding protein (5) 3 6 5 6 6 5 10 13 4 3 5
Chemosensory protein (12) 15 14 14 15 15 20 28 18 23 12 15
Chemosensory
Cytochrome P450 (70) 102 83 85 79 107 102 163 240 161 53 145
Glutathione S-transferase (25) 26 21 22 21 21 22 31 48 27 20 25
UDP-glycosyltransferase (10) 21 9 14 8 13 24 19 54 29 11 27
Carboxylesterase (39) 56 60 74 58 71 45 53 103 53 39 68
ABC transporter (63) 55 60 56 57 60 55 75 155 58 56 73
Aldo-keto reductase (9) 9 9 8 8 8 11 14 22 12 8 11
Detoxification
Trypsin-like serine protease (71) 51 49 54 53 53 48 89 106 63 45 69
Cysteine protease (cathepsin L/B) (20) 29 15 15 13 16 21 27 33 26 18 26
Aspartic protease (cathepsin D) (13) 23 15 14 12 14 17 32 29 24 10 18
Carboxypeptidase (13) 14 12 11 11 11 10 20 29 17 12 13
Aminopeptidase N (15) 13 9 12 12 11 11 20 26 11 10 32
Lipase (34) 33 32 30 27 30 35 56 62 36 28 47
Alpha-amylase (7) 7 8 6 7 7 6 7 15 8 6 7
Digestion
Lipocalin (5) 5 5 5 5 5 5 6 8 5 5 5
Kazal-type protease inhibitor (17) 15 15 15 15 16 13 25 32 15 14 19
Apyrase (7) 6 6 7 7 8 6 10 9 6 5 6
Antigen-5 / CAP (9) 30 29 53 40 26 29 14 39 39 11 18
Kunitz inhibitor (5) 4 5 5 4 4 4 9 19 3 5 6
Serpin (13) 9 10 8 9 8 7 26 66 15 7 102
Salivary
Aquaporin (7) 8 7 8 8 7 8 8 22 8 7 12
Amino acid transporter (21) 16 19 28 68 27 16 27 55 71 16 19
Sugar transporter (77) 103 85 89 92 88 92 112 188 101 87 107
Transport
Ferritin (4) 6 6 6 6 7 6 11 8 8 6 6
Transferrin (4) 4 4 4 4 4 4 3 5 3 4 4
Heme oxygenase (1) 1 1 1 1 1 1 1 1 1 1 2
Iron/haem
Cuticle protein (R&R) (74) 103 107 107 107 107 107 97 127 108 87 110
Cuticle protein (other) (2) 6 7 7 6 7 6 4 6 6 6 6
Cuticle
Perilipin (3) 2 2 3 3 2 2 3 4 2 1 3
Vitellogenin / apolipophorin (8) 10 9 8 8 7 10 11 18 9 12 15
Lipid storage
Defensin (8) 7 4 8 3 6 6 1 9 11 5 8
Lysozyme (4) 12 3 6 53 14 10 4 11 16 2 8
Peptidoglycan recognition protein (4) 7 5 5 4 5 4 10 9 8 3 5
Gram-negative binding protein (2) 2 2 2 2 2 2 2 6 2 2 2
Immunity
B. herreri
P. arthuri
R. brethesi
R. ecuadoriensis
R. prolixus
M. spinolai
P. geniculatus
T. dimidiata
T. infestans
T. rubrofasciata
T. sanguisuga
Bolboderini
Rhodniini
Triatomini
2
1
0
−1
−2
z-score of copies per 10,000 genes

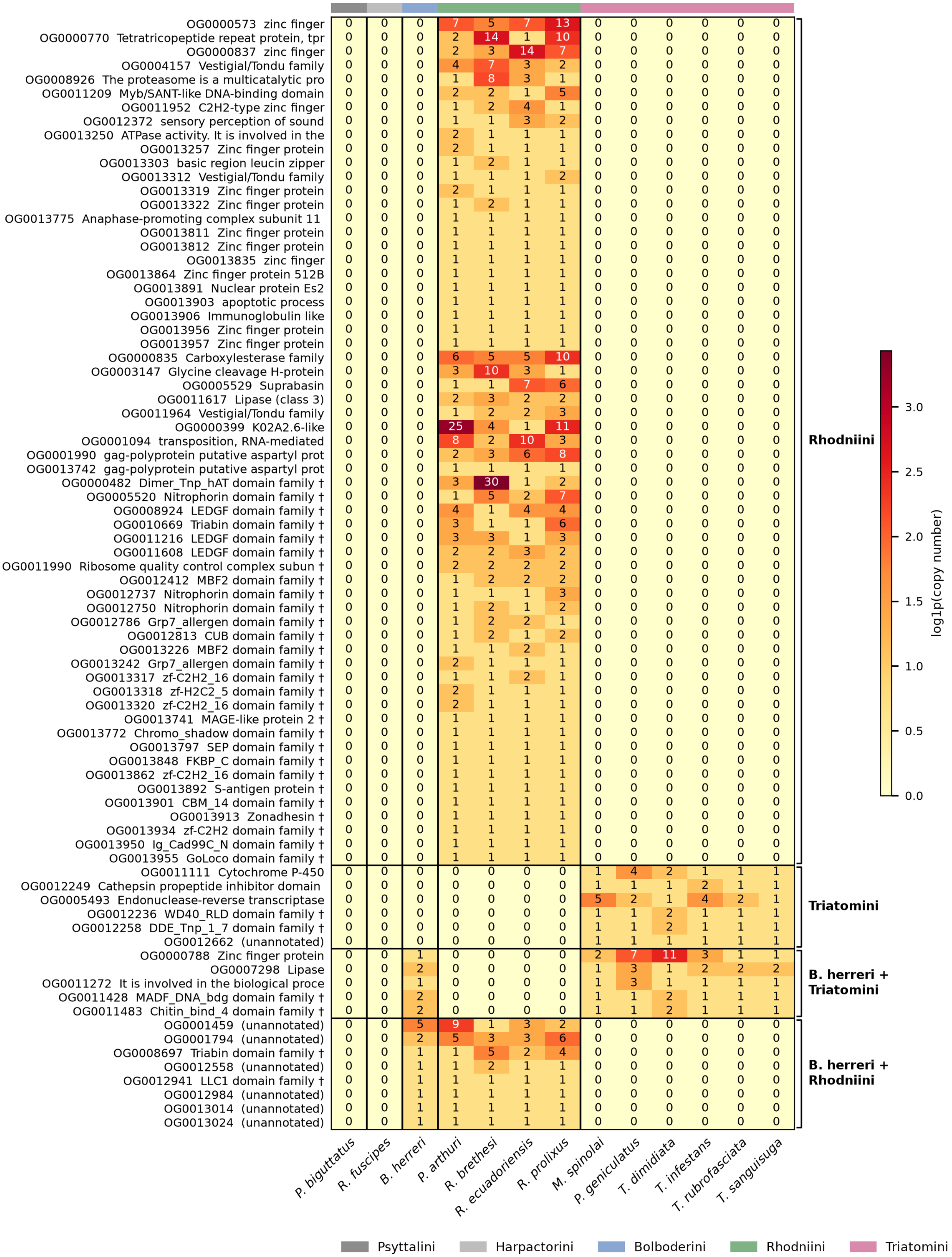


*† identity from the Pfam/Swiss-Prot consensus*

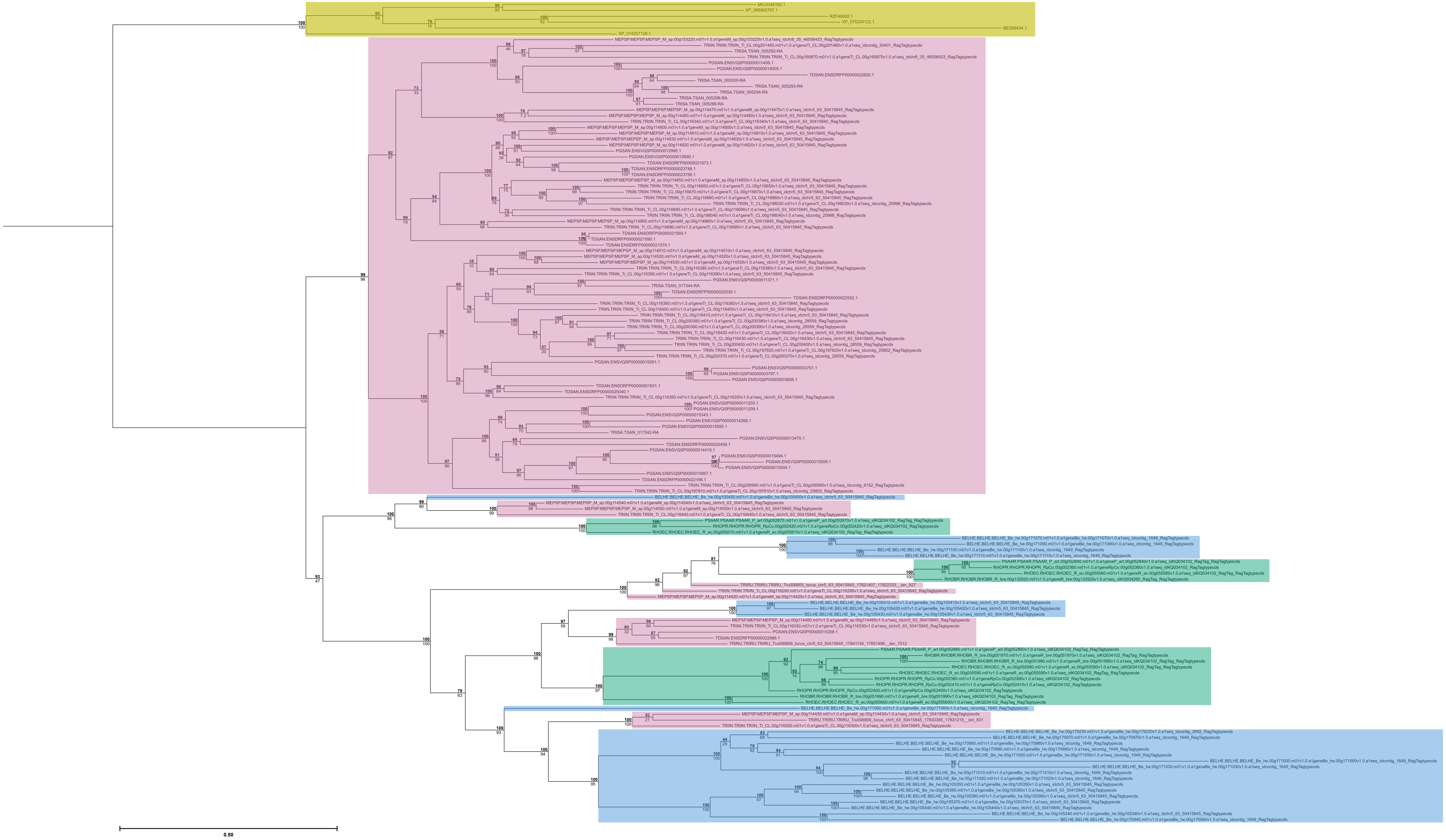


#### OG0000057, unannotated, part of the blood-feeding core

- Non-reduviid hemipteran outgroups
- Triatomini
- Bolboderini
- Rhodniini
- Number above the node in **bold**: Ultrafast Bootstrap support (UFBoost)
- Number below the node: Shimodaira-Hasegawa-like approximate likelihood-ratio test (SH-ALrt/Boot)

### Table_S2_Pred-BF-cores_COMBINED

| orthogroup | functional_group | identity | annotation_method | eggnog_description | pfam_consensus | swissprot_consensus | quality_class | n_proteins | PLABI | RHYFU | BELHE | PSAAR | RHOBR | RHOEC | RHOPR | MEPSP | PGSAN | TDSAN | TRIIN | TRIRU | TRISA |
|---|---|---|---|---|---|---|---|---|---|---|---|---|---|---|---|---|---|---|---|---|---|
| OG0011194 | Digestion (toolkit) | serine-type endopeptidase activity. It is involved in the biological process described with proteolysis | eggNOG-mapper | serine-type endopeptidase activity. It is involved in the biological process described with proteolysis | Trypsin | Venom serine protease | annotated | 10 | 4 | 6 | 0 | 0 | 0 | 0 | 0 | 0 | 0 | 0 | 0 | 0 | 0 |
| OG0012335 | Amino-acid metabolism | GMC oxidoreductase | eggNOG-mapper | GMC oxidoreductase | GMC_oxred_N | Glucose dehydrogenase [FAD, quinone] | annotated | 7 | 6 | 1 | 0 | 0 | 0 | 0 | 0 | 0 | 0 | 0 | 0 | 0 | 0 |
| OG0013734 | Digestion (toolkit) | serine-type endopeptidase activity. It is involved in the biological process described with proteolysis | eggNOG-mapper | serine-type endopeptidase activity. It is involved in the biological process described with proteolysis | Trypsin | Venom serine protease 34 | annotated | 4 | 1 | 3 | 0 | 0 | 0 | 0 | 0 | 0 | 0 | 0 | 0 | 0 | 0 |
| OG0013735 | Ion transport & metabolism | Organic Anion Transporter Polypeptide (OATP) family | eggNOG-mapper | Organic Anion Transporter Polypeptide (OATP) family | OATP | Solute carrier organic anion transporter family member 74D | annotated | 4 | 1 | 3 | 0 | 0 | 0 | 0 | 0 | 0 | 0 | 0 | 0 | 0 | 0 |
| OG0014469 | Digestion (toolkit) | serine-type endopeptidase activity. It is involved in the biological process described with proteolysis | eggNOG-mapper | serine-type endopeptidase activity. It is involved in the biological process described with proteolysis | Trypsin | Venom serine protease 34 | annotated | 3 | 1 | 2 | 0 | 0 | 0 | 0 | 0 | 0 | 0 | 0 | 0 | 0 | 0 |
| OG0014470 | Digestion (toolkit) | serine-type endopeptidase activity. It is involved in the biological process described with proteolysis | eggNOG-mapper | serine-type endopeptidase activity. It is involved in the biological process described with proteolysis | Trypsin | Venom serine protease | annotated | 3 | 2 | 1 | 0 | 0 | 0 | 0 | 0 | 0 | 0 | 0 | 0 | 0 | 0 |
| OG0014481 | Digestion (toolkit) | serine-type endopeptidase activity. It is involved in the biological process described with proteolysis | eggNOG-mapper | serine-type endopeptidase activity. It is involved in the biological process described with proteolysis | Trypsin | Venom serine protease | annotated | 3 | 1 | 2 | 0 | 0 | 0 | 0 | 0 | 0 | 0 | 0 | 0 | 0 | 0 |
| OG0015835 | Amino-acid metabolism | Homocysteine S-methyltransferase | eggNOG-mapper | Homocysteine S-methyltransferase | S-methyl_trans | Betaine-homocysteine S-methyltransferase | annotated | 2 | 1 | 1 | 0 | 0 | 0 | 0 | 0 | 0 | 0 | 0 | 0 | 0 | 0 |
| OG0015836 | Digestion (toolkit) | serine-type endopeptidase activity. It is involved in the biological process described with proteolysis | eggNOG-mapper | serine-type endopeptidase activity. It is involved in the biological process described with proteolysis | Trypsin | Venom serine protease | annotated | 2 | 1 | 1 | 0 | 0 | 0 | 0 | 0 | 0 | 0 | 0 | 0 | 0 | 0 |
| OG0015838 | Digestion (toolkit) | serine-type endopeptidase activity. It is involved in the biological process described with proteolysis | eggNOG-mapper | serine-type endopeptidase activity. It is involved in the biological process described with proteolysis | Trypsin | Venom serine protease | annotated | 2 | 1 | 1 | 0 | 0 | 0 | 0 | 0 | 0 | 0 | 0 | 0 | 0 | 0 |
| OG0015841 | Digestion (toolkit) | Papain family cysteine protease | eggNOG-mapper | Papain family cysteine protease | Peptidase_C1 | Cathepsin B | annotated | 2 | 1 | 1 | 0 | 0 | 0 | 0 | 0 | 0 | 0 | 0 | 0 | 0 | 0 |
| OG0015842 | Detoxification (toolkit) | Cytochrome P450 monooxigenase (CYP) | eggNOG-mapper | Cytochrome P450 monooxigenase (CYP) | p450 | Cytochrome P450 4C1 | annotated | 2 | 1 | 1 | 0 | 0 | 0 | 0 | 0 | 0 | 0 | 0 | 0 | 0 | 0 |
| OG0015863 | Transcription | sequence-specific DNA binding. It is involved in the biological process described with regulation of transcription, DNA-templated | eggNOG-mapper | sequence-specific DNA binding. It is involved in the biological process described with regulation of transcription, DNA-templated | SAM_PNT | SAM pointed domain-containing Ets transcription factor | annotated | 2 | 1 | 1 | 0 | 0 | 0 | 0 | 0 | 0 | 0 | 0 | 0 | 0 | 0 |
| OG0015878 | Cuticle (toolkit) | Insect cuticle protein | eggNOG-mapper | Insect cuticle protein | Chitin_bind_4 | Cuticle protein 19 | annotated | 2 | 1 | 1 | 0 | 0 | 0 | 0 | 0 | 0 | 0 | 0 | 0 | 0 | 0 |
| OG0015884 | Digestion (toolkit) | serine-type endopeptidase activity. It is involved in the biological process described with proteolysis | eggNOG-mapper | serine-type endopeptidase activity. It is involved in the biological process described with proteolysis | Trypsin | Venom serine protease | annotated | 2 | 1 | 1 | 0 | 0 | 0 | 0 | 0 | 0 | 0 | 0 | 0 | 0 | 0 |
| OG0015900 | Digestion (toolkit) | Carboxylic ester hydrolase activity | eggNOG-mapper | Carboxylic ester hydrolase activity | Lipase | Lipase member I | annotated | 2 | 1 | 1 | 0 | 0 | 0 | 0 | 0 | 0 | 0 | 0 | 0 | 0 | 0 |
| OG0015910 | Digestion (toolkit) | Eukaryotic aspartyl protease | eggNOG-mapper | Eukaryotic aspartyl protease | Asp | Lysosomal aspartic protease | annotated | 2 | 1 | 1 | 0 | 0 | 0 | 0 | 0 | 0 | 0 | 0 | 0 | 0 | 0 |
| OG0015913 | Detoxification (toolkit) | Glutathione S-transferase, N-terminal domain | eggNOG-mapper | Glutathione S-transferase, N-terminal domain | GST_C_3 | Glutathione S-transferase | annotated | 2 | 1 | 1 | 0 | 0 | 0 | 0 | 0 | 0 | 0 | 0 | 0 | 0 | 0 |
| OG0015915 | Lipid metabolism | Elongation of very long chain fatty acids protein | eggNOG-mapper | Elongation of very long chain fatty acids protein | ELO | Very long chain fatty acid elongase AAEL008004 | annotated | 2 | 1 | 1 | 0 | 0 | 0 | 0 | 0 | 0 | 0 | 0 | 0 | 0 | 0 |
| OG0015916 | Secondary metabolites | Enoyl-(Acyl carrier protein) reductase | eggNOG-mapper | Enoyl-(Acyl carrier protein) reductase | adh_short | Dehydrogenase/reductase SDR family member 11 | annotated | 2 | 1 | 1 | 0 | 0 | 0 | 0 | 0 | 0 | 0 | 0 | 0 | 0 | 0 |
| OG0015925 | Trafficking & secretion | Zinc ion binding. It is involved in the biological process described with | eggNOG-mapper | Zinc ion binding. It is involved in the biological process described with | zf-Sec23_Sec24 | Protein transport protein Sec23A | annotated | 2 | 1 | 1 | 0 | 0 | 0 | 0 | 0 | 0 | 0 | 0 | 0 | 0 | 0 |
| OG0015928 | Carbohydrate metabolism | Trehalase | eggNOG-mapper | Trehalase | Trehalase | Trehalase | annotated | 2 | 1 | 1 | 0 | 0 | 0 | 0 | 0 | 0 | 0 | 0 | 0 | 0 | 0 |
| OG0015930 | Amino-acid metabolism | GMC oxidoreductase | eggNOG-mapper | GMC oxidoreductase | GMC_oxred_N | Glucose dehydrogenase [FAD, quinone] | annotated | 2 | 1 | 1 | 0 | 0 | 0 | 0 | 0 | 0 | 0 | 0 | 0 | 0 | 0 |
| OG0015934 | Signal transduction | Serine/Threonine protein kinases, catalytic domain | eggNOG-mapper | Serine/Threonine protein kinases, catalytic domain | Pkinase | Aurora kinase B | annotated | 2 | 1 | 1 | 0 | 0 | 0 | 0 | 0 | 0 | 0 | 0 | 0 | 0 | 0 |
| OG0015935 | Digestion (toolkit) | serine-type endopeptidase activity. It is involved in the biological process described with proteolysis | eggNOG-mapper | serine-type endopeptidase activity. It is involved in the biological process described with proteolysis | Trypsin | Venom serine protease 34 | annotated | 2 | 1 | 1 | 0 | 0 | 0 | 0 | 0 | 0 | 0 | 0 | 0 | 0 | 0 |
| OG0012329 | Digestion (toolkit) | serine-type endopeptidase activity. It is involved in the biological process described with proteolysis | eggNOG-mapper | serine-type endopeptidase activity. It is involved in the biological process described with proteolysis | Trypsin | Venom serine protease 34 | low-coverage | 7 | 1 | 6 | 0 | 0 | 0 | 0 | 0 | 0 | 0 | 0 | 0 | 0 | 0 |
| OG0012725 | Digestion (toolkit) | serine-type endopeptidase activity. It is involved in the biological process described with proteolysis | eggNOG-mapper | serine-type endopeptidase activity. It is involved in the biological process described with proteolysis | Trypsin | Venom serine protease | low-coverage | 6 | 1 | 5 | 0 | 0 | 0 | 0 | 0 | 0 | 0 | 0 | 0 | 0 | 0 |
| OG0011938 | Unknown function (COG S) | Conserved hypothetical protein | eggNOG-mapper | Conserved hypothetical protein | | | TE-like | 8 | 7 | 1 | 0 | 0 | 0 | 0 | 0 | 0 | 0 | 0 | 0 | 0 | 0 |
| OG0013723 | Unknown function (COG S) | Domain of unknown function (DUF4371) | eggNOG-mapper | Domain of unknown function (DUF4371) | | | TE-like | 4 | 1 | 3 | 0 | 0 | 0 | 0 | 0 | 0 | 0 | 0 | 0 | 0 | 0 |
| OG0012321 | Unannotated | | none | | | | unannotated | 7 | 2 | 5 | 0 | 0 | 0 | 0 | 0 | 0 | 0 | 0 | 0 | 0 | 0 |
| OG0012322 | Chemosensory (toolkit) | 7tm_6 domain family | Pfam (GA) | | 7tm_6 | | unannotated | 7 | 1 | 6 | 0 | 0 | 0 | 0 | 0 | 0 | 0 | 0 | 0 | 0 | 0 |
| OG0012714 | Other (secondary annotation) | DUF1759 domain family | Pfam (GA) | | DUF1759 | | unannotated | 6 | 4 | 2 | 0 | 0 | 0 | 0 | 0 | 0 | 0 | 0 | 0 | 0 | 0 |
| OG0013141 | Other (secondary annotation) | Exo_endo_phos_2 domain family | Pfam (GA) | | Exo_endo_phos_2 | | unannotated | 5 | 4 | 1 | 0 | 0 | 0 | 0 | 0 | 0 | 0 | 0 | 0 | 0 | 0 |
| OG0013142 | Digestion (toolkit) | Trypsin domain family | Pfam (GA) | | Trypsin | Venom serine protease | unannotated | 5 | 1 | 4 | 0 | 0 | 0 | 0 | 0 | 0 | 0 | 0 | 0 | 0 | 0 |
| OG0013151 | Other (secondary annotation) | EcKL domain family | Pfam (GA) | | EcKL | | unannotated | 5 | 4 | 1 | 0 | 0 | 0 | 0 | 0 | 0 | 0 | 0 | 0 | 0 | 0 |
| OG0013718 | Digestion (toolkit) | Trypsin domain family | Pfam (GA) | | Trypsin | Venom serine protease | unannotated | 4 | 1 | 3 | 0 | 0 | 0 | 0 | 0 | 0 | 0 | 0 | 0 | 0 | 0 |
| OG0014483 | Chemosensory (toolkit) | 7tm_7 domain family | Pfam (GA) | | 7tm_7 | | unannotated | 3 | 2 | 1 | 0 | 0 | 0 | 0 | 0 | 0 | 0 | 0 | 0 | 0 | 0 |
| OG0014485 | Immunity (toolkit) | Mab-21 domain family | Pfam (GA) | | Mab-21 | Cyclic GMP-AMP synthase-like receptor | unannotated | 3 | 1 | 2 | 0 | 0 | 0 | 0 | 0 | 0 | 0 | 0 | 0 | 0 | 0 |
| OG0015831 | Unannotated | | none | | | | unannotated | 2 | 1 | 1 | 0 | 0 | 0 | 0 | 0 | 0 | 0 | 0 | 0 | 0 | 0 |
| OG0015832 | Unannotated | | none | | | | unannotated | 2 | 1 | 1 | 0 | 0 | 0 | 0 | 0 | 0 | 0 | 0 | 0 | 0 | 0 |
| OG0015848 | Transport (toolkit) | MFS_1 domain family | Pfam (GA) | | MFS_1 | Probable peptidoglycan muropeptide transporter SLC46 | unannotated | 2 | 1 | 1 | 0 | 0 | 0 | 0 | 0 | 0 | 0 | 0 | 0 | 0 | 0 |
| OG0015868 | Translation | Ribosomal_S27e domain family | Pfam (GA) | | Ribosomal_S27e | Small ribosomal subunit protein eS27 | unannotated | 2 | 1 | 1 | 0 | 0 | 0 | 0 | 0 | 0 | 0 | 0 | 0 | 0 | 0 |
| OG0015873 | Chemosensory (toolkit) | Lig_chan domain family | Pfam (GA) | | Lig_chan | | unannotated | 2 | 1 | 1 | 0 | 0 | 0 | 0 | 0 | 0 | 0 | 0 | 0 | 0 | 0 |
| OG0015877 | Unannotated | | none | | | | unannotated | 2 | 1 | 1 | 0 | 0 | 0 | 0 | 0 | 0 | 0 | 0 | 0 | 0 | 0 |
| OG0015903 | Other (secondary annotation) | An_peroxidase domain family | Pfam (GA) | | An_peroxidase | Prostaglandin G/H synthase 2 | unannotated | 2 | 1 | 1 | 0 | 0 | 0 | 0 | 0 | 0 | 0 | 0 | 0 | 0 | 0 |
| OG0015920 | Digestion (toolkit) | Asp domain family | Pfam (GA) | | Asp | Pepsin A | unannotated | 2 | 1 | 1 | 0 | 0 | 0 | 0 | 0 | 0 | 0 | 0 | 0 | 0 | 0 |
| OG0015926 | Chemosensory (toolkit) | 7tm_7 domain family | Pfam (GA) | | 7tm_7 | | unannotated | 2 | 1 | 1 | 0 | 0 | 0 | 0 | 0 | 0 | 0 | 0 | 0 | 0 | 0 |
| OG0015940 | Chemosensory (toolkit) | 7tm_7 domain family | Pfam (GA) | | 7tm_7 | | unannotated | 2 | 1 | 1 | 0 | 0 | 0 | 0 | 0 | 0 | 0 | 0 | 0 | 0 | 0 |
| OG0000319 | Unknown function (COG S) | Zinc finger protein | eggNOG-mapper | Zinc finger protein | | | annotated | 47 | 0 | 0 | 3 | 2 | 2 | 2 | 2 | 8 | 7 | 14 | 3 | 2 | 2 |
| OG0000617 | Unknown function (COG S) | Transmembrane protein 138 | eggNOG-mapper | Transmembrane protein 138 | | | annotated | 30 | 0 | 0 | 1 | 8 | 5 | 4 | 4 | 1 | 1 | 2 | 1 | 1 | 2 |
| OG0001011 | Transcription | Lens epithelium-derived growth factor (LEDGF) | eggNOG-mapper | Lens epithelium-derived growth factor (LEDGF) | LEDGF | Hepatoma-derived growth factor | annotated | 23 | 0 | 0 | 2 | 2 | 1 | 2 | 2 | 1 | 3 | 4 | 2 | 1 | 3 |
| OG0001233 | Carbohydrate metabolism | Metal ion binding | eggNOG-mapper | Metal ion binding | Endonuclease_NS | Salivary endonuclease | annotated | 22 | 0 | 0 | 1 | 2 | 2 | 1 | 1 | 1 | 5 | 6 | 1 | 1 | 1 |
| OG0001326 | Unknown function (COG S) | smoothened signaling pathway | eggNOG-mapper | smoothened signaling pathway | IQUB | IQ motif and ubiquitin-like domain-containing protein | annotated | 21 | 0 | 0 | 2 | 2 | 1 | 2 | 2 | 2 | 3 | 1 | 3 | 1 | 2 |
| OG0001425 | Ion transport & metabolism | Ion transport protein | eggNOG-mapper | Ion transport protein | Ion_trans | Voltage-gated inwardly rectifying potassium channel KCNH7 | annotated | 21 | 0 | 0 | 1 | 2 | 2 | 1 | 1 | 1 | 2 | 5 | 1 | 2 | 3 |
| OG0001704 | Unknown function (COG S) | IRSp53/MIM homology domain | eggNOG-mapper | IRSp53/MIM homology domain | IMD | Protein MTSS 1 | annotated | 19 | 0 | 0 | 1 | 1 | 2 | 2 | 2 | 1 | 1 | 5 | 1 | 1 | 2 |
| OG0001725 | Transcription | DNA binding. It is involved in the biological process described with regulation of transcription, DNA-templated | eggNOG-mapper | DNA binding. It is involved in the biological process described with regulation of transcription, DNA-templated | Meis_PKNOX_N | Homeobox protein homothorax | annotated | 19 | 0 | 0 | 1 | 2 | 2 | 2 | 1 | 1 | 2 | 5 | 1 | 1 | 1 |
| OG0001749 | Ion transport & metabolism | P5-type ATPase cation transporter | eggNOG-mapper | P5-type ATPase cation transporter | E1-E2_ATPase | Polyamine-transporting ATPase 13A3 | annotated | 19 | 0 | 0 | 1 | 2 | 2 | 2 | 2 | 1 | 2 | 4 | 1 | 1 | 1 |
| OG0001959 | Unknown function (COG S) | Ankyrin repeats (many copies) | eggNOG-mapper | Ankyrin repeats (many copies) | Ank_2 | Serine/threonine-protein phosphatase 6 regulatory ankyrin repeat subunit A | annotated | 19 | 0 | 0 | 1 | 2 | 1 | 1 | 1 | 1 | 1 | 8 | 1 | 1 | 1 |
| OG0002251 | Unknown function (COG S) | Sulfotransferase family | eggNOG-mapper | Sulfotransferase family | Sulfotransfer_1 | Luciferin sulfotransferase | annotated | 18 | 0 | 0 | 1 | 1 | 1 | 1 | 1 | 2 | 1 | 3 | 2 | 2 | 3 |
| OG0002262 | Lipid metabolism | AMP-binding enzyme C-terminal domain | eggNOG-mapper | AMP-binding enzyme C-terminal domain | AMP-binding | Luciferin 4-monooxygenase | annotated | 18 | 0 | 0 | 1 | 1 | 2 | 1 | 1 | 3 | 1 | 4 | 1 | 1 | 2 |
| OG0002788 | Unknown function (COG S) | Methyltransferase domain | eggNOG-mapper | Methyltransferase domain | Methyltransf_31 | Juvenile hormone acid O-methyltransferase | annotated | 17 | 0 | 0 | 2 | 1 | 3 | 2 | 1 | 1 | 3 | 1 | 1 | 1 | 1 |
| OG0003065 | Unknown function (COG S) | coreceptor-mediated virion attachment to host cell | eggNOG-mapper | coreceptor-mediated virion attachment to host cell | C2-set_2 | Fasciclin-3 | annotated | 17 | 0 | 0 | 1 | 1 | 1 | 1 | 1 | 1 | 2 | 5 | 1 | 1 | 2 |
| OG0003335 | Signal transduction | Guanylate kinase homologues. | eggNOG-mapper | Guanylate kinase homologues. | Guanylate_kin | Peripheral plasma membrane protein CASK | annotated | 16 | 0 | 0 | 1 | 1 | 1 | 1 | 1 | 1 | 2 | 5 | 1 | 1 | 1 |
| OG0003471 | Lipid metabolism | LNS2 | eggNOG-mapper | LNS2 | IP_trans | Protein retinal degeneration B | annotated | 16 | 0 | 0 | 2 | 1 | 1 | 1 | 1 | 1 | 1 | 4 | 1 | 1 | 2 |
| OG0004266 | Trafficking & secretion | Clathrin is the major protein of the polyhedral coat of coated pits and vesicles | eggNOG-mapper | Clathrin is the major protein of the polyhedral coat of coated pits and vesicles | Clathrin | Clathrin heavy chain 1 | annotated | 15 | 0 | 0 | 1 | 2 | 1 | 1 | 2 | 1 | 1 | 3 | 1 | 1 | 1 |
| OG0004536 | Cytoskeleton | Pleckstrin homology domain | eggNOG-mapper | Pleckstrin homology domain | CH | Spectrin beta chain | annotated | 15 | 0 | 0 | 1 | 1 | 1 | 1 | 1 | 1 | 4 | 2 | 1 | 1 | 1 |
| OG0005069 | Protein turnover & chaperones | Gamma interferon inducible lysosomal thiol reductase (GILT) | eggNOG-mapper | Gamma interferon inducible lysosomal thiol reductase (GILT) | GILT | Gamma-interferon-inducible lysosomal thiol reductase-like protein | annotated | 15 | 0 | 0 | 1 | 1 | 1 | 1 | 1 | 1 | 2 | 3 | 1 | 2 | 1 |
| OG0005141 | Extracellular structures | Kazal-type serine protease inhibitor domain | eggNOG-mapper | Kazal-type serine protease inhibitor domain | Laminin_G_1 | Agrin | annotated | 15 | 0 | 0 | 1 | 1 | 1 | 1 | 1 | 1 | 1 | 5 | 1 | 1 | 1 |
| OG0005323 | Trafficking & secretion | Vacuolar sorting-associated protein 13, N-terminal | eggNOG-mapper | Vacuolar sorting-associated protein 13, N-terminal | VPS13_N | Intermembrane lipid transfer protein VPS13B | annotated | 15 | 0 | 0 | 1 | 1 | 1 | 1 | 1 | 1 | 2 | 2 | 1 | 2 | 2 |
| OG0005578 | Transcription | sequence-specific DNA binding. It is involved in the biological process described with regulation of transcription, DNA-templated | eggNOG-mapper | sequence-specific DNA binding. It is involved in the biological process described with regulation of transcription, DNA-templated | Ets | Protein c-ets-1-B (Fragment) | annotated | 14 | 0 | 0 | 1 | 1 | 1 | 1 | 1 | 1 | 2 | 3 | 1 | 1 | 1 |
| OG0005633 | Signal transduction | C-type lectin (CTL) or carbohydrate-recognition domain (CRD) | eggNOG-mapper | C-type lectin (CTL) or carbohydrate-recognition domain (CRD) | Ig_3 | Contactin | annotated | 14 | 0 | 0 | 1 | 1 | 1 | 1 | 1 | 1 | 2 | 3 | 1 | 1 | 1 |
| OG0005905 | Ion transport & metabolism | Ion transport protein | eggNOG-mapper | Ion transport protein | Ion_trans | Potassium voltage-gated channel protein Shaw | annotated | 14 | 0 | 0 | 2 | 1 | 1 | 1 | 1 | 1 | 1 | 3 | 1 | 1 | 1 |
| OG0006165 | Translation | 3' exoribonuclease family, domain 2 | eggNOG-mapper | 3' exoribonuclease family, domain 2 | RNase_PH | Exosome complex component RRP45 | annotated | 14 | 0 | 0 | 1 | 1 | 1 | 1 | 1 | 1 | 2 | 3 | 1 | 1 | 1 |
| OG0006303 | Transcription | Alcohol dehydrogenase transcription factor Myb/SANT-like | eggNOG-mapper | Alcohol dehydrogenase transcription factor Myb/SANT-like | MADF_DNA_bdg | | annotated | 14 | 0 | 0 | 1 | 1 | 1 | 1 | 1 | 1 | 1 | 4 | 1 | 1 | 1 |
| OG0006307 | Membrane & cell envelope | Chitin synthase | eggNOG-mapper | Chitin synthase | ChitinSynthase_IV_N | Chitin synthase chs-2 | annotated | 14 | 0 | 0 | 1 | 1 | 1 | 1 | 1 | 1 | 2 | 3 | 1 | 1 | 1 |
| OG0006368 | Unknown function (COG S) | BTB/POZ domain | eggNOG-mapper | BTB/POZ domain | BTB | Zinc finger protein chinmo | annotated | 14 | 0 | 0 | 1 | 1 | 1 | 1 | 2 | 1 | 1 | 3 | 1 | 1 | 1 |
| OG0006560 | Cell cycle | Caspase domain | eggNOG-mapper | Caspase domain | Peptidase_C14 | | annotated | 14 | 0 | 0 | 2 | 1 | 1 | 1 | 1 | 1 | 1 | 3 | 1 | 1 | 1 |
| OG0006846 | Ion transport & metabolism | Sodium:neurotransmitter symporter family | eggNOG-mapper | Sodium:neurotransmitter symporter family | SNF | Sodium-dependent nutrient amino acid transporter 1 | annotated | 14 | 0 | 0 | 1 | 1 | 1 | 1 | 1 | 1 | 2 | 3 | 1 | 1 | 1 |
| OG0006871 | Signal transduction | Domain always found upstream of DENN domain, found in a variety of signalling proteins | eggNOG-mapper | Domain always found upstream of DENN domain, found in a variety of signalling proteins | DENN | DENN domain-containing protein 2B | annotated | 14 | 0 | 0 | 1 | 1 | 1 | 1 | 1 | 1 | 2 | 3 | 1 | 1 | 1 |
| OG0007872 | Protein turnover & chaperones | positive regulation of invadopodium disassembly | eggNOG-mapper | positive regulation of invadopodium disassembly | | Protein neuron navigator | annotated | 13 | 0 | 0 | 1 | 1 | 1 | 1 | 1 | 1 | 1 | 3 | 1 | 1 | 1 |
| OG0007945 | Unknown function (COG S) | It is involved in the biological process described with signal transduction | eggNOG-mapper | It is involved in the biological process described with signal transduction | BRO1 | Rhophilin-2 | annotated | 13 | 0 | 0 | 1 | 1 | 1 | 1 | 1 | 1 | 1 | 3 | 1 | 1 | 1 |
| OG0007988 | Protein turnover & chaperones | Dipeptidyl peptidase IV (DPP IV) N-terminal region | eggNOG-mapper | Dipeptidyl peptidase IV (DPP IV) N-terminal region | DPPIV_N | Venom dipeptidyl peptidase 4 | annotated | 13 | 0 | 0 | 1 | 1 | 1 | 1 | 1 | 1 | 3 | 1 | 1 | 1 | 1 |
| OG0008060 | Protein turnover & chaperones | Reeler domain | eggNOG-mapper | Reeler domain | Reeler | Putative defense protein Hdd11-like | annotated | 13 | 0 | 0 | 1 | 1 | 1 | 1 | 1 | 1 | 3 | 1 | 1 | 1 | 1 |
| OG0008103 | Protein turnover & chaperones | DnaJ molecular chaperone homology domain | eggNOG-mapper | DnaJ molecular chaperone homology domain | DnaJ | DnaJ homolog subfamily C member 30, mitochondrial | annotated | 13 | 0 | 0 | 2 | 1 | 1 | 1 | 1 | 1 | 1 | 2 | 1 | 1 | 1 |
| OG0008116 | Unknown function (COG S) | It is involved in the biological process described with autophagy | eggNOG-mapper | It is involved in the biological process described with autophagy | Epg5_M_TPR | Ectopic P granules protein 5 homolog | annotated | 13 | 0 | 0 | 1 | 1 | 1 | 1 | 1 | 1 | 1 | 2 | 1 | 2 | 1 |
| OG0008254 | Signal transduction | Coagulation Factor Xa inhibitory site | eggNOG-mapper | Coagulation Factor Xa inhibitory site | FXa_inhibition | Low-density lipoprotein receptor-related protein 6 | annotated | 13 | 0 | 0 | 1 | 2 | 1 | 1 | 1 | 1 | 1 | 2 | 1 | 1 | 1 |
| OG0008351 | Unknown function (COG S) | sperm capacitation | eggNOG-mapper | sperm capacitation | Ropporin_N | Ropporin-1-like protein | annotated | 13 | 0 | 0 | 1 | 1 | 1 | 1 | 1 | 1 | 3 | 1 | 1 | 1 | 1 |

| | | | | | | | | | | | | | | | | | | | | | |
|---|---|---|---|---|---|---|---|---|---|---|---|---|---|---|---|---|---|---|---|---|---|
| OG0008410 | Signal transduction | Metal dependent phosphohydrolases with conserved 'HD' motif. | eggNOG-mapper | Metal dependent phosphohydrolases with conserved 'HD' motif. | PDEase_I | High affinity cGMP-specific 3',5'-cyclic phosphodiesterase 9A | annotated | 13 | 0 | 0 | 1 | 1 | 1 | 1 | 1 | 1 | 1 | 3 | 1 | 1 | 1 |
| OG0008547 | Unknown function (COG S) | Cell morphogenesis C-terminal | eggNOG-mapper | Cell morphogenesis C-terminal | MOR2-PAG1_C | Protein furry | annotated | 13 | 0 | 0 | 1 | 1 | 1 | 1 | 1 | 1 | 1 | 3 | 1 | 1 | 1 |
| OG0008576 | Protein turnover & chaperones | PPIC-type PPIASE domain | eggNOG-mapper | PPIC-type PPIASE domain | Rotamase | Peptidyl-prolyl cis-trans isomerase NIMA-interacting 1 | annotated | 13 | 0 | 0 | 1 | 1 | 1 | 1 | 1 | 1 | 2 | 2 | 1 | 1 | 1 |
| OG0008725 | Unknown function (COG S) | Transmembrane protein 43 | eggNOG-mapper | Transmembrane protein 43 | TMEM43 | Transmembrane protein 43 homolog | annotated | 13 | 0 | 0 | 1 | 1 | 2 | 1 | 1 | 1 | 1 | 2 | 1 | 1 | 1 |
| OG0008779 | Cytoskeleton | WD40 repeats | eggNOG-mapper | WD40 repeats | | Dynein intermediate chain 2, ciliary | annotated | 13 | 0 | 0 | 1 | 1 | 1 | 1 | 1 | 1 | 2 | 1 | 1 | 1 | 2 |
| OG0009049 | Transcription | SGT1 protein | eggNOG-mapper | SGT1 protein | SGT1 | Protein ecdysoneless | annotated | 12 | 0 | 0 | 1 | 1 | 2 | 1 | 1 | 1 | 1 | 1 | 1 | 1 | 1 |
| OG0009187 | Protein turnover & chaperones | Thioredoxin-like domain | eggNOG-mapper | Thioredoxin-like domain | Thioredoxin | Protein disulfide-isomerase A5 | annotated | 12 | 0 | 0 | 1 | 1 | 1 | 1 | 1 | 1 | 2 | 1 | 1 | 1 | 1 |
| OG0009406 | Ion transport & metabolism | Sodium:neurotransmitter symporter family | eggNOG-mapper | Sodium:neurotransmitter symporter family | SNF | Sodium-dependent neutral amino acid transporter SLC6A17 | annotated | 12 | 0 | 0 | 1 | 1 | 1 | 1 | 1 | 1 | 1 | 2 | 1 | 1 | 1 |
| OG0009573 | Cytoskeleton | Microtubule binding | eggNOG-mapper | Microtubule binding | Kinesin | Kinesin-like protein KIF19 | annotated | 12 | 0 | 0 | 1 | 1 | 1 | 1 | 1 | 1 | 2 | 1 | 1 | 1 | 1 |
| OG0009607 | Transcription | activity. It is involved in the biological process described with regulation of transcription | eggNOG-mapper | activity. It is involved in the biological process described with regulation of transcription | KAT3 | Histone acetyltransferase p300 | annotated | 12 | 0 | 0 | 1 | 1 | 1 | 1 | 1 | 1 | 1 | 2 | 1 | 1 | 1 |
| OG0010067 | Digestion (toolkit) | Cathepsin propeptide inhibitor domain (I29) | eggNOG-mapper | Cathepsin propeptide inhibitor domain (I29) | Peptidase_C1 | Cathepsin L-like peptidase | annotated | 11 | 0 | 0 | 1 | 1 | 1 | 1 | 1 | 1 | 1 | 1 | 1 | 1 | 1 |
| OG0010112 | Signal transduction | Calcium-binding EGF-like domain | eggNOG-mapper | Calcium-binding EGF-like domain | EGF | Delta and Notch-like epidermal growth factor-related receptor | annotated | 11 | 0 | 0 | 1 | 1 | 1 | 1 | 1 | 1 | 1 | 1 | 1 | 1 | 1 |
| OG0010161 | Transport (toolkit) | Sugar (and other) transporter | eggNOG-mapper | Sugar (and other) transporter | Sugar_tr | Facilitated trehalose transporter Tret1 | annotated | 11 | 0 | 0 | 1 | 1 | 1 | 1 | 1 | 1 | 1 | 1 | 1 | 1 | 1 |
| OG0010244 | Unknown function (COG S) | Chitin-binding domain type 2 | eggNOG-mapper | Chitin-binding domain type 2 | CBM_14 | Protein obstructor-E | annotated | 11 | 0 | 0 | 1 | 1 | 1 | 1 | 1 | 1 | 1 | 1 | 1 | 1 | 1 |
| OG0010298 | Protein turnover & chaperones | FERM C-terminal PH-like domain | eggNOG-mapper | FERM C-terminal PH-like domain | zf-C3HC4_3 | E3 ubiquitin-protein ligase MYLIP | annotated | 11 | 0 | 0 | 1 | 1 | 1 | 1 | 1 | 1 | 1 | 1 | 1 | 1 | 1 |
| OG0010315 | Lipid metabolism | Acyltransferase C-terminus | eggNOG-mapper | Acyltransferase C-terminus | Acyltransf_C | Acyl-CoA:lysophosphatidylglycerol acyltransferase 1 | annotated | 11 | 0 | 0 | 1 | 1 | 1 | 1 | 1 | 1 | 1 | 1 | 1 | 1 | 1 |
| OG0010413 | Cytoskeleton | TOG | eggNOG-mapper | TOG | XMAP215_CLASP_TOG | Protein mini spindles | annotated | 11 | 0 | 0 | 1 | 1 | 1 | 1 | 1 | 1 | 1 | 1 | 1 | 1 | 1 |
| OG0010469 | Cell cycle | POLO box duplicated region | eggNOG-mapper | POLO box duplicated region | Pkinase | Serine/threonine-protein kinase polo | annotated | 11 | 0 | 0 | 1 | 1 | 1 | 1 | 1 | 1 | 1 | 1 | 1 | 1 | 1 |
| OG0000057 | Digestion (toolkit) | Trypsin domain family | Pfam (GA) | | Trypsin | | unannotated | 136 | 0 | 0 | 25 | 3 | 4 | 5 | 5 | 17 | 21 | 16 | 29 | 3 | 8 |
| OG0000253 | Unannotated | | none | | | | unannotated | 55 | 0 | 0 | 3 | 9 | 9 | 8 | 9 | 1 | 1 | 1 | 8 | 4 | 2 |
| OG0000358 | Unannotated | | none | | | | unannotated | 43 | 0 | 0 | 3 | 2 | 3 | 3 | 3 | 4 | 3 | 4 | 7 | 7 | 4 |
| OG0001016 | Other (secondary annotation) | Grp7_allergen domain family | Pfam (GA) | | Grp7_allergen | | unannotated | 23 | 0 | 0 | 4 | 1 | 2 | 1 | 1 | 6 | 1 | 1 | 3 | 2 | 1 |
| OG0001571 | Cytoskeleton | Cnn_1N domain family | Pfam (GA) | | Cnn_1N | Centrosomin | unannotated | 20 | 0 | 0 | 1 | 2 | 2 | 1 | 1 | 1 | 2 | 6 | 1 | 1 | 2 |
| OG0001687 | Other (secondary annotation) | WHD_SOWAH domain family | Pfam (GA) | | WHD_SOWAH | | unannotated | 19 | 0 | 0 | 1 | 1 | 1 | 1 | 1 | 1 | 2 | 5 | 1 | 3 | 2 |
| OG0001885 | Unannotated | | none | | | | unannotated | 19 | 0 | 0 | 1 | 2 | 1 | 2 | 2 | 1 | 5 | 2 | 1 | 1 | 1 |
| OG0001917 | Chromatin | Histone H2A deubiquitinase MYSM1 | Swiss-Prot best hit | | | Histone H2A deubiquitinase MYSM1 | unannotated | 19 | 0 | 0 | 1 | 1 | 2 | 1 | 1 | 1 | 6 | 3 | 1 | 1 | 1 |
| OG0002041 | Cytoskeleton | CFAP161 domain family | Pfam (GA) | | CFAP161 | Cilia- and flagella-associated protein 161 | unannotated | 18 | 0 | 0 | 2 | 2 | 2 | 2 | 2 | 1 | 1 | 1 | 2 | 1 | 2 |
| OG0006869 | Unannotated | | none | | | | unannotated | 14 | 0 | 0 | 2 | 1 | 1 | 1 | 1 | 2 | 1 | 1 | 2 | 1 | 1 |
| OG0008433 | Unannotated | | none | | | | unannotated | 13 | 0 | 0 | 1 | 2 | 1 | 2 | 1 | 1 | 1 | 1 | 1 | 1 | 1 |
| OG0008959 | Salivary (toolkit) | Triatox | Swiss-Prot best hit | | | Triatox | unannotated | 12 | 0 | 0 | 1 | 1 | 1 | 1 | 1 | 1 | 1 | 1 | 1 | 2 | 1 |
| OG0009125 | RNA processing | TUDOR domain family | Pfam (GA) | | TUDOR | Tudor domain-containing protein 1 | unannotated | 12 | 0 | 0 | 1 | 1 | 1 | 1 | 1 | 1 | 1 | 2 | 1 | 1 | 1 |
| OG0009388 | Transcription | Ras-responsive element-binding protein 1 | Swiss-Prot best hit | | | Ras-responsive element-binding protein 1 | unannotated | 12 | 0 | 0 | 1 | 1 | 1 | 1 | 1 | 1 | 1 | 2 | 1 | 1 | 1 |
| OG0009679 | RNA processing | Mat89Bb domain family | Pfam (GA) | | Mat89Bb | Integrator complex subunit 13 | unannotated | 12 | 0 | 0 | 1 | 1 | 1 | 1 | 1 | 1 | 1 | 2 | 1 | 1 | 1 |
| OG0010179 | Chemosensory (toolkit) | PBP_GOBP domain family | Pfam (GA) | | PBP_GOBP | | unannotated | 11 | 0 | 0 | 1 | 1 | 1 | 1 | 1 | 1 | 1 | 1 | 1 | 1 | 1 |
| OG0010358 | Other (secondary annotation) | Nck-associated protein 5 | Swiss-Prot best hit | | | Nck-associated protein 5 | unannotated | 11 | 0 | 0 | 1 | 1 | 1 | 1 | 1 | 1 | 1 | 1 | 1 | 1 | 1 |

### Table_S1_Genome_metrics

| Species | Assembly Size (Mb) | N50 (Mb) | L50 (rank) | Annotated Genes | Proteins (n°) | Genome BUSCO (%) | Protein BUSCO (%) | Biosample/Assembly/Bioproject accession |
|---|---|---|---|---|---|---|---|---|
| *Belminus herreri* | 1,107.6 | 59.84 | 8 | 20,312 | 20,704 | 98.3 | 94.9 | SAMN66209190 |
| *Mepraia spinolai* | 972.3 | 77.90 | 6 | 18,086 | 18,441 | 98.2 | 92.4 | SAMN66206950 |
| *Triatoma infestans* | 1,090.8 | 78.50 | 6 | 20,913 | 21,273 | 97.3 | 93.6 | SAMN66208570 |
| *Platymeris biguttatus* | 908.9 | 0.18 | 1,253 | 16,504 | 16,908 | 97.5 | 94.0 | SAMN66205303 |
| *Psammolestes arthuri* | 537.4 | 1.53 | 106 | 20,076 | 21,435 | 98.8 | 96.1 | SAMN66212996 |
| *Rhodnius brethesi* | 544.3 | 1.55 | 104 | 20,117 | 21,312 | 99.1 | 97.4 | SAMN66216110 |
| *Rhodnius ecuadoriensis* | 583.8 | 1.49 | 116 | 22,210 | 23,296 | 97.3 | 95.7 | SAMN66229944 |
| *Rhodnius prolixus* | 583.7 | 1.43 | 122 | 20,955 | 23,734 | 99.2 | 98.1 | SAMN66226101 |
| *Panstrongylus geniculatus* | 1,362.8 | 112.10 | 5 | 11,092 | 16,145 | 99.0 | 97.6 | GCA_964188295.1 |
| *Rhynocoris fuscipes* | 621.6 | 47.56 | 6 | 13,362 | 16,788 | 98.9 | 83.7 | GCA_040020575.1 |
| *Triatoma dimidiata* | 1,220.3 | 92.90 | 6 | 13,894 | 27,736 | 98.7 | 97.8 | GCA_964198125.1 |
| *Triatoma rubrofasciata* | 680.7 | 50.70 | 6 | 12,691 | 12,691 | 99.0 | 87.3 | PRJNA516044 |
| *Triatoma sanguisuga* | 1,162.0 | 94.97 | 5 | 17,799 | 17,799 | 99.1 | 94.2 | GCA_041753995.1 |

Assembly and annotation metrics across 13 reduviid genomes. All BUSCO scores calculated against the Hemiptera odb10 lineage dataset.

Annotated genes assessed using Agat v1.4.0 (agat_sq_stat_basic.pl)

### Table_S3_KEGGenrichment

| set | pathway | name | n_core | n_core_annotated | n_universe_pathway | n_universe | expected | fold | p | q | n_tested |
|---|---|---|---|---|---|---|---|---|---|---|---|
| predators (2) vs blood-feeders | map04974 | Protein digestion and absorption | 9 | 16 | 69 | 3922 | 0.2815 | 31.97 | 9.811e-13 | 2.796e-10 | 285 |
| predators (2) vs blood-feeders | map04972 | Pancreatic secretion | 9 | 16 | 79 | 3922 | 0.3223 | 27.93 | 3.505e-12 | 4.995e-10 | 285 |
| predators (2) vs blood-feeders | map04080 | Neuroactive ligand-receptor interaction | 9 | 16 | 108 | 3922 | 0.4406 | 20.43 | 6.352e-11 | 6.035e-09 | 285 |

### Table_S4_Haema-toolkit

| category | family | pfam_domains | n_orthogroups | orthogroups |
| --- | --- | --- | --- | --- |
| chemosensory | Odorant receptor | 7tm_6 | 27 | OG0000011; OG0000217; OG0000218; OG0000231; OG0000232; OG0000371; OG0000443; OG0000466; OG0000536; OG0000657; OG0000778; OG0000828; OG0001333; OG0001876; OG0002319; OG0002590; OG0005649; OG0005894; OG0005983; OG0008360; OG0010864; OG0012014; OG0013941; OG0015057; OG0015117; OG0015708; OG0017905 |
| chemosensory | Gustatory receptor | 7tm_7 | 2 | OG0004929; OG0011029 |
| chemosensory | Ionotropic receptor | Lig_chan, Lig_chan-Glu_bd | 46 | OG0000259; OG0000456; OG0000561; OG0000686; OG0000946; OG0001012; OG0001103; OG0001651; OG0001664; OG0001809; OG0002109; OG0002184; OG0002187; OG0002726; OG0002923; OG0002939; OG0003077; OG0003438; OG0003528; OG0003865; OG0004676; OG0004680; OG0005039; OG0005071; OG0006791; OG0007257; OG0007262; OG0007639; OG0007781; OG0007834; OG0007856; OG0008026; OG0008587; OG0009003; OG0009030; OG0009323; OG0010914; OG0012512; OG0013366; OG0014230; OG0014388; OG0016279; OG0017404; OG0017750; OG0017760; OG0017982 |
| chemosensory | Odorant-binding protein | PBP_GOBP | 5 | OG0002147; OG0003118; OG0003843; OG0006718; OG0010634 |
| chemosensory | Chemosensory protein | OS-D | 12 | OG0000087; OG0001903; OG0003262; OG0003820; OG0003830; OG0005811; OG0008405; OG0008748; OG0009605; OG0013104; OG0015499; OG0015618 |
| detoxification | Cytochrome P450 | p450 | 70 | OG0000018; OG0000037; OG0000125; OG0000159; OG0000177; OG0000241; OG0000274; OG0000326; OG0000467; OG0000544; OG0000552; OG0000792; OG0000840; OG0000883; OG0000990; OG0001055; OG0001085; OG0001141; OG0001544; OG0001587; OG0002169; OG0002322; OG0002849; OG0002931; OG0003187; OG0003359; OG0003545; OG0003654; OG0004272; OG0004881; OG0005181; OG0005185; OG0005720; OG0006213; OG0006400; OG0006996; OG0007206; OG0007255; OG0007594; OG0008756; OG0008782; OG0009362; OG0009495; OG0009660; OG0010197; OG0010657; OG0011111; OG0011149; OG0011219; OG0011667; OG0012357; OG0012896; OG0013116; OG0013119; OG0013124; OG0013542; OG0013731; OG0014082; OG0014120; OG0014452; OG0014502; OG0014507; OG0015118; OG0015350; OG0015651; OG0015793; OG0015804; OG0015842; OG0015914; OG0017610 |
| detoxification | Glutathione S-transferase | GST_N, GST_N_2, GST_N_3, GST_N_4, GST_C, GST_C_2, GST_C_3, GST_C_4, GST_C_6 | 25 | OG0001079; OG0001753; OG0002117; OG0002465; OG0002706; OG0003292; OG0003296; OG0004759; OG0005234; OG0005434; OG0005457; OG0005465; OG0005897; OG0005934; OG0006544; OG0006663; OG0007147; OG0007157; OG0007582; OG0007724; OG0008456; OG0009154; OG0015083; OG0015684; OG0015913 |
| detoxification | UDP-glycosyltransferase | UDPGT | 10 | OG0000067; OG0000285; OG0000541; OG0001199; OG0005292; OG0007853; OG0010615; OG0014379; OG0015142; OG0015143 |
| detoxification | Carboxylesterase | COesterase | 39 | OG0000021; OG0000199; OG0000392; OG0000538; OG0000835; OG0001043; OG0001787; OG0002399; OG0002832; OG0002948; OG0003481; OG0004983; OG0005498; OG0005548; OG0006071; OG0006644; OG0006739; OG0007260; OG0007433; OG0007679; OG0007971; OG0010210; OG0010212; OG0010325; OG0010646; OG0010888; OG0011303; OG0011370; OG0011425; OG0011555; OG0011602; OG0012142; OG0012915; OG0013121; OG0014219; OG0014775; OG0014884; OG0017726; OG0017747 |
| detoxification | ABC transporter | ABC_tran, ABC_membrane, ABC2_membrane, ABC2_membrane_3, ABC_membrane_2 | 63 | OG0000474; OG0000605; OG0001042; OG0001150; OG0001235; OG0001287; OG0001384; OG0001861; OG0002372; OG0002463; OG0002483; OG0002799; OG0002818; OG0003019; OG0003407; OG0003554; OG0003956; OG0003971; OG0004084; OG0004093; OG0004371; OG0004396; OG0004442; OG0004446; OG0004655; OG0004662; OG0004681; OG0005106; OG0005244; OG0005298; OG0005415; OG0005687; OG0005828; OG0006162; OG0006799; OG0006814; OG0006816; OG0007090; OG0007104; OG0007105; OG0007287; OG0007378; OG0007543; OG0007927; OG0008195; OG0008389; OG0008777; OG0008809; OG0009698; OG0009748; OG0009966; OG0010290; OG0011107; OG0013227; OG0013565; OG0015213; OG0015272; OG0015621; OG0015833; OG0016704; OG0017725; OG0017821; OG0017892 |
| detoxification | Aldo-keto reductase | Aldo_ket_red | 9 | OG0000511; OG0003760; OG0003825; OG0004549; OG0005015; OG0006264; OG0008767; OG0009554; OG0015616 |
| digestion | Trypsin-like serine protease | Trypsin | 71 | OG0000343; OG0000610; OG0000771; OG0001092; OG0001139; OG0001180; OG0001508; OG0001887; OG0002269; OG0002301; OG0002866; OG0002869; OG0002896; OG0003353; OG0003495; OG0003771; OG0003797; OG0004341; OG0004384; OG0004746; OG0004843; OG0005515; OG0005539; OG0005782; OG0006052; OG0006061; OG0006464; OG0006624; OG0006673; OG0007193; OG0007500; OG0007512; OG0007977; OG0008251; OG0008290; OG0008514; OG0008593; OG0008684; OG0008913; OG0008956; OG0008994; OG0009045; OG0009116; OG0009304; OG0009575; OG0009886; OG0009939; OG0010113; OG0011063; OG0011148; OG0011194; OG0011324; OG0011553; OG0011917; OG0012070; OG0012104; OG0012303; OG0012329; OG0012345; OG0012725; OG0013734; OG0014469; OG0014470; OG0014481; OG0015131; OG0015779; OG0015836; OG0015838; OG0015884; OG0015935; OG0017769 |
| digestion | Cysteine protease (cathepsin L/B) | Peptidase_C1 | 20 | OG0000248; OG0000281; OG0000507; OG0003260; OG0003298; OG0004778; OG0006283; OG0008703; OG0008948; OG0010067; OG0010755; OG0012249; OG0013671; OG0015153; OG0015495; OG0015592; OG0015841; OG0017762; OG0017881; OG0018127 |
| digestion | Aspartic protease (cathepsin D) | Asp | 13 | OG0000235; OG0000288; OG0001643; OG0004103; OG0004274; OG0004298; OG0006060; OG0007692; OG0008979; OG0010033; OG0011307; OG0015447; OG0015910 |
| digestion | Carboxypeptidase | Peptidase_M14 | 13 | OG0001790; OG0002129; OG0002299; OG0002406; OG0003354; OG0003854; OG0004228; OG0004649; OG0005378; OG0005545; OG0006117; OG0011795; OG0014164 |
| digestion | Aminopeptidase N | Peptidase_M1 | 15 | OG0000591; OG0002103; OG0004312; OG0004654; OG0004960; OG0005070; OG0006413; OG0007770; OG0009960; OG0010107; OG0010208; OG0011167; OG0012463; OG0014089; OG0014501 |
| digestion | Lipase | Lipase, Lipase_3, Abhydro_lipase, DUF900 | 34 | OG0000293; OG0000827; OG0000986; OG0002128; OG0002414; OG0002933; OG0003182; OG0003401; OG0004098; OG0004440; OG0005179; OG0005265; OG0005512; OG0006694; OG0007108; OG0007109; OG0007122; OG0007148; OG0007204; OG0007298; OG0007585; OG0007782; OG0007803; OG0008391; OG0008783; OG0008945; OG0009880; OG0010558; OG0010559; OG0010988; OG0011617; OG0013496; OG0015900; OG0017820 |
| digestion | Alpha-amylase | Alpha-amylase | 7 | OG0001056; OG0003258; OG0003941; OG0007062; OG0007325; OG0008600; OG0010368 |
| salivary | Lipocalin | Lipocalin, Lipocalin_2, Lipocalin_3, Lipocalin_4, Lipocalin_5, Lipocalin_6, Lipocalin_7 | 5 | OG0003835; OG0004414; OG0006405; OG0007507; OG0009119 |
| salivary | Kazal-type protease inhibitor | Kazal_1, Kazal_2 | 17 | OG0000462; OG0000526; OG0003350; OG0003844; OG0004085; OG0005141; OG0005851; OG0007542; OG0007989; OG0008912; OG0009141; OG0009853; OG0012174; OG0012340; OG0013735; OG0015627; OG0017977 |
| salivary | Apyrase | Apyrase, 5_nucleotid | 7 | OG0002284; OG0003416; OG0003807; OG0005825; OG0009288; OG0009325; OG0014434 |
| salivary | Antigen-5 / CAP | CAP | 9 | OG0000020; OG0000344; OG0001132; OG0001388; OG0001792; OG0004688; OG0009948; OG0017705; OG0017833 |
| salivary | Kunitz inhibitor | Kunitz_BPTI | 5 | OG0001201; OG0001372; OG0004015; OG0004343; OG0013648 |
| salivary | Serpin | Serpin | 13 | OG0000054; OG0000479; OG0000948; OG0002839; OG0004661; OG0006502; OG0008312; OG0010489; OG0012898; OG0015782; OG0015789; OG0017998; OG0018190 |
| salivary | Thrombin inhibitor / Cystatin | Cystatin | 0 | |
| transport | Aquaporin | MIP | 7 | OG0000666; OG0000816; OG0003313; OG0004699; OG0006169; OG0009128; OG0009664 |
| transport | Amino acid transporter | Aa_trans | 21 | OG0000090; OG0001221; OG0001253; OG0001295; OG0001385; OG0002280; OG0002281; OG0002416; OG0002480; OG0003339; OG0003857; OG0003882; OG0005243; OG0005502; OG0006256; OG0007323; OG0007839; OG0008444; OG0010645; OG0015603; OG0017530 |
| transport | Sugar transporter | Sugar_tr | 77 | OG0000114; OG0000377; OG0000425; OG0000457; OG0000496; OG0000498; OG0000543; OG0000554; OG0000564; OG0000581; OG0000705; OG0000976; OG0001088; OG0001127; OG0001236; OG0001244; OG0001639; OG0001640; OG0001663; OG0001699; OG0001813; OG0001908; OG0002000; OG0002181; OG0002627; OG0003066; OG0003169; OG0003330; OG0003529; OG0003809; OG0003847; OG0003996; OG0004011; OG0004081; OG0004182; OG0004269; OG0004511; OG0004555; OG0005008; OG0005137; OG0005458; OG0006164; OG0006167; OG0006367; OG0006533; OG0006758; OG0006759; OG0006986; OG0007051; OG0007143; OG0007552; OG0007608; OG0007918; OG0008069; OG0008390; OG0008596; OG0008704; OG0008770; OG0009161; OG0009627; OG0009799; OG0010161; OG0010236; OG0010993; OG0011052; OG0011562; OG0012432; OG0012654; OG0013222; OG0013654; OG0013715; OG0014342; OG0015645; OG0015742; OG0015839; OG0017873; OG0017999 |
| iron_heme | Ferritin | Ferritin | 4 | OG0000512; OG0000813; OG0005093; OG0008343 |
| iron_heme | Transferrin | Transferrin | 4 | OG0005182; OG0006397; OG0008643; OG0011034 |
| iron_heme | Heme oxygenase | Heme_oxygenase | 1 | OG0005418 |
| cuticle | Cuticle protein (R&R) | Chitin_bind_4 | 74 | OG0000029; OG0000086; OG0000113; OG0000333; OG0000405; OG0000428; OG0000430; OG0000500; OG0000560; OG0000772; OG0000944; OG0001545; OG0001559; OG0002469; OG0002757; OG0002802; OG0003050; OG0003414; OG0003987; OG0004199; OG0004728; OG0004729; OG0005356; OG0005572; OG0005802; OG0005803; OG0005810; OG0006013; OG0006105; OG0006975; OG0006992; OG0007299; OG0007461; OG0007686; OG0007739; OG0007902; OG0007917; OG0007920; OG0007921; OG0007982; OG0008883; OG0008937; OG0008947; OG0008961; OG0009107; OG0009111; OG0009222; OG0009322; OG0009384; OG0009402; OG0009403; OG0009591; OG0009884; OG0009926; OG0010010; OG0010109; OG0010253; OG0010281; OG0010794; OG0010863; OG0010877; OG0011095; OG0011522; OG0011754; OG0011900; OG0012337; OG0012341; OG0012413; OG0013308; OG0015854; OG0015878; OG0016575; OG0017715; OG0018091 |
| cuticle | Cuticle protein (other) | Cuticle_1, Cuticle_2, Cuticle_3, CPCFC | 2 | OG0000209; OG0006664 |
| lipid_storage | Perilipin | Perilipin | 3 | OG0006676; OG0009819; OG0012687 |
| lipid_storage | Vitellogenin / apolipophorin | Vitellogenin_N, DUF1943, VWD | 8 | OG0000631; OG0000921; OG0001950; OG0002377; OG0003479; OG0005969; OG0008439; OG0012928 |
| immunity | Defensin | Defensin_2 | 8 | OG0000272; OG0010711; OG0014119; OG0014179; OG0017921; OG0017922; OG0017942; OG0018070 |
| immunity | Lysozyme | Lys | 4 | OG0000129; OG0000513; OG0003114; OG0008981 |
| immunity | Peptidoglycan recognition protein | Amidase_2 | 4 | OG0000677; OG0001230; OG0001949; OG0012185 |
| immunity | Gram-negative binding protein | Glyco_hydro_16 | 2 | OG0004311; OG0004428 |

### Table_S5_BF-tribe-cores

| core | orthogroup | identity | annotation_method | eggnog_description | pfam_consensus | swissprot_consensus | quality_class | n_proteins | PLABI | RHYFU | BELHE | PSAAR | RHOBR | RHOEC | RHOPR | MEPSP | PGSAN | TDSAN | TRIIN | TRIRU | TRISA |
|---|---|---|---|---|---|---|---|---|---|---|---|---|---|---|---|---|---|---|---|---|---|
| Rhodniini (4) vs all | OG0000573 | zinc finger | eggNOG-mapper | zinc finger | | | annotated | 32 | 0 | 0 | 0 | 7 | 5 | 7 | 13 | 0 | 0 | 0 | 0 | 0 | 0 |
| Rhodniini (4) vs all | OG0000770 | Tetratricopeptide repeat protein, tpr | eggNOG-mapper | Tetratricopeptide repeat protein, tpr | | | annotated | 27 | 0 | 0 | 0 | 2 | 14 | 1 | 10 | 0 | 0 | 0 | 0 | 0 | 0 |
| Rhodniini (4) vs all | OG0000837 | zinc finger | eggNOG-mapper | zinc finger | | | annotated | 26 | 0 | 0 | 0 | 2 | 3 | 14 | 7 | 0 | 0 | 0 | 0 | 0 | 0 |
| Rhodniini (4) vs all | OG0004157 | Vestigial/Tondu family | eggNOG-mapper | Vestigial/Tondu family | | | annotated | 16 | 0 | 0 | 0 | 4 | 7 | 3 | 2 | 0 | 0 | 0 | 0 | 0 | 0 |
| Rhodniini (4) vs all | OG0008926 | The proteasome is a multicatalytic proteinase complex which is characterized by its ability to cleave peptides with Arg, Phe, Tyr, Leu, and Glu adjacent to the leaving group at neutral or slightly basic pH | eggNOG-mapper | The proteasome is a multicatalytic proteinase complex which is characterized by its ability to cleave peptides with Arg, Phe, Tyr, Leu, and Glu adjacent to the leaving group at neutral or slightly basic pH | | Proteasome subunit alpha type-2 | annotated | 13 | 0 | 0 | 0 | 1 | 8 | 3 | 1 | 0 | 0 | 0 | 0 | 0 | 0 |
| Rhodniini (4) vs all | OG0011209 | Myb/SANT-like DNA-binding domain | eggNOG-mapper | Myb/SANT-like DNA-binding domain | | | annotated | 10 | 0 | 0 | 0 | 2 | 2 | 1 | 5 | 0 | 0 | 0 | 0 | 0 | 0 |
| Rhodniini (4) vs all | OG0011952 | C2H2-type zinc finger | eggNOG-mapper | C2H2-type zinc finger | | Histone-lysine N-methyltransferase PRDM16 | annotated | 8 | 0 | 0 | 0 | 1 | 2 | 4 | 1 | 0 | 0 | 0 | 0 | 0 | 0 |
| Rhodniini (4) vs all | OG0012372 | sensory perception of sound | eggNOG-mapper | sensory perception of sound | | | annotated | 7 | 0 | 0 | 0 | 1 | 1 | 3 | 2 | 0 | 0 | 0 | 0 | 0 | 0 |
| Rhodniini (4) vs all | OG0013250 | ATPase activity. It is involved in the biological process described with microtubule-based movement | eggNOG-mapper | ATPase activity. It is involved in the biological process described with microtubule-based movement | | | annotated | 5 | 0 | 0 | 0 | 2 | 1 | 1 | 1 | 0 | 0 | 0 | 0 | 0 | 0 |
| Rhodniini (4) vs all | OG0013257 | Zinc finger protein | eggNOG-mapper | Zinc finger protein | zf-H2C2_5 | Zinc finger protein 235 | annotated | 5 | 0 | 0 | 0 | 2 | 1 | 1 | 1 | 0 | 0 | 0 | 0 | 0 | 0 |
| Rhodniini (4) vs all | OG0013303 | basic region leucin zipper | eggNOG-mapper | basic region leucin zipper | | | annotated | 5 | 0 | 0 | 0 | 1 | 2 | 1 | 1 | 0 | 0 | 0 | 0 | 0 | 0 |
| Rhodniini (4) vs all | OG0013312 | Vestigial/Tondu family | eggNOG-mapper | Vestigial/Tondu family | | | annotated | 5 | 0 | 0 | 0 | 1 | 1 | 1 | 2 | 0 | 0 | 0 | 0 | 0 | 0 |
| Rhodniini (4) vs all | OG0013319 | Zinc finger protein | eggNOG-mapper | Zinc finger protein | zf-H2C2_5 | Zinc finger protein 624 | annotated | 5 | 0 | 0 | 0 | 2 | 1 | 1 | 1 | 0 | 0 | 0 | 0 | 0 | 0 |
| Rhodniini (4) vs all | OG0013322 | Zinc finger protein | eggNOG-mapper | Zinc finger protein | zf-H2C2_5 | Zinc finger protein 431 | annotated | 5 | 0 | 0 | 0 | 1 | 2 | 1 | 1 | 0 | 0 | 0 | 0 | 0 | 0 |
| Rhodniini (4) vs all | OG0013775 | Anaphase-promoting complex subunit 11 RING-H2 finger | eggNOG-mapper | Anaphase-promoting complex subunit 11 RING-H2 finger | zf-rbx1 | RING-box protein 2 | annotated | 4 | 0 | 0 | 0 | 1 | 1 | 1 | 1 | 0 | 0 | 0 | 0 | 0 | 0 |
| Rhodniini (4) vs all | OG0013811 | Zinc finger protein | eggNOG-mapper | Zinc finger protein | zf-H2C2_2 | Zinc finger protein 26 | annotated | 4 | 0 | 0 | 0 | 1 | 1 | 1 | 1 | 0 | 0 | 0 | 0 | 0 | 0 |
| Rhodniini (4) vs all | OG0013812 | Zinc finger protein | eggNOG-mapper | Zinc finger protein | zf-C2H2_16 | Zinc finger and SCAN domain-containing protein 2 | annotated | 4 | 0 | 0 | 0 | 1 | 1 | 1 | 1 | 0 | 0 | 0 | 0 | 0 | 0 |
| Rhodniini (4) vs all | OG0013835 | zinc finger | eggNOG-mapper | zinc finger | | | annotated | 4 | 0 | 0 | 0 | 1 | 1 | 1 | 1 | 0 | 0 | 0 | 0 | 0 | 0 |
| Rhodniini (4) vs all | OG0013864 | Zinc finger protein 512B | eggNOG-mapper | Zinc finger protein 512B | | | annotated | 4 | 0 | 0 | 0 | 1 | 1 | 1 | 1 | 0 | 0 | 0 | 0 | 0 | 0 |
| Rhodniini (4) vs all | OG0013891 | Nuclear protein Es2 | eggNOG-mapper | Nuclear protein Es2 | Es2 | Splicing factor ESS-2 homolog | annotated | 4 | 0 | 0 | 0 | 1 | 1 | 1 | 1 | 0 | 0 | 0 | 0 | 0 | 0 |
| Rhodniini (4) vs all | OG0013903 | apoptotic process | eggNOG-mapper | apoptotic process | RASSF8-10_RA | Apoptosis-stimulating of p53 protein 2 | annotated | 4 | 0 | 0 | 0 | 1 | 1 | 1 | 1 | 0 | 0 | 0 | 0 | 0 | 0 |
| Rhodniini (4) vs all | OG0013906 | Immunoglobulin like | eggNOG-mapper | Immunoglobulin like | | Cell adhesion molecule Dscam1 | annotated | 4 | 0 | 0 | 0 | 1 | 1 | 1 | 1 | 0 | 0 | 0 | 0 | 0 | 0 |
| Rhodniini (4) vs all | OG0013956 | Zinc finger protein | eggNOG-mapper | Zinc finger protein | zf-H2C2_5 | Zinc finger protein 782 | annotated | 4 | 0 | 0 | 0 | 1 | 1 | 1 | 1 | 0 | 0 | 0 | 0 | 0 | 0 |
| Rhodniini (4) vs all | OG0013957 | Zinc finger protein | eggNOG-mapper | Zinc finger protein | zf-C2H2_16 | Zinc finger protein 782 | annotated | 4 | 0 | 0 | 0 | 1 | 1 | 1 | 1 | 0 | 0 | 0 | 0 | 0 | 0 |
| Rhodniini (4) vs all | OG0000835 | Carboxylesterase family | eggNOG-mapper | Carboxylesterase family | | | low-coverage | 26 | 0 | 0 | 0 | 6 | 5 | 5 | 10 | 0 | 0 | 0 | 0 | 0 | 0 |
| Rhodniini (4) vs all | OG0003147 | Glycine cleavage H-protein | eggNOG-mapper | Glycine cleavage H-protein | | | low-coverage | 17 | 0 | 0 | 0 | 3 | 10 | 3 | 1 | 0 | 0 | 0 | 0 | 0 | 0 |
| Rhodniini (4) vs all | OG0005529 | Suprabasin | eggNOG-mapper | Suprabasin | | | low-coverage | 15 | 0 | 0 | 0 | 1 | 1 | 7 | 6 | 0 | 0 | 0 | 0 | 0 | 0 |
| Rhodniini (4) vs all | OG0011617 | Lipase (class 3) | eggNOG-mapper | Lipase (class 3) | | | low-coverage | 9 | 0 | 0 | 0 | 2 | 3 | 2 | 2 | 0 | 0 | 0 | 0 | 0 | 0 |
| Rhodniini (4) vs all | OG0011964 | Vestigial/Tondu family | eggNOG-mapper | Vestigial/Tondu family | | | low-coverage | 8 | 0 | 0 | 0 | 1 | 2 | 2 | 3 | 0 | 0 | 0 | 0 | 0 | 0 |
| Rhodniini (4) vs all | OG0000399 | K02A2.6-like | eggNOG-mapper | K02A2.6-like | | | TE-like | 41 | 0 | 0 | 0 | 25 | 4 | 1 | 11 | 0 | 0 | 0 | 0 | 0 | 0 |
| Rhodniini (4) vs all | OG0001094 | transposition, RNA-mediated | eggNOG-mapper | transposition, RNA-mediated | | | TE-like | 23 | 0 | 0 | 0 | 8 | 2 | 10 | 3 | 0 | 0 | 0 | 0 | 0 | 0 |
| Rhodniini (4) vs all | OG0001990 | gag-polyprotein putative aspartyl protease | eggNOG-mapper | gag-polyprotein putative aspartyl protease | gag-asp_proteas | | TE-like | 19 | 0 | 0 | 0 | 2 | 3 | 6 | 8 | 0 | 0 | 0 | 0 | 0 | 0 |
| Rhodniini (4) vs all | OG0013742 | gag-polyprotein putative aspartyl protease | eggNOG-mapper | gag-polyprotein putative aspartyl protease | | | TE-like | 4 | 0 | 0 | 0 | 1 | 1 | 1 | 1 | 0 | 0 | 0 | 0 | 0 | 0 |
| Rhodniini (4) vs all | OG0000141 | | none | | | | unannotated | 82 | 0 | 0 | 0 | 25 | 7 | 2 | 48 | 0 | 0 | 0 | 0 | 0 | 0 |
| Rhodniini (4) vs all | OG0000188 | | none | | | | unannotated | 67 | 0 | 0 | 0 | 18 | 20 | 24 | 5 | 0 | 0 | 0 | 0 | 0 | 0 |
| Rhodniini (4) vs all | OG0000233 | | none | | | | unannotated | 58 | 0 | 0 | 0 | 19 | 10 | 17 | 12 | 0 | 0 | 0 | 0 | 0 | 0 |
| Rhodniini (4) vs all | OG0000401 | | none | | | | unannotated | 41 | 0 | 0 | 0 | 6 | 5 | 2 | 28 | 0 | 0 | 0 | 0 | 0 | 0 |
| Rhodniini (4) vs all | OG0000482 | Dimer_Tnp_hAT domain family | Pfam (GA) | | Dimer_Tnp_hAT | | unannotated | 36 | 0 | 0 | 0 | 3 | 30 | 1 | 2 | 0 | 0 | 0 | 0 | 0 | 0 |
| Rhodniini (4) vs all | OG0000502 | | none | | | | unannotated | 35 | 0 | 0 | 0 | 1 | 3 | 26 | 5 | 0 | 0 | 0 | 0 | 0 | 0 |
| Rhodniini (4) vs all | OG0000571 | | none | | | | unannotated | 32 | 0 | 0 | 0 | 14 | 5 | 7 | 6 | 0 | 0 | 0 | 0 | 0 | 0 |
| Rhodniini (4) vs all | OG0000572 | | none | | | | unannotated | 32 | 0 | 0 | 0 | 3 | 5 | 22 | 2 | 0 | 0 | 0 | 0 | 0 | 0 |
| Rhodniini (4) vs all | OG0000636 | | none | | | | unannotated | 30 | 0 | 0 | 0 | 1 | 23 | 5 | 1 | 0 | 0 | 0 | 0 | 0 | 0 |
| Rhodniini (4) vs all | OG0000637 | | none | | | | unannotated | 30 | 0 | 0 | 0 | 6 | 7 | 7 | 10 | 0 | 0 | 0 | 0 | 0 | 0 |
| Rhodniini (4) vs all | OG0000709 | | none | | | | unannotated | 28 | 0 | 0 | 0 | 4 | 4 | 8 | 12 | 0 | 0 | 0 | 0 | 0 | 0 |
| Rhodniini (4) vs all | OG0000710 | | none | | | | unannotated | 28 | 0 | 0 | 0 | 8 | 13 | 2 | 5 | 0 | 0 | 0 | 0 | 0 | 0 |
| Rhodniini (4) vs all | OG0000838 | | none | | | | unannotated | 26 | 0 | 0 | 0 | 7 | 11 | 7 | 1 | 0 | 0 | 0 | 0 | 0 | 0 |
| Rhodniini (4) vs all | OG0000903 | | none | | | | unannotated | 25 | 0 | 0 | 0 | 5 | 4 | 7 | 9 | 0 | 0 | 0 | 0 | 0 | 0 |
| Rhodniini (4) vs all | OG0000904 | | none | | | | unannotated | 25 | 0 | 0 | 0 | 7 | 1 | 1 | 16 | 0 | 0 | 0 | 0 | 0 | 0 |
| Rhodniini (4) vs all | OG0001095 | | none | | | | unannotated | 23 | 0 | 0 | 0 | 16 | 3 | 2 | 2 | 0 | 0 | 0 | 0 | 0 | 0 |
| Rhodniini (4) vs all | OG0001096 | | none | | | | unannotated | 23 | 0 | 0 | 0 | 7 | 9 | 2 | 5 | 0 | 0 | 0 | 0 | 0 | 0 |
| Rhodniini (4) vs all | OG0001098 | | none | | | | unannotated | 23 | 0 | 0 | 0 | 2 | 1 | 8 | 12 | 0 | 0 | 0 | 0 | 0 | 0 |
| Rhodniini (4) vs all | OG0001255 | | none | | | | unannotated | 22 | 0 | 0 | 0 | 5 | 8 | 7 | 2 | 0 | 0 | 0 | 0 | 0 | 0 |
| Rhodniini (4) vs all | OG0001256 | | none | | | | unannotated | 22 | 0 | 0 | 0 | 9 | 2 | 6 | 5 | 0 | 0 | 0 | 0 | 0 | 0 |
| Rhodniini (4) vs all | OG0001257 | | none | | | | unannotated | 22 | 0 | 0 | 0 | 1 | 7 | 11 | 3 | 0 | 0 | 0 | 0 | 0 | 0 |
| Rhodniini (4) vs all | OG0002445 | | none | | | | unannotated | 18 | 0 | 0 | 0 | 1 | 4 | 9 | 4 | 0 | 0 | 0 | 0 | 0 | 0 |
| Rhodniini (4) vs all | OG0003150 | | none | | | | unannotated | 17 | 0 | 0 | 0 | 1 | 1 | 13 | 2 | 0 | 0 | 0 | 0 | 0 | 0 |
| Rhodniini (4) vs all | OG0004153 | | none | | | | unannotated | 16 | 0 | 0 | 0 | 10 | 2 | 1 | 3 | 0 | 0 | 0 | 0 | 0 | 0 |
| Rhodniini (4) vs all | OG0004158 | | none | | | | unannotated | 16 | 0 | 0 | 0 | 3 | 3 | 9 | 1 | 0 | 0 | 0 | 0 | 0 | 0 |
| Rhodniini (4) vs all | OG0004163 | | none | | | | unannotated | 16 | 0 | 0 | 0 | 4 | 3 | 4 | 5 | 0 | 0 | 0 | 0 | 0 | 0 |
| Rhodniini (4) vs all | OG0004165 | | none | | | | unannotated | 16 | 0 | 0 | 0 | 3 | 7 | 1 | 5 | 0 | 0 | 0 | 0 | 0 | 0 |
| Rhodniini (4) vs all | OG0004167 | | none | | | | unannotated | 16 | 0 | 0 | 0 | 1 | 2 | 11 | 2 | 0 | 0 | 0 | 0 | 0 | 0 |
| Rhodniini (4) vs all | OG0005520 | Nitrophorin domain family | Pfam (GA) | | Nitrophorin | | unannotated | 15 | 0 | 0 | 0 | 1 | 5 | 2 | 7 | 0 | 0 | 0 | 0 | 0 | 0 |
| Rhodniini (4) vs all | OG0005523 | | none | | | | unannotated | 15 | 0 | 0 | 0 | 5 | 2 | 4 | 4 | 0 | 0 | 0 | 0 | 0 | 0 |
| Rhodniini (4) vs all | OG0005524 | | none | | | | unannotated | 15 | 0 | 0 | 0 | 4 | 4 | 3 | 4 | 0 | 0 | 0 | 0 | 0 | 0 |
| Rhodniini (4) vs all | OG0005528 | | none | | | | unannotated | 15 | 0 | 0 | 0 | 1 | 2 | 10 | 2 | 0 | 0 | 0 | 0 | 0 | 0 |
| Rhodniini (4) vs all | OG0005530 | | none | | | | unannotated | 15 | 0 | 0 | 0 | 2 | 2 | 8 | 3 | 0 | 0 | 0 | 0 | 0 | 0 |
| Rhodniini (4) vs all | OG0007225 | | none | | | | unannotated | 14 | 0 | 0 | 0 | 2 | 1 | 5 | 6 | 0 | 0 | 0 | 0 | 0 | 0 |
| Rhodniini (4) vs all | OG0007227 | | none | | | | unannotated | 14 | 0 | 0 | 0 | 2 | 4 | 3 | 5 | 0 | 0 | 0 | 0 | 0 | 0 |
| Rhodniini (4) vs all | OG0007231 | | none | | | | unannotated | 14 | 0 | 0 | 0 | 1 | 4 | 3 | 6 | 0 | 0 | 0 | 0 | 0 | 0 |
| Rhodniini (4) vs all | OG0008924 | LEDGF domain family | Pfam (GA) | | LEDGF | Hepatoma-derived growth factor-related protein 2 | unannotated | 13 | 0 | 0 | 0 | 4 | 1 | 4 | 4 | 0 | 0 | 0 | 0 | 0 | 0 |
| Rhodniini (4) vs all | OG0008925 | | none | | | | unannotated | 13 | 0 | 0 | 0 | 3 | 6 | 3 | 1 | 0 | 0 | 0 | 0 | 0 | 0 |
| Rhodniini (4) vs all | OG0008927 | | none | | | | unannotated | 13 | 0 | 0 | 0 | 2 | 2 | 3 | 6 | 0 | 0 | 0 | 0 | 0 | 0 |
| Rhodniini (4) vs all | OG0009973 | | none | | | | unannotated | 12 | 0 | 0 | 0 | 1 | 4 | 6 | 1 | 0 | 0 | 0 | 0 | 0 | 0 |
| Rhodniini (4) vs all | OG0009979 | | none | | | | unannotated | 12 | 0 | 0 | 0 | 3 | 3 | 4 | 2 | 0 | 0 | 0 | 0 | 0 | 0 |
| Rhodniini (4) vs all | OG0009982 | | none | | | | unannotated | 12 | 0 | 0 | 0 | 3 | 4 | 1 | 4 | 0 | 0 | 0 | 0 | 0 | 0 |
| Rhodniini (4) vs all | OG0009984 | | none | | | | unannotated | 12 | 0 | 0 | 0 | 1 | 1 | 3 | 7 | 0 | 0 | 0 | 0 | 0 | 0 |
| Rhodniini (4) vs all | OG0010667 | | none | | | | unannotated | 11 | 0 | 0 | 0 | 2 | 2 | 6 | 1 | 0 | 0 | 0 | 0 | 0 | 0 |
| Rhodniini (4) vs all | OG0010668 | | none | | | | unannotated | 11 | 0 | 0 | 0 | 5 | 1 | 2 | 3 | 0 | 0 | 0 | 0 | 0 | 0 |
| Rhodniini (4) vs all | OG0010669 | Triabin domain family | Pfam (GA) | | Triabin | | unannotated | 11 | 0 | 0 | 0 | 3 | 1 | 1 | 6 | 0 | 0 | 0 | 0 | 0 | 0 |
| Rhodniini (4) vs all | OG0010672 | | none | | | | unannotated | 11 | 0 | 0 | 0 | 2 | 7 | 1 | 1 | 0 | 0 | 0 | 0 | 0 | 0 |
| Rhodniini (4) vs all | OG0010676 | | none | | | | unannotated | 11 | 0 | 0 | 0 | 2 | 3 | 2 | 4 | 0 | 0 | 0 | 0 | 0 | 0 |
| Rhodniini (4) vs all | OG0010679 | | none | | | | unannotated | 11 | 0 | 0 | 0 | 2 | 2 | 3 | 4 | 0 | 0 | 0 | 0 | 0 | 0 |
| Rhodniini (4) vs all | OG0010681 | | none | | | | unannotated | 11 | 0 | 0 | 0 | 2 | 2 | 3 | 4 | 0 | 0 | 0 | 0 | 0 | 0 |
| Rhodniini (4) vs all | OG0011199 | | none | | | | unannotated | 10 | 0 | 0 | 0 | 6 | 1 | 1 | 2 | 0 | 0 | 0 | 0 | 0 | 0 |
| Rhodniini (4) vs all | OG0011202 | | none | | | | unannotated | 10 | 0 | 0 | 0 | 1 | 3 | 4 | 2 | 0 | 0 | 0 | 0 | 0 | 0 |
| Rhodniini (4) vs all | OG0011210 | | none | | | | unannotated | 10 | 0 | 0 | 0 | 2 | 2 | 3 | 3 | 0 | 0 | 0 | 0 | 0 | 0 |
| Rhodniini (4) vs all | OG0011213 | | none | | | | unannotated | 10 | 0 | 0 | 0 | 3 | 2 | 2 | 3 | 0 | 0 | 0 | 0 | 0 | 0 |
| Rhodniini (4) vs all | OG0011215 | | none | | | | unannotated | 10 | 0 | 0 | 0 | 1 | 5 | 1 | 3 | 0 | 0 | 0 | 0 | 0 | 0 |
| Rhodniini (4) vs all | OG0011216 | LEDGF domain family | Pfam (GA) | | LEDGF | Hepatoma-derived growth factor | unannotated | 10 | 0 | 0 | 0 | 3 | 3 | 1 | 3 | 0 | 0 | 0 | 0 | 0 | 0 |
| Rhodniini (4) vs all | OG0011597 | | none | | | | unannotated | 9 | 0 | 0 | 0 | 3 | 1 | 3 | 2 | 0 | 0 | 0 | 0 | 0 | 0 |
| Rhodniini (4) vs all | OG0011601 | | none | | | | unannotated | 9 | 0 | 0 | 0 | 6 | 1 | 1 | 1 | 0 | 0 | 0 | 0 | 0 | 0 |
| Rhodniini (4) vs all | OG0011603 | | none | | | | unannotated | 9 | 0 | 0 | 0 | 1 | 1 | 6 | 1 | 0 | 0 | 0 | 0 | 0 | 0 |
| Rhodniini (4) vs all | OG0011605 | | none | | | | unannotated | 9 | 0 | 0 | 0 | 2 | 4 | 2 | 1 | 0 | 0 | 0 | 0 | 0 | 0 |
| Rhodniini (4) vs all | OG0011606 | | none | | | | unannotated | 9 | 0 | 0 | 0 | 1 | 3 | 2 | 3 | 0 | 0 | 0 | 0 | 0 | 0 |
| Rhodniini (4) vs all | OG0011608 | LEDGF domain family | Pfam (GA) | | LEDGF | | unannotated | 9 | 0 | 0 | 0 | 2 | 2 | 3 | 2 | 0 | 0 | 0 | 0 | 0 | 0 |
| Rhodniini (4) vs all | OG0011611 | | none | | | | unannotated | 9 | 0 | 0 | 0 | 2 | 3 | 3 | 1 | 0 | 0 | 0 | 0 | 0 | 0 |
| Rhodniini (4) vs all | OG0011616 | | none | | | | unannotated | 9 | 0 | 0 | 0 | 2 | 4 | 1 | 2 | 0 | 0 | 0 | 0 | 0 | 0 |
| Rhodniini (4) vs all | OG0011619 | | none | | | | unannotated | 9 | 0 | 0 | 0 | 3 | 4 | 1 | 1 | 0 | 0 | 0 | 0 | 0 | 0 |
| Rhodniini (4) vs all | OG0011623 | | none | | | | unannotated | 9 | 0 | 0 | 0 | 2 | 4 | 2 | 1 | 0 | 0 | 0 | 0 | 0 | 0 |
| Rhodniini (4) vs all | OG0011953 | | none | | | | unannotated | 8 | 0 | 0 | 0 | 4 | 1 | 2 | 1 | 0 | 0 | 0 | 0 | 0 | 0 |
| Rhodniini (4) vs all | OG0011956 | | none | | | | unannotated | 8 | 0 | 0 | 0 | 5 | 1 | 1 | 1 | 0 | 0 | 0 | 0 | 0 | 0 |
| Rhodniini (4) vs all | OG0011957 | | none | | | | unannotated | 8 | 0 | 0 | 0 | 3 | 1 | 3 | 1 | 0 | 0 | 0 | 0 | 0 | 0 |
| Rhodniini (4) vs all | OG0011960 | | none | | | | unannotated | 8 | 0 | 0 | 0 | 3 | 2 | 1 | 2 | 0 | 0 | 0 | 0 | 0 | 0 |
| Rhodniini (4) vs all | OG0011962 | | none | | | | unannotated | 8 | 0 | 0 | 0 | 2 | 3 | 1 | 2 | 0 | 0 | 0 | 0 | 0 | 0 |
| Rhodniini (4) vs all | OG0011963 | | none | | | | unannotated | 8 | 0 | 0 | 0 | 2 | 4 | 1 | 1 | 0 | 0 | 0 | 0 | 0 | 0 |

| | | | | | | | | | | | | | | | | | | | | |
|---|---|---|---|---|---|---|---|---|---|---|---|---|---|---|---|---|---|---|---|---|
| Rhodniini (4) vs all | OG0011966 | | none | | | unannotated | 8 | 0 | 0 | 0 | 3 | 1 | 2 | 2 | 0 | 0 | 0 | 0 | 0 | 0 |
| Rhodniini (4) vs all | OG0011981 | | none | | | unannotated | 8 | 0 | 0 | 0 | 1 | 3 | 2 | 2 | 0 | 0 | 0 | 0 | 0 | 0 |
| Rhodniini (4) vs all | OG0011982 | | none | | | unannotated | 8 | 0 | 0 | 0 | 1 | 3 | 2 | 2 | 0 | 0 | 0 | 0 | 0 | 0 |
| Rhodniini (4) vs all | OG0011987 | | none | | | unannotated | 8 | 0 | 0 | 0 | 1 | 2 | 2 | 3 | 0 | 0 | 0 | 0 | 0 | 0 |
| Rhodniini (4) vs all | OG0011988 | | none | | | unannotated | 8 | 0 | 0 | 0 | 1 | 4 | 2 | 1 | 0 | 0 | 0 | 0 | 0 | 0 |
| Rhodniini (4) vs all | OG0011989 | | none | | | unannotated | 8 | 0 | 0 | 0 | 2 | 1 | 2 | 3 | 0 | 0 | 0 | 0 | 0 | 0 |
| Rhodniini (4) vs all | OG0011990 | Ribosome quality control complex subunit NEMF | Swiss-Prot best hit | | Ribosome quality control complex subunit NEMF | unannotated | 8 | 0 | 0 | 0 | 2 | 2 | 2 | 2 | 0 | 0 | 0 | 0 | 0 | 0 |
| Rhodniini (4) vs all | OG0012348 | | none | | | unannotated | 7 | 0 | 0 | 0 | 2 | 2 | 1 | 2 | 0 | 0 | 0 | 0 | 0 | 0 |
| Rhodniini (4) vs all | OG0012355 | | none | | | unannotated | 7 | 0 | 0 | 0 | 1 | 2 | 1 | 3 | 0 | 0 | 0 | 0 | 0 | 0 |
| Rhodniini (4) vs all | OG0012361 | | none | | | unannotated | 7 | 0 | 0 | 0 | 2 | 2 | 2 | 1 | 0 | 0 | 0 | 0 | 0 | 0 |
| Rhodniini (4) vs all | OG0012362 | | none | | | unannotated | 7 | 0 | 0 | 0 | 2 | 2 | 2 | 1 | 0 | 0 | 0 | 0 | 0 | 0 |
| Rhodniini (4) vs all | OG0012375 | | none | | | unannotated | 7 | 0 | 0 | 0 | 2 | 1 | 1 | 3 | 0 | 0 | 0 | 0 | 0 | 0 |
| Rhodniini (4) vs all | OG0012382 | | none | | | unannotated | 7 | 0 | 0 | 0 | 1 | 3 | 1 | 2 | 0 | 0 | 0 | 0 | 0 | 0 |
| Rhodniini (4) vs all | OG0012383 | | none | | | unannotated | 7 | 0 | 0 | 0 | 2 | 2 | 1 | 2 | 0 | 0 | 0 | 0 | 0 | 0 |
| Rhodniini (4) vs all | OG0012396 | | none | | | unannotated | 7 | 0 | 0 | 0 | 1 | 3 | 1 | 2 | 0 | 0 | 0 | 0 | 0 | 0 |
| Rhodniini (4) vs all | OG0012400 | | none | | | unannotated | 7 | 0 | 0 | 0 | 1 | 4 | 1 | 1 | 0 | 0 | 0 | 0 | 0 | 0 |
| Rhodniini (4) vs all | OG0012407 | | none | | | unannotated | 7 | 0 | 0 | 0 | 1 | 2 | 3 | 1 | 0 | 0 | 0 | 0 | 0 | 0 |
| Rhodniini (4) vs all | OG0012412 | MBF2 domain family | Pfam (GA) | MBF2 | | unannotated | 7 | 0 | 0 | 0 | 1 | 2 | 2 | 2 | 0 | 0 | 0 | 0 | 0 | 0 |
| Rhodniini (4) vs all | OG0012730 | | none | | | unannotated | 6 | 0 | 0 | 0 | 1 | 1 | 1 | 3 | 0 | 0 | 0 | 0 | 0 | 0 |
| Rhodniini (4) vs all | OG0012731 | | none | | | unannotated | 6 | 0 | 0 | 0 | 2 | 1 | 2 | 1 | 0 | 0 | 0 | 0 | 0 | 0 |
| Rhodniini (4) vs all | OG0012737 | Nitrophorin domain family | Pfam (GA) | Nitrophorin | Biogenic amine-binding protein | unannotated | 6 | 0 | 0 | 0 | 1 | 1 | 1 | 3 | 0 | 0 | 0 | 0 | 0 | 0 |
| Rhodniini (4) vs all | OG0012740 | | none | | | unannotated | 6 | 0 | 0 | 0 | 2 | 1 | 1 | 2 | 0 | 0 | 0 | 0 | 0 | 0 |
| Rhodniini (4) vs all | OG0012749 | | none | | | unannotated | 6 | 0 | 0 | 0 | 1 | 2 | 1 | 2 | 0 | 0 | 0 | 0 | 0 | 0 |
| Rhodniini (4) vs all | OG0012750 | Nitrophorin domain family | Pfam (GA) | Nitrophorin | Biogenic amine-binding protein | unannotated | 6 | 0 | 0 | 0 | 1 | 2 | 1 | 2 | 0 | 0 | 0 | 0 | 0 | 0 |
| Rhodniini (4) vs all | OG0012755 | | none | | | unannotated | 6 | 0 | 0 | 0 | 2 | 2 | 1 | 1 | 0 | 0 | 0 | 0 | 0 | 0 |
| Rhodniini (4) vs all | OG0012771 | | none | | | unannotated | 6 | 0 | 0 | 0 | 3 | 1 | 1 | 1 | 0 | 0 | 0 | 0 | 0 | 0 |
| Rhodniini (4) vs all | OG0012772 | | none | | | unannotated | 6 | 0 | 0 | 0 | 1 | 1 | 2 | 2 | 0 | 0 | 0 | 0 | 0 | 0 |
| Rhodniini (4) vs all | OG0012775 | | none | | | unannotated | 6 | 0 | 0 | 0 | 2 | 2 | 1 | 1 | 0 | 0 | 0 | 0 | 0 | 0 |
| Rhodniini (4) vs all | OG0012786 | Grp7_allergen domain family | Pfam (GA) | Grp7_allergen | | unannotated | 6 | 0 | 0 | 0 | 1 | 2 | 2 | 1 | 0 | 0 | 0 | 0 | 0 | 0 |
| Rhodniini (4) vs all | OG0012792 | | none | | | unannotated | 6 | 0 | 0 | 0 | 3 | 1 | 1 | 1 | 0 | 0 | 0 | 0 | 0 | 0 |
| Rhodniini (4) vs all | OG0012799 | | none | | | unannotated | 6 | 0 | 0 | 0 | 1 | 1 | 2 | 2 | 0 | 0 | 0 | 0 | 0 | 0 |
| Rhodniini (4) vs all | OG0012801 | | none | | | unannotated | 6 | 0 | 0 | 0 | 3 | 1 | 1 | 1 | 0 | 0 | 0 | 0 | 0 | 0 |
| Rhodniini (4) vs all | OG0012813 | CUB domain family | Pfam (GA) | CUB | Venom CUB domain-containing protein 2 | unannotated | 6 | 0 | 0 | 0 | 1 | 2 | 1 | 2 | 0 | 0 | 0 | 0 | 0 | 0 |
| Rhodniini (4) vs all | OG0012819 | | none | | | unannotated | 6 | 0 | 0 | 0 | 1 | 1 | 3 | 1 | 0 | 0 | 0 | 0 | 0 | 0 |
| Rhodniini (4) vs all | OG0012840 | | none | | | unannotated | 6 | 0 | 0 | 0 | 1 | 1 | 1 | 3 | 0 | 0 | 0 | 0 | 0 | 0 |
| Rhodniini (4) vs all | OG0013164 | | none | | | unannotated | 5 | 0 | 0 | 0 | 1 | 1 | 1 | 2 | 0 | 0 | 0 | 0 | 0 | 0 |
| Rhodniini (4) vs all | OG0013167 | | none | | | unannotated | 5 | 0 | 0 | 0 | 1 | 1 | 2 | 1 | 0 | 0 | 0 | 0 | 0 | 0 |
| Rhodniini (4) vs all | OG0013174 | | none | | | unannotated | 5 | 0 | 0 | 0 | 2 | 1 | 1 | 1 | 0 | 0 | 0 | 0 | 0 | 0 |
| Rhodniini (4) vs all | OG0013175 | | none | | | unannotated | 5 | 0 | 0 | 0 | 1 | 2 | 1 | 1 | 0 | 0 | 0 | 0 | 0 | 0 |
| Rhodniini (4) vs all | OG0013185 | | none | | | unannotated | 5 | 0 | 0 | 0 | 1 | 1 | 2 | 1 | 0 | 0 | 0 | 0 | 0 | 0 |
| Rhodniini (4) vs all | OG0013188 | | none | | | unannotated | 5 | 0 | 0 | 0 | 1 | 1 | 2 | 1 | 0 | 0 | 0 | 0 | 0 | 0 |
| Rhodniini (4) vs all | OG0013190 | | none | | | unannotated | 5 | 0 | 0 | 0 | 1 | 2 | 1 | 1 | 0 | 0 | 0 | 0 | 0 | 0 |
| Rhodniini (4) vs all | OG0013203 | | none | | | unannotated | 5 | 0 | 0 | 0 | 1 | 2 | 1 | 1 | 0 | 0 | 0 | 0 | 0 | 0 |
| Rhodniini (4) vs all | OG0013210 | | none | | | unannotated | 5 | 0 | 0 | 0 | 1 | 1 | 2 | 1 | 0 | 0 | 0 | 0 | 0 | 0 |
| Rhodniini (4) vs all | OG0013219 | | none | | | unannotated | 5 | 0 | 0 | 0 | 1 | 1 | 1 | 2 | 0 | 0 | 0 | 0 | 0 | 0 |
| Rhodniini (4) vs all | OG0013220 | | none | | | unannotated | 5 | 0 | 0 | 0 | 2 | 1 | 1 | 1 | 0 | 0 | 0 | 0 | 0 | 0 |
| Rhodniini (4) vs all | OG0013224 | | none | | | unannotated | 5 | 0 | 0 | 0 | 1 | 1 | 1 | 2 | 0 | 0 | 0 | 0 | 0 | 0 |
| Rhodniini (4) vs all | OG0013225 | | none | | | unannotated | 5 | 0 | 0 | 0 | 2 | 1 | 1 | 1 | 0 | 0 | 0 | 0 | 0 | 0 |
| Rhodniini (4) vs all | OG0013226 | MBF2 domain family | Pfam (GA) | MBF2 | | unannotated | 5 | 0 | 0 | 0 | 1 | 1 | 2 | 1 | 0 | 0 | 0 | 0 | 0 | 0 |
| Rhodniini (4) vs all | OG0013242 | Grp7_allergen domain family | Pfam (GA) | Grp7_allergen | | unannotated | 5 | 0 | 0 | 0 | 2 | 1 | 1 | 1 | 0 | 0 | 0 | 0 | 0 | 0 |
| Rhodniini (4) vs all | OG0013249 | | none | | | unannotated | 5 | 0 | 0 | 0 | 1 | 1 | 2 | 1 | 0 | 0 | 0 | 0 | 0 | 0 |
| Rhodniini (4) vs all | OG0013255 | | none | | | unannotated | 5 | 0 | 0 | 0 | 2 | 1 | 1 | 1 | 0 | 0 | 0 | 0 | 0 | 0 |
| Rhodniini (4) vs all | OG0013261 | | none | | | unannotated | 5 | 0 | 0 | 0 | 1 | 1 | 2 | 1 | 0 | 0 | 0 | 0 | 0 | 0 |
| Rhodniini (4) vs all | OG0013279 | | none | | | unannotated | 5 | 0 | 0 | 0 | 1 | 1 | 2 | 1 | 0 | 0 | 0 | 0 | 0 | 0 |
| Rhodniini (4) vs all | OG0013283 | | none | | | unannotated | 5 | 0 | 0 | 0 | 1 | 2 | 1 | 1 | 0 | 0 | 0 | 0 | 0 | 0 |
| Rhodniini (4) vs all | OG0013293 | | none | | | unannotated | 5 | 0 | 0 | 0 | 1 | 1 | 1 | 2 | 0 | 0 | 0 | 0 | 0 | 0 |
| Rhodniini (4) vs all | OG0013317 | zf-C2H2_16 domain family | Pfam (GA) | zf-C2H2_16 | Zinc finger protein 271 | unannotated | 5 | 0 | 0 | 0 | 1 | 1 | 2 | 1 | 0 | 0 | 0 | 0 | 0 | 0 |
| Rhodniini (4) vs all | OG0013318 | zf-H2C2_5 domain family | Pfam (GA) | zf-H2C2_5 | Zinc finger protein 271 | unannotated | 5 | 0 | 0 | 0 | 2 | 1 | 1 | 1 | 0 | 0 | 0 | 0 | 0 | 0 |
| Rhodniini (4) vs all | OG0013320 | zf-C2H2_16 domain family | Pfam (GA) | zf-C2H2_16 | Zinc finger protein 624 | unannotated | 5 | 0 | 0 | 0 | 2 | 1 | 1 | 1 | 0 | 0 | 0 | 0 | 0 | 0 |
| Rhodniini (4) vs all | OG0013740 | | none | | | unannotated | 4 | 0 | 0 | 0 | 1 | 1 | 1 | 1 | 0 | 0 | 0 | 0 | 0 | 0 |
| Rhodniini (4) vs all | OG0013741 | MAGE-like protein 2 | Swiss-Prot best hit | | MAGE-like protein 2 | unannotated | 4 | 0 | 0 | 0 | 1 | 1 | 1 | 1 | 0 | 0 | 0 | 0 | 0 | 0 |
| Rhodniini (4) vs all | OG0013745 | | none | | | unannotated | 4 | 0 | 0 | 0 | 1 | 1 | 1 | 1 | 0 | 0 | 0 | 0 | 0 | 0 |
| Rhodniini (4) vs all | OG0013747 | | none | | | unannotated | 4 | 0 | 0 | 0 | 1 | 1 | 1 | 1 | 0 | 0 | 0 | 0 | 0 | 0 |
| Rhodniini (4) vs all | OG0013749 | | none | | | unannotated | 4 | 0 | 0 | 0 | 1 | 1 | 1 | 1 | 0 | 0 | 0 | 0 | 0 | 0 |
| Rhodniini (4) vs all | OG0013753 | | none | | | unannotated | 4 | 0 | 0 | 0 | 1 | 1 | 1 | 1 | 0 | 0 | 0 | 0 | 0 | 0 |
| Rhodniini (4) vs all | OG0013757 | | none | | | unannotated | 4 | 0 | 0 | 0 | 1 | 1 | 1 | 1 | 0 | 0 | 0 | 0 | 0 | 0 |
| Rhodniini (4) vs all | OG0013762 | | none | | | unannotated | 4 | 0 | 0 | 0 | 1 | 1 | 1 | 1 | 0 | 0 | 0 | 0 | 0 | 0 |
| Rhodniini (4) vs all | OG0013763 | | none | | | unannotated | 4 | 0 | 0 | 0 | 1 | 1 | 1 | 1 | 0 | 0 | 0 | 0 | 0 | 0 |
| Rhodniini (4) vs all | OG0013765 | | none | | | unannotated | 4 | 0 | 0 | 0 | 1 | 1 | 1 | 1 | 0 | 0 | 0 | 0 | 0 | 0 |
| Rhodniini (4) vs all | OG0013767 | | none | | | unannotated | 4 | 0 | 0 | 0 | 1 | 1 | 1 | 1 | 0 | 0 | 0 | 0 | 0 | 0 |
| Rhodniini (4) vs all | OG0013772 | Chromo_shadow domain family | Pfam (GA) | Chromo_shadow | | unannotated | 4 | 0 | 0 | 0 | 1 | 1 | 1 | 1 | 0 | 0 | 0 | 0 | 0 | 0 |
| Rhodniini (4) vs all | OG0013773 | | none | | | unannotated | 4 | 0 | 0 | 0 | 1 | 1 | 1 | 1 | 0 | 0 | 0 | 0 | 0 | 0 |
| Rhodniini (4) vs all | OG0013774 | | none | | | unannotated | 4 | 0 | 0 | 0 | 1 | 1 | 1 | 1 | 0 | 0 | 0 | 0 | 0 | 0 |
| Rhodniini (4) vs all | OG0013778 | | none | | | unannotated | 4 | 0 | 0 | 0 | 1 | 1 | 1 | 1 | 0 | 0 | 0 | 0 | 0 | 0 |
| Rhodniini (4) vs all | OG0013780 | | none | | | unannotated | 4 | 0 | 0 | 0 | 1 | 1 | 1 | 1 | 0 | 0 | 0 | 0 | 0 | 0 |
| Rhodniini (4) vs all | OG0013781 | | none | | | unannotated | 4 | 0 | 0 | 0 | 1 | 1 | 1 | 1 | 0 | 0 | 0 | 0 | 0 | 0 |
| Rhodniini (4) vs all | OG0013782 | | none | | | unannotated | 4 | 0 | 0 | 0 | 1 | 1 | 1 | 1 | 0 | 0 | 0 | 0 | 0 | 0 |
| Rhodniini (4) vs all | OG0013783 | | none | | | unannotated | 4 | 0 | 0 | 0 | 1 | 1 | 1 | 1 | 0 | 0 | 0 | 0 | 0 | 0 |
| Rhodniini (4) vs all | OG0013785 | | none | | | unannotated | 4 | 0 | 0 | 0 | 1 | 1 | 1 | 1 | 0 | 0 | 0 | 0 | 0 | 0 |
| Rhodniini (4) vs all | OG0013788 | | none | | | unannotated | 4 | 0 | 0 | 0 | 1 | 1 | 1 | 1 | 0 | 0 | 0 | 0 | 0 | 0 |
| Rhodniini (4) vs all | OG0013789 | | none | | | unannotated | 4 | 0 | 0 | 0 | 1 | 1 | 1 | 1 | 0 | 0 | 0 | 0 | 0 | 0 |
| Rhodniini (4) vs all | OG0013791 | | none | | | unannotated | 4 | 0 | 0 | 0 | 1 | 1 | 1 | 1 | 0 | 0 | 0 | 0 | 0 | 0 |
| Rhodniini (4) vs all | OG0013793 | | none | | | unannotated | 4 | 0 | 0 | 0 | 1 | 1 | 1 | 1 | 0 | 0 | 0 | 0 | 0 | 0 |
| Rhodniini (4) vs all | OG0013794 | | none | | | unannotated | 4 | 0 | 0 | 0 | 1 | 1 | 1 | 1 | 0 | 0 | 0 | 0 | 0 | 0 |
| Rhodniini (4) vs all | OG0013797 | SEP domain family | Pfam (GA) | SEP | NSFL1 cofactor p47 | unannotated | 4 | 0 | 0 | 0 | 1 | 1 | 1 | 1 | 0 | 0 | 0 | 0 | 0 | 0 |
| Rhodniini (4) vs all | OG0013801 | | none | | | unannotated | 4 | 0 | 0 | 0 | 1 | 1 | 1 | 1 | 0 | 0 | 0 | 0 | 0 | 0 |
| Rhodniini (4) vs all | OG0013803 | | none | | | unannotated | 4 | 0 | 0 | 0 | 1 | 1 | 1 | 1 | 0 | 0 | 0 | 0 | 0 | 0 |
| Rhodniini (4) vs all | OG0013806 | | none | | | unannotated | 4 | 0 | 0 | 0 | 1 | 1 | 1 | 1 | 0 | 0 | 0 | 0 | 0 | 0 |
| Rhodniini (4) vs all | OG0013808 | | none | | | unannotated | 4 | 0 | 0 | 0 | 1 | 1 | 1 | 1 | 0 | 0 | 0 | 0 | 0 | 0 |
| Rhodniini (4) vs all | OG0013809 | | none | | | unannotated | 4 | 0 | 0 | 0 | 1 | 1 | 1 | 1 | 0 | 0 | 0 | 0 | 0 | 0 |
| Rhodniini (4) vs all | OG0013810 | | none | | | unannotated | 4 | 0 | 0 | 0 | 1 | 1 | 1 | 1 | 0 | 0 | 0 | 0 | 0 | 0 |
| Rhodniini (4) vs all | OG0013818 | | none | | | unannotated | 4 | 0 | 0 | 0 | 1 | 1 | 1 | 1 | 0 | 0 | 0 | 0 | 0 | 0 |
| Rhodniini (4) vs all | OG0013819 | | none | | | unannotated | 4 | 0 | 0 | 0 | 1 | 1 | 1 | 1 | 0 | 0 | 0 | 0 | 0 | 0 |
| Rhodniini (4) vs all | OG0013821 | | none | | | unannotated | 4 | 0 | 0 | 0 | 1 | 1 | 1 | 1 | 0 | 0 | 0 | 0 | 0 | 0 |
| Rhodniini (4) vs all | OG0013824 | | none | | | unannotated | 4 | 0 | 0 | 0 | 1 | 1 | 1 | 1 | 0 | 0 | 0 | 0 | 0 | 0 |
| Rhodniini (4) vs all | OG0013825 | | none | | | unannotated | 4 | 0 | 0 | 0 | 1 | 1 | 1 | 1 | 0 | 0 | 0 | 0 | 0 | 0 |
| Rhodniini (4) vs all | OG0013827 | | none | | | unannotated | 4 | 0 | 0 | 0 | 1 | 1 | 1 | 1 | 0 | 0 | 0 | 0 | 0 | 0 |
| Rhodniini (4) vs all | OG0013828 | | none | | | unannotated | 4 | 0 | 0 | 0 | 1 | 1 | 1 | 1 | 0 | 0 | 0 | 0 | 0 | 0 |
| Rhodniini (4) vs all | OG0013829 | | none | | | unannotated | 4 | 0 | 0 | 0 | 1 | 1 | 1 | 1 | 0 | 0 | 0 | 0 | 0 | 0 |
| Rhodniini (4) vs all | OG0013831 | | none | | | unannotated | 4 | 0 | 0 | 0 | 1 | 1 | 1 | 1 | 0 | 0 | 0 | 0 | 0 | 0 |
| Rhodniini (4) vs all | OG0013833 | | none | | | unannotated | 4 | 0 | 0 | 0 | 1 | 1 | 1 | 1 | 0 | 0 | 0 | 0 | 0 | 0 |
| Rhodniini (4) vs all | OG0013837 | | none | | | unannotated | 4 | 0 | 0 | 0 | 1 | 1 | 1 | 1 | 0 | 0 | 0 | 0 | 0 | 0 |
| Rhodniini (4) vs all | OG0013838 | | none | | | unannotated | 4 | 0 | 0 | 0 | 1 | 1 | 1 | 1 | 0 | 0 | 0 | 0 | 0 | 0 |
| Rhodniini (4) vs all | OG0013839 | | none | | | unannotated | 4 | 0 | 0 | 0 | 1 | 1 | 1 | 1 | 0 | 0 | 0 | 0 | 0 | 0 |
| Rhodniini (4) vs all | OG0013840 | | none | | | unannotated | 4 | 0 | 0 | 0 | 1 | 1 | 1 | 1 | 0 | 0 | 0 | 0 | 0 | 0 |
| Rhodniini (4) vs all | OG0013841 | | none | | | unannotated | 4 | 0 | 0 | 0 | 1 | 1 | 1 | 1 | 0 | 0 | 0 | 0 | 0 | 0 |
| Rhodniini (4) vs all | OG0013842 | | none | | | unannotated | 4 | 0 | 0 | 0 | 1 | 1 | 1 | 1 | 0 | 0 | 0 | 0 | 0 | 0 |
| Rhodniini (4) vs all | OG0013843 | | none | | | unannotated | 4 | 0 | 0 | 0 | 1 | 1 | 1 | 1 | 0 | 0 | 0 | 0 | 0 | 0 |
| Rhodniini (4) vs all | OG0013844 | | none | | | unannotated | 4 | 0 | 0 | 0 | 1 | 1 | 1 | 1 | 0 | 0 | 0 | 0 | 0 | 0 |

| | | | | | | | | | | | | | | | | | | | | | |
|---|---|---|---|---|---|---|---|---|---|---|---|---|---|---|---|---|---|---|---|---|---|
| Rhodniini (4) vs all | OG0013848 | FKBP_C domain family | Pfam (GA) | | FKBP_C | | unannotated | 4 | 0 | 0 | 0 | 1 | 1 | 1 | 1 | 0 | 0 | 0 | 0 | 0 | 0 |
| Rhodniini (4) vs all | OG0013849 | | none | | | | unannotated | 4 | 0 | 0 | 0 | 1 | 1 | 1 | 1 | 0 | 0 | 0 | 0 | 0 | 0 |
| Rhodniini (4) vs all | OG0013856 | | none | | | | unannotated | 4 | 0 | 0 | 0 | 1 | 1 | 1 | 1 | 0 | 0 | 0 | 0 | 0 | 0 |
| Rhodniini (4) vs all | OG0013857 | | none | | | | unannotated | 4 | 0 | 0 | 0 | 1 | 1 | 1 | 1 | 0 | 0 | 0 | 0 | 0 | 0 |
| Rhodniini (4) vs all | OG0013858 | | none | | | | unannotated | 4 | 0 | 0 | 0 | 1 | 1 | 1 | 1 | 0 | 0 | 0 | 0 | 0 | 0 |
| Rhodniini (4) vs all | OG0013859 | | none | | | | unannotated | 4 | 0 | 0 | 0 | 1 | 1 | 1 | 1 | 0 | 0 | 0 | 0 | 0 | 0 |
| Rhodniini (4) vs all | OG0013860 | | none | | | | unannotated | 4 | 0 | 0 | 0 | 1 | 1 | 1 | 1 | 0 | 0 | 0 | 0 | 0 | 0 |
| Rhodniini (4) vs all | OG0013861 | | none | | | | unannotated | 4 | 0 | 0 | 0 | 1 | 1 | 1 | 1 | 0 | 0 | 0 | 0 | 0 | 0 |
| Rhodniini (4) vs all | OG0013862 | zf-C2H2_16 domain family | Pfam (GA) | | zf-C2H2_16 | Zinc finger protein 677 | unannotated | 4 | 0 | 0 | 0 | 1 | 1 | 1 | 1 | 0 | 0 | 0 | 0 | 0 | 0 |
| Rhodniini (4) vs all | OG0013863 | | none | | | | unannotated | 4 | 0 | 0 | 0 | 1 | 1 | 1 | 1 | 0 | 0 | 0 | 0 | 0 | 0 |
| Rhodniini (4) vs all | OG0013865 | | none | | | | unannotated | 4 | 0 | 0 | 0 | 1 | 1 | 1 | 1 | 0 | 0 | 0 | 0 | 0 | 0 |
| Rhodniini (4) vs all | OG0013868 | | none | | | | unannotated | 4 | 0 | 0 | 0 | 1 | 1 | 1 | 1 | 0 | 0 | 0 | 0 | 0 | 0 |
| Rhodniini (4) vs all | OG0013869 | | none | | | | unannotated | 4 | 0 | 0 | 0 | 1 | 1 | 1 | 1 | 0 | 0 | 0 | 0 | 0 | 0 |
| Rhodniini (4) vs all | OG0013870 | | none | | | | unannotated | 4 | 0 | 0 | 0 | 1 | 1 | 1 | 1 | 0 | 0 | 0 | 0 | 0 | 0 |
| Rhodniini (4) vs all | OG0013871 | | none | | | | unannotated | 4 | 0 | 0 | 0 | 1 | 1 | 1 | 1 | 0 | 0 | 0 | 0 | 0 | 0 |
| Rhodniini (4) vs all | OG0013874 | | none | | | | unannotated | 4 | 0 | 0 | 0 | 1 | 1 | 1 | 1 | 0 | 0 | 0 | 0 | 0 | 0 |
| Rhodniini (4) vs all | OG0013880 | | none | | | | unannotated | 4 | 0 | 0 | 0 | 1 | 1 | 1 | 1 | 0 | 0 | 0 | 0 | 0 | 0 |
| Rhodniini (4) vs all | OG0013881 | | none | | | | unannotated | 4 | 0 | 0 | 0 | 1 | 1 | 1 | 1 | 0 | 0 | 0 | 0 | 0 | 0 |
| Rhodniini (4) vs all | OG0013882 | | none | | | | unannotated | 4 | 0 | 0 | 0 | 1 | 1 | 1 | 1 | 0 | 0 | 0 | 0 | 0 | 0 |
| Rhodniini (4) vs all | OG0013885 | | none | | | | unannotated | 4 | 0 | 0 | 0 | 1 | 1 | 1 | 1 | 0 | 0 | 0 | 0 | 0 | 0 |
| Rhodniini (4) vs all | OG0013887 | | none | | | | unannotated | 4 | 0 | 0 | 0 | 1 | 1 | 1 | 1 | 0 | 0 | 0 | 0 | 0 | 0 |
| Rhodniini (4) vs all | OG0013888 | | none | | | | unannotated | 4 | 0 | 0 | 0 | 1 | 1 | 1 | 1 | 0 | 0 | 0 | 0 | 0 | 0 |
| Rhodniini (4) vs all | OG0013889 | | none | | | | unannotated | 4 | 0 | 0 | 0 | 1 | 1 | 1 | 1 | 0 | 0 | 0 | 0 | 0 | 0 |
| Rhodniini (4) vs all | OG0013892 | S-antigen protein | Swiss-Prot best hit | | | S-antigen protein | unannotated | 4 | 0 | 0 | 0 | 1 | 1 | 1 | 1 | 0 | 0 | 0 | 0 | 0 | 0 |
| Rhodniini (4) vs all | OG0013895 | | none | | | | unannotated | 4 | 0 | 0 | 0 | 1 | 1 | 1 | 1 | 0 | 0 | 0 | 0 | 0 | 0 |
| Rhodniini (4) vs all | OG0013896 | | none | | | | unannotated | 4 | 0 | 0 | 0 | 1 | 1 | 1 | 1 | 0 | 0 | 0 | 0 | 0 | 0 |
| Rhodniini (4) vs all | OG0013897 | | none | | | | unannotated | 4 | 0 | 0 | 0 | 1 | 1 | 1 | 1 | 0 | 0 | 0 | 0 | 0 | 0 |
| Rhodniini (4) vs all | OG0013898 | | none | | | | unannotated | 4 | 0 | 0 | 0 | 1 | 1 | 1 | 1 | 0 | 0 | 0 | 0 | 0 | 0 |
| Rhodniini (4) vs all | OG0013900 | | none | | | | unannotated | 4 | 0 | 0 | 0 | 1 | 1 | 1 | 1 | 0 | 0 | 0 | 0 | 0 | 0 |
| Rhodniini (4) vs all | OG0013901 | CBM_14 domain family | Pfam (GA) | | CBM_14 | U-scoloptoxin(01)-Tl1a | unannotated | 4 | 0 | 0 | 0 | 1 | 1 | 1 | 1 | 0 | 0 | 0 | 0 | 0 | 0 |
| Rhodniini (4) vs all | OG0013905 | | none | | | | unannotated | 4 | 0 | 0 | 0 | 1 | 1 | 1 | 1 | 0 | 0 | 0 | 0 | 0 | 0 |
| Rhodniini (4) vs all | OG0013907 | | none | | | | unannotated | 4 | 0 | 0 | 0 | 1 | 1 | 1 | 1 | 0 | 0 | 0 | 0 | 0 | 0 |
| Rhodniini (4) vs all | OG0013908 | | none | | | | unannotated | 4 | 0 | 0 | 0 | 1 | 1 | 1 | 1 | 0 | 0 | 0 | 0 | 0 | 0 |
| Rhodniini (4) vs all | OG0013912 | | none | | | | unannotated | 4 | 0 | 0 | 0 | 1 | 1 | 1 | 1 | 0 | 0 | 0 | 0 | 0 | 0 |
| Rhodniini (4) vs all | OG0013913 | Zonadhesin | Swiss-Prot best hit | | | Zonadhesin | unannotated | 4 | 0 | 0 | 0 | 1 | 1 | 1 | 1 | 0 | 0 | 0 | 0 | 0 | 0 |
| Rhodniini (4) vs all | OG0013914 | | none | | | | unannotated | 4 | 0 | 0 | 0 | 1 | 1 | 1 | 1 | 0 | 0 | 0 | 0 | 0 | 0 |
| Rhodniini (4) vs all | OG0013915 | | none | | | | unannotated | 4 | 0 | 0 | 0 | 1 | 1 | 1 | 1 | 0 | 0 | 0 | 0 | 0 | 0 |
| Rhodniini (4) vs all | OG0013916 | | none | | | | unannotated | 4 | 0 | 0 | 0 | 1 | 1 | 1 | 1 | 0 | 0 | 0 | 0 | 0 | 0 |
| Rhodniini (4) vs all | OG0013917 | | none | | | | unannotated | 4 | 0 | 0 | 0 | 1 | 1 | 1 | 1 | 0 | 0 | 0 | 0 | 0 | 0 |
| Rhodniini (4) vs all | OG0013919 | | none | | | | unannotated | 4 | 0 | 0 | 0 | 1 | 1 | 1 | 1 | 0 | 0 | 0 | 0 | 0 | 0 |
| Rhodniini (4) vs all | OG0013921 | | none | | | | unannotated | 4 | 0 | 0 | 0 | 1 | 1 | 1 | 1 | 0 | 0 | 0 | 0 | 0 | 0 |
| Rhodniini (4) vs all | OG0013922 | | none | | | | unannotated | 4 | 0 | 0 | 0 | 1 | 1 | 1 | 1 | 0 | 0 | 0 | 0 | 0 | 0 |
| Rhodniini (4) vs all | OG0013923 | | none | | | | unannotated | 4 | 0 | 0 | 0 | 1 | 1 | 1 | 1 | 0 | 0 | 0 | 0 | 0 | 0 |
| Rhodniini (4) vs all | OG0013926 | | none | | | | unannotated | 4 | 0 | 0 | 0 | 1 | 1 | 1 | 1 | 0 | 0 | 0 | 0 | 0 | 0 |
| Rhodniini (4) vs all | OG0013927 | | none | | | | unannotated | 4 | 0 | 0 | 0 | 1 | 1 | 1 | 1 | 0 | 0 | 0 | 0 | 0 | 0 |
| Rhodniini (4) vs all | OG0013930 | | none | | | | unannotated | 4 | 0 | 0 | 0 | 1 | 1 | 1 | 1 | 0 | 0 | 0 | 0 | 0 | 0 |
| Rhodniini (4) vs all | OG0013931 | | none | | | | unannotated | 4 | 0 | 0 | 0 | 1 | 1 | 1 | 1 | 0 | 0 | 0 | 0 | 0 | 0 |
| Rhodniini (4) vs all | OG0013932 | | none | | | | unannotated | 4 | 0 | 0 | 0 | 1 | 1 | 1 | 1 | 0 | 0 | 0 | 0 | 0 | 0 |
| Rhodniini (4) vs all | OG0013934 | zf-C2H2 domain family | Pfam (GA) | | zf-C2H2 | Zinc finger protein 624 | unannotated | 4 | 0 | 0 | 0 | 1 | 1 | 1 | 1 | 0 | 0 | 0 | 0 | 0 | 0 |
| Rhodniini (4) vs all | OG0013935 | | none | | | | unannotated | 4 | 0 | 0 | 0 | 1 | 1 | 1 | 1 | 0 | 0 | 0 | 0 | 0 | 0 |
| Rhodniini (4) vs all | OG0013936 | | none | | | | unannotated | 4 | 0 | 0 | 0 | 1 | 1 | 1 | 1 | 0 | 0 | 0 | 0 | 0 | 0 |
| Rhodniini (4) vs all | OG0013937 | | none | | | | unannotated | 4 | 0 | 0 | 0 | 1 | 1 | 1 | 1 | 0 | 0 | 0 | 0 | 0 | 0 |
| Rhodniini (4) vs all | OG0013939 | | none | | | | unannotated | 4 | 0 | 0 | 0 | 1 | 1 | 1 | 1 | 0 | 0 | 0 | 0 | 0 | 0 |
| Rhodniini (4) vs all | OG0013942 | | none | | | | unannotated | 4 | 0 | 0 | 0 | 1 | 1 | 1 | 1 | 0 | 0 | 0 | 0 | 0 | 0 |
| Rhodniini (4) vs all | OG0013943 | | none | | | | unannotated | 4 | 0 | 0 | 0 | 1 | 1 | 1 | 1 | 0 | 0 | 0 | 0 | 0 | 0 |
| Rhodniini (4) vs all | OG0013945 | | none | | | | unannotated | 4 | 0 | 0 | 0 | 1 | 1 | 1 | 1 | 0 | 0 | 0 | 0 | 0 | 0 |
| Rhodniini (4) vs all | OG0013949 | | none | | | | unannotated | 4 | 0 | 0 | 0 | 1 | 1 | 1 | 1 | 0 | 0 | 0 | 0 | 0 | 0 |
| Rhodniini (4) vs all | OG0013950 | Ig_Cad99C_N domain family | Pfam (GA) | | Ig_Cad99C_N | Cadherin-99C | unannotated | 4 | 0 | 0 | 0 | 1 | 1 | 1 | 1 | 0 | 0 | 0 | 0 | 0 | 0 |
| Rhodniini (4) vs all | OG0013951 | | none | | | | unannotated | 4 | 0 | 0 | 0 | 1 | 1 | 1 | 1 | 0 | 0 | 0 | 0 | 0 | 0 |
| Rhodniini (4) vs all | OG0013952 | | none | | | | unannotated | 4 | 0 | 0 | 0 | 1 | 1 | 1 | 1 | 0 | 0 | 0 | 0 | 0 | 0 |
| Rhodniini (4) vs all | OG0013954 | | none | | | | unannotated | 4 | 0 | 0 | 0 | 1 | 1 | 1 | 1 | 0 | 0 | 0 | 0 | 0 | 0 |
| Rhodniini (4) vs all | OG0013955 | GoLoco domain family | Pfam (GA) | | GoLoco | | unannotated | 4 | 0 | 0 | 0 | 1 | 1 | 1 | 1 | 0 | 0 | 0 | 0 | 0 | 0 |
| Rhodniini (4) vs all | OG0013959 | | none | | | | unannotated | 4 | 0 | 0 | 0 | 1 | 1 | 1 | 1 | 0 | 0 | 0 | 0 | 0 | 0 |
| Rhodniini (4) vs all | OG0013960 | | none | | | | unannotated | 4 | 0 | 0 | 0 | 1 | 1 | 1 | 1 | 0 | 0 | 0 | 0 | 0 | 0 |
| Rhodniini (4) vs all | OG0013961 | | none | | | | unannotated | 4 | 0 | 0 | 0 | 1 | 1 | 1 | 1 | 0 | 0 | 0 | 0 | 0 | 0 |
| Rhodniini (4) vs all | OG0013962 | | none | | | | unannotated | 4 | 0 | 0 | 0 | 1 | 1 | 1 | 1 | 0 | 0 | 0 | 0 | 0 | 0 |
| Triatomini (6) vs all | OG0011111 | Cytochrome P-450 | eggNOG-mapper | Cytochrome P-450 | p450 | Cytochrome P450 4C1 | annotated | 10 | 0 | 0 | 0 | 0 | 0 | 0 | 0 | 1 | 4 | 2 | 1 | 1 | 1 |
| Triatomini (6) vs all | OG0012249 | Cathepsin propeptide inhibitor domain (I29) | eggNOG-mapper | Cathepsin propeptide inhibitor domain (I29) | Peptidase_C1 | Cathepsin L-like peptidase | annotated | 7 | 0 | 0 | 0 | 0 | 0 | 0 | 0 | 1 | 1 | 1 | 2 | 1 | 1 |
| Triatomini (6) vs all | OG0005493 | Endonuclease-reverse transcriptase | eggNOG-mapper | Endonuclease-reverse transcriptase | | | TE-like | 15 | 0 | 0 | 0 | 0 | 0 | 0 | 0 | 5 | 2 | 1 | 4 | 2 | 1 |
| Triatomini (6) vs all | OG0012236 | WD40_RLD domain family | Pfam (GA) | | WD40_RLD | RCC1 and BTB domain-containing protein 1 | unannotated | 7 | 0 | 0 | 0 | 0 | 0 | 0 | 0 | 1 | 1 | 2 | 1 | 1 | 1 |
| Triatomini (6) vs all | OG0012258 | DDE_Tnp_1_7 domain family | Pfam (GA) | | DDE_Tnp_1_7 | PiggyBac transposable element-derived protein 4 | unannotated | 7 | 0 | 0 | 0 | 0 | 0 | 0 | 0 | 1 | 1 | 2 | 1 | 1 | 1 |
| Triatomini (6) vs all | OG0012662 | | none | | | | unannotated | 6 | 0 | 0 | 0 | 0 | 0 | 0 | 0 | 1 | 1 | 1 | 1 | 1 | 1 |
| Belminus + Triatomini (7) vs all | OG0000788 | Zinc finger protein | eggNOG-mapper | Zinc finger protein | zf-C2H2_16 | | annotated | 26 | 0 | 0 | 1 | 0 | 0 | 0 | 0 | 2 | 7 | 11 | 3 | 1 | 1 |
| Belminus + Triatomini (7) vs all | OG0007298 | Lipase | eggNOG-mapper | Lipase | Lipase | Pancreatic lipase-related protein 2 | annotated | 13 | 0 | 0 | 2 | 0 | 0 | 0 | 0 | 1 | 3 | 1 | 2 | 2 | 2 |
| Belminus + Triatomini (7) vs all | OG0011272 | It is involved in the biological process described with protein phosphorylation | eggNOG-mapper | It is involved in the biological process described with protein phosphorylation | Pkinase | | annotated | 9 | 0 | 0 | 1 | 0 | 0 | 0 | 0 | 1 | 3 | 1 | 1 | 1 | 1 |
| Belminus + Triatomini (7) vs all | OG0011428 | MADF_DNA_bdg domain family | Pfam (GA) | | MADF_DNA_bdg | | unannotated | 9 | 0 | 0 | 2 | 0 | 0 | 0 | 0 | 1 | 1 | 2 | 1 | 1 | 1 |
| Belminus + Triatomini (7) vs all | OG0011483 | Chitin_bind_4 domain family | Pfam (GA) | | Chitin_bind_4 | Cuticle protein 19.8 | unannotated | 9 | 0 | 0 | 2 | 0 | 0 | 0 | 0 | 1 | 1 | 2 | 1 | 1 | 1 |
| Belminus + Rhodniini (5) vs all | OG0001459 | | none | | | | unannotated | 20 | 0 | 0 | 5 | 9 | 1 | 3 | 2 | 0 | 0 | 0 | 0 | 0 | 0 |
| Belminus + Rhodniini (5) vs all | OG0001794 | | none | | | | unannotated | 19 | 0 | 0 | 2 | 5 | 3 | 3 | 6 | 0 | 0 | 0 | 0 | 0 | 0 |
| Belminus + Rhodniini (5) vs all | OG0008697 | Triabin domain family | Pfam (GA) | | Triabin | | unannotated | 13 | 0 | 0 | 1 | 1 | 5 | 2 | 4 | 0 | 0 | 0 | 0 | 0 | 0 |
| Belminus + Rhodniini (5) vs all | OG0012558 | | none | | | | unannotated | 6 | 0 | 0 | 1 | 1 | 2 | 1 | 1 | 0 | 0 | 0 | 0 | 0 | 0 |
| Belminus + Rhodniini (5) vs all | OG0012941 | LLC1 domain family | Pfam (GA) | | LLC1 | | unannotated | 5 | 0 | 0 | 1 | 1 | 1 | 1 | 1 | 0 | 0 | 0 | 0 | 0 | 0 |
| Belminus + Rhodniini (5) vs all | OG0012984 | | none | | | | unannotated | 5 | 0 | 0 | 1 | 1 | 1 | 1 | 1 | 0 | 0 | 0 | 0 | 0 | 0 |
| Belminus + Rhodniini (5) vs all | OG0013014 | | none | | | | unannotated | 5 | 0 | 0 | 1 | 1 | 1 | 1 | 1 | 0 | 0 | 0 | 0 | 0 | 0 |
| Belminus + Rhodniini (5) vs all | OG0013024 | | none | | | | unannotated | 5 | 0 | 0 | 1 | 1 | 1 | 1 | 1 | 0 | 0 | 0 | 0 | 0 | 0 |

### Table_S6_dNdS

| orthogroup | protein | functional_group | annotation_method | annotation_basis | foreground | foreground_branches | LRT_statistic | P | q | n_BEB_sites_exported | BEB_sites_exported | also_significant_in |
| --- | --- | --- | --- | --- | --- | --- | --- | --- | --- | --- | --- | --- |
| OG0008257 | Homeodomain protein | Gene regulation & DNA metabolism | eggNOG-mapper | Homeodomain | Triatominae | whole clade (21 edges) | 27.437156 | 1.622830927e-07 | 0.000109054 | 3 | 130N (0.997); 131N (1.000); 132I (1.000) | Triatomini |
| OG0007422 | Cytochrome c1 | Mitochondria, redox & energy | eggNOG-mapper | Cytochrome C1 family | Rhodniini | whole clade (7 edges) | 128.868024 | 7.248106265e-30 | 4.87072741e-27 | 0 | | |
| OG0008064 | Profilin | Cytoskeleton & signalling | eggNOG-mapper | Binds to actin and affects the structure of the cytoskeleton. At high concentrations, profilin prevents the polymerization of actin, whereas it enhances it at low concentrations | Rhodniini | whole clade (7 edges) | 47.82019 | 4.67156347e-12 | 1.569645326e-09 | 0 | | |
| OG0008793 | WDR26 (CTLH complex subunit) | Cytoskeleton & signalling | eggNOG-mapper | C-terminal to LisH motif. | Rhodniini | whole clade (7 edges) | 41.870048 | 9.754547495e-11 | 2.185018639e-08 | 6 | 164V (0.995); 165D (0.990); 166H (0.991); 167R (0.984); 169S (1.000); 485D (0.972) | |
| OG0007782 | Lipase (class 3) | Lipid metabolism, nutrient signalling & translation | eggNOG-mapper | Lipase (class 3) | Rhodniini | whole clade (7 edges) | 39.405478 | 3.44329644e-10 | 5.784738018e-08 | 0 | | |
| OG0007511 | MFS transporter | Membrane transport & membrane proteins | eggNOG-mapper | MFS_1 like family | Rhodniini | whole clade (7 edges) | 27.889708 | 1.284310977e-07 | 1.726113954e-05 | 0 | | |
| OG0008507 | TM2-domain protein | Membrane transport & membrane proteins | eggNOG-mapper | TM2 domain | Rhodniini | whole clade (7 edges) | 26.20897 | 3.063959914e-07 | 3.431635104e-05 | 1 | 2A (0.999) | |
| OG0008699 | Mitochondrial carrier (SLC25A45-like) | Mitochondria, redox & energy | Pfam (GA) | Mito_carr; Swiss-Prot best hit: Methylated amino-acid transporter SLC25A45 | Rhodniini | whole clade (7 edges) | 23.523684 | 1.233855223e-06 | 0.00011845 | 0 | | Triatomini |
| OG0007373 | XK-related protein | Membrane transport & membrane proteins | eggNOG-mapper | XK-related protein | Rhodniini | whole clade (7 edges) | 19.124072 | 1.2249019e-05 | 0.001028918 | 0 | | |
| OG0007765 | PH-domain protein | Cytoskeleton & signalling | eggNOG-mapper | PH domain | Rhodniini | whole clade (7 edges) | 16.671696 | 4.443911377e-05 | 0.00331812 | 2 | 2K (1.000); 4E (0.997) | |
| OG0007822 | COQ2 (coenzyme Q biosynthesis) | Mitochondria, redox & energy | eggNOG-mapper | Catalyzes the prenylation of para-hydroxybenzoate (PHB) with an all-trans polyprenyl group. Mediates the second step in the final reaction sequence of coenzyme Q (CoQ) biosynthesis, which is the condensation of the polyisoprenoid side chain with PHB, generating the first membrane-bound Q intermediate | Rhodniini | whole clade (7 edges) | 15.660458 | 7.579230036e-05 | 0.005093243 | 1 | 255K (0.961) | |
| OG0007459 | DUF1676 protein | Uncharacterised | eggNOG-mapper | Protein of unknown function (DUF1676) | Rhodniini | whole clade (7 edges) | 14.034732 | 0.000179465 | 0.010963679 | 1 | 18N (0.998) | |
| OG0008234 | Heparan-sulfate 6-O-sulfotransferase | Secretory pathway & glycosylation | eggNOG-mapper | 6-O-sulfation enzyme which catalyzes the transfer of sulfate from 3'-phosphoadenosine 5'-phosphosulfate (PAPS) to position 6 of the N-sulfoglucosamine residue (GlcNS) of heparan sulfate | Rhodniini | whole clade (7 edges) | 12.35122 | 0.000440698 | 0.02467911 | 2 | 2E (0.999); 4K (0.970) | |
| OG0007761 | Rhomboid-family protein | Membrane transport & membrane proteins | eggNOG-mapper | Rhomboid family | Rhodniini | whole clade (7 edges) | 12.037192 | 0.000521495 | 0.026957265 | 2 | 110V (0.995); 111P (0.985) | |
| OG0008319 | Sprouty | Cytoskeleton & signalling | eggNOG-mapper | Sprouty protein (Spry) | Rhodniini | whole clade (7 edges) | 11.791058 | 0.000595159 | 0.028567633 | 0 | | |
| OG0007885 | COG2 (Golgi tethering complex) | Secretory pathway & glycosylation | eggNOG-mapper | COG (conserved oligomeric Golgi) complex component, COG2 | Triatomini | whole clade (11 edges) | 113.005272 | 2.152018862e-26 | 1.446156675e-23 | 1 | 385S (1.000) | Belminus |
| OG0008773 | GlcNAc-PI de-N-acetylase | Secretory pathway & glycosylation | eggNOG-mapper | GlcNAc-PI de-N-acetylase | Triatomini | whole clade (11 edges) | 97.508208 | 5.363348447e-23 | 1.802085078e-20 | 1 | 3Y (1.000) | |
| OG0008819 | BTB/Kelch protein | Cytoskeleton & signalling | eggNOG-mapper | BTB And C-terminal Kelch | Triatomini | whole clade (11 edges) | 64.866458 | 8.014984556e-16 | 1.795356541e-13 | 4 | 1M (0.999); 3T (0.971); 4D (0.982); 5W (0.994) | |
| OG0008429 | Peroxiredoxin (AhpC/TSA) | Mitochondria, redox & energy | eggNOG-mapper | AhpC/TSA family | Triatomini | whole clade (11 edges) | 45.154142 | 1.821201077e-11 | 3.05961781e-09 | 6 | 1M (0.999); 2Y (0.984); 3L (0.999); 4K (1.000); 5V (1.000); 6T (0.998) | |
| OG0007326 | Complex I subunit B14.5a | Mitochondria, redox & energy | eggNOG-mapper | NADH:ubiquinone oxidoreductase subunit B14.5a (Complex I-B14.5a) | Triatomini | whole clade (11 edges) | 43.403932 | 4.452924609e-11 | 5.984730674e-09 | 4 | 1E (1.000); 2I (1.000); 3R (1.000); 4S (1.000) | |
| OG0008149 | Acyl-CoA-binding protein | Lipid metabolism, nutrient signalling & translation | eggNOG-mapper | Acyl CoA binding protein | Triatomini | whole clade (11 edges) | 40.14082 | 2.362993131e-10 | 2.646552307e-08 | 1 | 1E (1.000) | |
| OG0008106 | DNA-binding protein | Gene regulation & DNA metabolism | eggNOG-mapper | DNA binding. It is involved in the biological process described with regulation of transcription, DNA-templated | Triatomini | whole clade (11 edges) | 36.97602 | 1.195910439e-09 | 1.148074021e-07 | 0 | | |
| OG0007366 | Sin1 (TORC2 subunit) | Lipid metabolism, nutrient signalling & translation | eggNOG-mapper | SAPK-interacting protein 1 (Sin1), middle CRIM domain | Triatomini | whole clade (11 edges) | 36.347704 | 1.650735605e-09 | 1.386617908e-07 | 1 | 98S (0.971) | |
| OG0008629 | Claudin-family protein (PMP-22/EMP) | Membrane transport & membrane proteins | eggNOG-mapper | PMP-22/EMP/MP20/Claudin family | Triatomini | whole clade (11 edges) | 34.87341 | 3.518534137e-09 | 2.627172156e-07 | 0 | | |
| OG0007949 | eIF4E | Lipid metabolism, nutrient signalling & translation | eggNOG-mapper | initiation factor 4E | Triatomini | whole clade (11 edges) | 29.08031 | 6.943914715e-08 | 4.666310689e-06 | 1 | 3L (0.988) | |
| OG0007609 | Odorant-receptor-family 7TM | Chemosensation & cilia | Pfam (GA) | 7tm_6; Swiss-Prot best hit: Odorant receptor 82a | Triatomini | whole clade (11 edges) | 23.638814 | 1.162195127e-06 | 7.099955687e-05 | 1 | 1W (0.999) | |
| OG0008380 | Actin-filament-binding protein | Cytoskeleton & signalling | eggNOG-mapper | actin filament binding | Triatomini | whole clade (11 edges) | 22.054122 | 2.650698471e-06 | 0.000148439 | 0 | | |
| OG0007707 | DUF4774 protein | Uncharacterised | eggNOG-mapper | Domain of unknown function (DUF4774) | Triatomini | whole clade (11 edges) | 19.044152 | 1.277285996e-05 | 0.000660259 | 1 | 2Y (1.000) | |
| OG0008257 | Homeodomain protein | Gene regulation & DNA metabolism | eggNOG-mapper | Homeodomain | Triatomini | whole clade (11 edges) | 15.214358 | 9.597096083e-05 | 0.00453151 | 2 | 131N (0.995); 132I (0.999) | Triatominae |
| OG0008699 | Mitochondrial carrier (SLC25A45-like) | Mitochondria, redox & energy | Pfam (GA) | Mito_carr; Swiss-Prot best hit: Methylated amino-acid transporter SLC25A45 | Triatomini | whole clade (11 edges) | 15.115122 | 0.00010115 | 0.00453151 | 0 | | Rhodniini |
| OG0008667 | Sodium:solute symporter | Membrane transport & membrane proteins | eggNOG-mapper | Sodium:solute symporter family | Triatomini | whole clade (11 edges) | 14.45887 | 0.000143254 | 0.006016652 | 1 | 12V (0.972) | |
| OG0008821 | Anticodon-binding-domain protein | Lipid metabolism, nutrient signalling & translation | eggNOG-mapper | Anticodon-binding domain | Triatomini | whole clade (11 edges) | 14.17156 | 0.000166874 | 0.006596424 | 4 | 166V (0.952); 167E (0.994); 168K (0.997); 169H (0.995) | |
| OG0007870 | Leucine-rich-repeat protein | Cytoskeleton & signalling | eggNOG-mapper | Leucine rich repeat | Triatomini | whole clade (11 edges) | 13.518734 | 0.000236194 | 0.008817898 | 1 | 1M (0.997) | |
| OG0008326 | CFAP45 homologue | Chemosensation & cilia | Pfam (GA) | TPH; Swiss-Prot best hit: Cilia- and flagella-associated protein 45 | Triatomini | whole clade (11 edges) | 11.547036 | 0.000678573 | 0.024000073 | 0 | | |
| OG0007885 | COG2 (Golgi tethering complex) | Secretory pathway & glycosylation | eggNOG-mapper | COG (conserved oligomeric Golgi) complex component, COG2 | Belminus (B. herreri) | terminal branch (1 edge) | 83.83465 | 5.379365604e-20 | 3.614933686e-17 | 0 | | Triatomini |
| OG0008357 | No detectable homology | Uncharacterised | none | | Belminus (B. herreri) | terminal branch (1 edge) | 39.472948 | 3.326356721e-10 | 1.117655858e-07 | 2 | 105T (0.973); 106V (0.982) | |
| OG0008299 | Carbohydrate-binding-domain protein | Secretory pathway & glycosylation | eggNOG-mapper | Domain present in carbohydrate binding proteins and sugar hydrolses | Belminus (B. herreri) | terminal branch (1 edge) | 17.180544 | 3.398997647e-05 | 0.007613755 | 4 | 7H (0.989); 8L (0.998); 9L (0.998); 10R (0.968) | |
| OG0007941 | Flap endonuclease | Gene regulation & DNA metabolism | eggNOG-mapper | Structure-specific nuclease with 5'-flap endonuclease and 5'-3' exonuclease activities involved in DNA replication and repair. During DNA replication, cleaves the 5'-overhanging flap structure that is generated by displacement synthesis when DNA polymerase encounters the 5'-end of a downstream Okazaki fragment. It enters the flap from the 5'-end and then tracks to cleave the flap base, leaving a nick for ligation. Also involved in the long patch base excision repair (LP-BER) pathway, by cleaving within the apurinic apyrimidinic (AP) site-terminated flap. Acts as a genome stabilization factor that prevents flaps from equilibrating into structurs that lead to duplications and deletions. Also possesses 5'-3' exonuclease activity on nicked or gapped double-stranded DNA, and exhibits RNase H activity. Also involved in replication and repair of rDNA and in repairing mitochondrial DNA | Belminus (B. herreri) | terminal branch (1 edge) | 15.609474 | 7.786348673e-05 | 0.010464853 | 0 | | |
| OG0008656 | tRNA (guanine-1)-methyltransferase | Lipid metabolism, nutrient signalling & translation | eggNOG-mapper | tRNA (Guanine-1)-methyltransferase | Belminus (B. herreri) | terminal branch (1 edge) | 15.737596 | 7.276348815e-05 | 0.010464853 | 0 | | |

### Table_S7_Outgroup_sequences

| Outgroup sequences selected for gene trees | Order | Family | Species | Accession |
| --- | --- | --- | --- | --- |
| **Figure 4** | Hemiptera | Cicadidae | *Subpsaltria yangi* | AWW17125.1 |
| | Hemiptera | Cimicidae | *Cimex lectularius* | XP_014244233.1 |
| | Hemiptera | Miridae | *Apolygus lucorum* | KAF6203048.1 |
| | Hemiptera | Miridae | *Nesidiocoris tenuis* | BET03078.1 |
| | Hemiptera | Pentatomidae | *Halyomorpha halys* | XP_014275223.1 |
| | Hemiptera | Pentatomidae | *Nezara viridula* | CAH1407258.1 |
| **Figure5** | Hemiptera | Adelgidae | *Adelges cooleyi* | XP_050439910.1 |
| | Hemiptera | Cimicidae | *Cimex lectularius* | XP_014244280.1 |
| | Hemiptera | Gerridae | *Aquarius najas* | CAR8669265.1 |
| | Hemiptera | Miridae | *Apolygus lucorum* | KAF6207102.1 |
| | Hemiptera | Miridae | *Nesidiocoris tenuis* | BES94660.1 |
| | Hemiptera | Pseudococcidae | *Maconellicoccus hirsutus* | WIM41607.1 |
| **Supplementary Figure S5** | Hemiptera | Cimicidae | *Cimex lectularius* | XP_014257129.1 |
| | Hemiptera | Delphacidae | *Laodelphax striatellus* | RZF46082.1 |
| | Hemiptera | Fulgoridae | *Lycorma delicatula* | XP_075234122.1 |
| | Hemiptera | Miridae | *Nesidiocoris tenuis* | BES88434.1 |
| | Hemiptera | Pentatomidae | *Halyomorpha halys* | XP_066902797.1 |
| | Hemiptera | Rhopalidae | *Corizus hyoscyami* | MIC4348192.1 |
